# Engineered Bacteria Program Persistent Electronic States in Nanowires for Sensing and Computation

**DOI:** 10.64898/2026.12.23.776344

**Authors:** Nour Zoaby, Emanuel Ber, Noa Aflalo, Tina Khairallah, Yair Keller, Mouna Habib, Luai Khoury, Eilam Yalon, Naama Geva-Zatorsky, Ramez Daniel

## Abstract

Integrating synthetic biology with electronics offers opportunities for autonomous biosensing, yet conventional bioelectronic interfaces often require multiple signal-conversion steps and continuous power. Here, we introduce a geno-electronic platform interfacing engineered bacteria with tungsten nanowires to encode biological signals as persistent electrical resistance states without external power during sensing and recording. The proposed mechanism exploits competition between electrochemical corrosion and bacterial surface protection, potentially mediated by extracellular polymeric substances (EPS) known to inhibit corrosion. Programmed bacterial lysis limits protection, promoting nanowire degradation and increasing resistance, whereas sustained bacterial growth supports EPS accumulation and preserves conductivity. We demonstrate bacterial density- and lysis timing-dependent resistance programming, supported by a biophysical model and scanning electron microscopy. We further implement single-input sensing, two-input AND-gate logic and multicellular heme-responsive circuits, demonstrating ex vivo detection of bleeding-associated signals in murine fecal samples. This platform establishes a framework for battery-free biosensing with persistent electrical memory and potential applications in ingestible diagnostics.

## Introduction

Semiconductor-synthetic biology (also known as SemiSynBio) is an interdisciplinary field that studies the synergy between semiconductor devices and synthetic biology for biosensing applications^1^. Biological and electronic systems offer complementary capabilities. Engineered cells can provide highly specific sensing, molecular recognition and adaptive response functions that are difficult to achieve using conventional electronic devices alone. By contrast, electronic devices provide robust acquisition, recording, storing, processing and readout of biological signals^2^. Biological and electrical signals are referred as separate processes rather than as tightly integrated modes of information transfer; biological events are typically sparse, slow, and stochastic, whereas electronic readout is fast, continuous, and deterministic^2^. By combining these two domains, SemiSynBio provides a framework for converting molecular and cellular processes into measurable electronic signals, opening new opportunities for autonomous biosensing, environmental monitoring, diagnostics devices^1,3,4^. Examples of these systems include ingestible bacterial biosensors integrated with wireless capsules for the diagnosis of gastric bleeding and gut inflammation^5,6^, electrochemical transistors, where biochemical reactions modulate ionic transport^7,8^, electroactive bacteria that communicate with electronic interfaces through extracellular electron transfer in response to biological cues ^9–13^, and an engineered bacterial system that converts cellular activity into detectable electromagnetic signals through a battery-free wireless interface ^12^.

Conventional SemiSynBio architectures typically comprise three stages: (1) engineered cell-based sensors that transduce biological signals into optical or electrical outputs^2^, a detector that converts these signals into analog signals, (2) a readout stage comprising an amplifier, an analog-to-digital converter (ADC), and (3) a signal-processing unit. Although this multi-stage conversion architecture offers flexibility, it imposes fundamental limitations on system performance - reliability, power consumption, and chip area - even for simple tasks such as determining whether a biomarker exceeds a defined threshold (see Supplementary Section 1, Supplementary Fig. 1a).

First, converting molecular information into digital representations is prone to information loss at successive stages of signal transduction, from biological and physical signals to electrical outputs and, ultimately, digital representations. Low quantum yield, carrier scattering, absorption, and recombination reduce signal fidelity, while shot noise during detection and quantization noise during digitization introduce further degradation. Second, conventional bioelectronic systems require continuous power to operate detectors and front-end circuits, even in the absence of biological signals. Additional energy is consumed during analog-to-digital (ADC) conversion, particularly at higher sampling rates and resolutions, and through data transfer between converters, memory, and processing units. Third, increasing the sensing ability of bioelectronic systems requires more sensing channels, increasing power consumption and chip area requirements.

While synthetic biology and electronic technologies have advanced over the past few decades, microorganisms, mainly bacteria, have long interacted naturally with metal surfaces, influencing their local chemical and electrochemical environments. In this new interface, bacteria can modulate their survival including trapping nutrients, adhesion and cohesion, biofilm formation through secreted Extracellular polymeric substances (EPS)^14^. EPS form a hydrated matrix surrounding bacterial cells, providing structural stability and supporting bacterial survival, collective biofilm activity, and resistance to changing environmental conditions^15^. In particular, EPS can stabilize surface corrosion products and restrict the transport of dissolved oxygen and other corrosive species to the metal surface, thereby reducing corrosion rates and limiting metal degradation^16,17^.

Inspired by this defence mechanism, we propose a new SemiSynBio architecture that directly encodes biological information into the conductance states of metallic nanowire devices without a power supply. This architecture also offers the potential for direct integration with digital circuitry without the need for high-resolution ADCs (see Supplementary Section 1, Supplementary Fig. 2b). We developed a bioelectronic device, termed a geno-electronic device, consisting of engineered bacterial cells interfaced directly with tungsten nanowires, which exploits the competition between electrochemical corrosion of the tungsten and its protection by the EPS layer secreted by the living bacteria. By regulating bacterial growth and cell death, the balance between nanowire protection and corrosion can be controlled, enabling biological responses to be stored as persistent electrical resistance states without requiring an applied electrical bias.

### Geno-electronic device

In aqueous environments compatible with bacterial survival, oxidizing species, including dissolved oxygen and hydrogen peroxide, can promote the electrochemical corrosion of metallic nanostructures, thereby altering their electrical conductance. Although tungsten exhibits relatively high corrosion resistance^18^, it remains susceptible to electrochemical degradation in aqueous media^19^. During this process, tungsten undergoes oxidation, forming tungsten oxides that can subsequently dissolve into the surrounding medium^19,20^. At the nanoscale, even limited oxidation or dissolution can substantially reduce the effective conductive cross-section, resulting in pronounced changes in electrical resistance.

Microorganisms such as bacteria and fungi build microbial extracellular polymeric substances (EPSs), which are complex mixtures of biopolymers primarily composed of polysaccharides, proteins, lipids, and nucleic acids^14^. According to our proposed mechanism, bacteria introduced at the metal interface secrete an EPS layer that forms a hydrated polymer matrix that adheres to the metal surface, acts as a protective coating, suppresses corrosion, and stabilizes conductance^14,21^ (Fig. 1a). This protective effect likely arises from multiple mechanisms rather than a single pathway ^22^. EPS can inhibit corrosion through several mechanisms, including formation of a physical protective barrier, metal ion complexation, and neutralization of corrosive species^14^. Additional protection may arise from soluble inhibitors released into the media, which can inhibit corrosion without attachment to the metal surface, such as soluble EPS secreted by *Bacillus cereus* ^23^. However, the relative contribution of these mechanisms to overall corrosion inhibition remains incompletely understood^14,22^.

**Figure 1.**
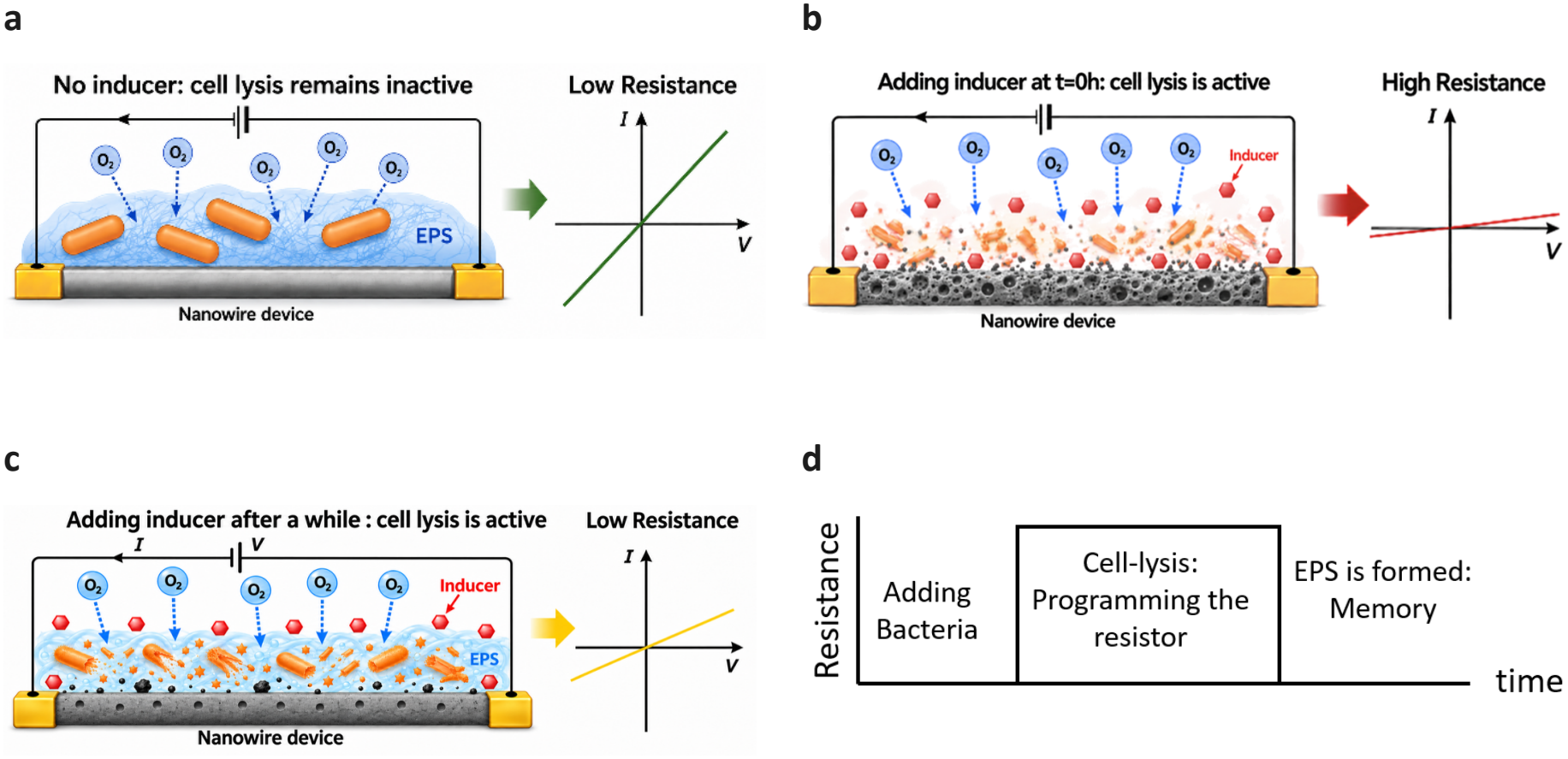
Principle of the geno-electronic devices through extracellular polymeric substances (EPS)-mediated control of nanowire devices. **(a)** In the absence of an inducer (biomarker or environmental signal), cell lysis remains inactive, and viable bacteria form an EPS matrix that protects the tungsten-based nanowire surface, maintaining a low-resistance state. **(b)** When the inducer is added at the initial time point, programmed bacterial lysis occurs before sufficient EPS protection develops, promoting tungsten corrosion, pronounced morphological changes, and a high-resistance state. **(c)** When the inducer is added after EPS formation, the protective layer is retained and limits further corrosion. **(d)** The resistance–time schematic summarizes this process: initial bacterial addition and attachment, inducer-controlled cell lysis that determines the resistance state, and subsequent EPS-mediated stabilization of the programmed electrical memory. Schematics were generated using AI-assisted tools. The prompts used for image generation are provided in the Supplementary Information (see Supplementary Section 2, Supplementary Fig. 11)

The balance between EPS-mediated surface protection and electrochemical corrosion defines a critical temporal window during which nanowire conductance is highly sensitive to cellular activity (Fig. 1b). By engineering bacteria to detect specific biomarkers or environmental signals and undergo controlled lysis, EPS production can be disrupted, allowing corrosion to proceed and drive the device toward a high-resistance state (Fig. 1c). This direct coupling between cellular activity and material degradation enables biological information to be stored into persistent electronic memory states.

Geno-electronic device uses bacterial protection and metal corrosion to store biological information as changes in electrical conductance. The system operates through two complementary modes; programming and memory (Fig. 1d). In the programming mode, input signals trigger cell death, which modulates EPS production and shifts the nanowire interface toward corrosion-dominated behavior, thereby changing device resistance. In the memory mode, EPS matrix protects the nanowire surface from further corrosion and stabilizes the resistance state. Once this protective layer is established, subsequent exposure to biomarkers or environmental signals has limited effect on device behavior, even if additional cell lysis occurs, because the EPS barrier suppresses further corrosion-driven changes in conductance.

## Results

### Proof-of-concept validation of geno-electronic device

The nanowire devices were fabricated using magnetron sputtering^20^, producing ultrathin tungsten films with thicknesses of 10, 15 and 30 nm, followed by photolithographic patterning and etching to define channels with widths of 2-20 µm and lengths of 100-500 µm. Ti/Au contacts were subsequently deposited to enable electrical probing (Fig. 2a–c; see Supplementary Section 3, Supplementary Tables 3 and 4). To evaluate the electrical stability of tungsten nanowire devices in a biological medium, the devices were immersed in Luria–Bertani (LB) media for 4h. Current–voltage (I–V) characteristics were measured before (*t*_0_) and after immersion i.e. 4h (*t*_f_), with devices washed and dried before the final measurements. At *t*_0_, the devices exhibited linear ohmic behaviour, with a resistance of approximately 100Ω and a current of 3mA at 0.3V. In contrast, after incubation in LB medium until t_f_, the current was strongly suppressed to approximately 1pA at 0.3V indicating loss of electrical continuity and transition of the device to a cut-off state (Fig. 2d). Then, new devices were tested using the same protocol, but with LB medium containing *Escherichia coli* (*E. coli*) growing with time. In contrast to devices incubated in LB medium alone, the I–V characteristics measured at both *t*₀ and *t*_f_ exhibited linear behavior, with comparable resistance values of *R*(*t*₀) = 122Ω and *R*(*t*_f_) =210 Ω, respectively (Fig. 2e). These results indicate that corrosion of tungsten nanowire devices in LB medium can strongly affect conductance, whereas the presence of bacteria mitigates this effect and protects the device from corrosion. To support this hypothesis, we performed environmental scanning electron microscopy (E-SEM) analysis of devices under different conditions (Fig. 2f–h). SEM imaging provided microscale visualization of the nanowire morphology and revealed clear structural differences among pristine devices, devices immersed with LB only, and devices incubated with bacteria. Pristine devices exhibited smooth, flat and uniform surface morphology (Fig. 2f), devices incubated with bacteria retained smooth and uniform morphology like pristine devices (Fig. 2g). In contrast, devices that became electrically cut-off after incubation in LB medium showed heterogeneous porous features and pronounced surface degradation, localized pit-like defects, consistent with corrosion-driven structural damage to the tungsten layer (Fig. 2h). These observations support the role of bacterial surface protection in mitigating tungsten corrosion.

**Figure 2.**
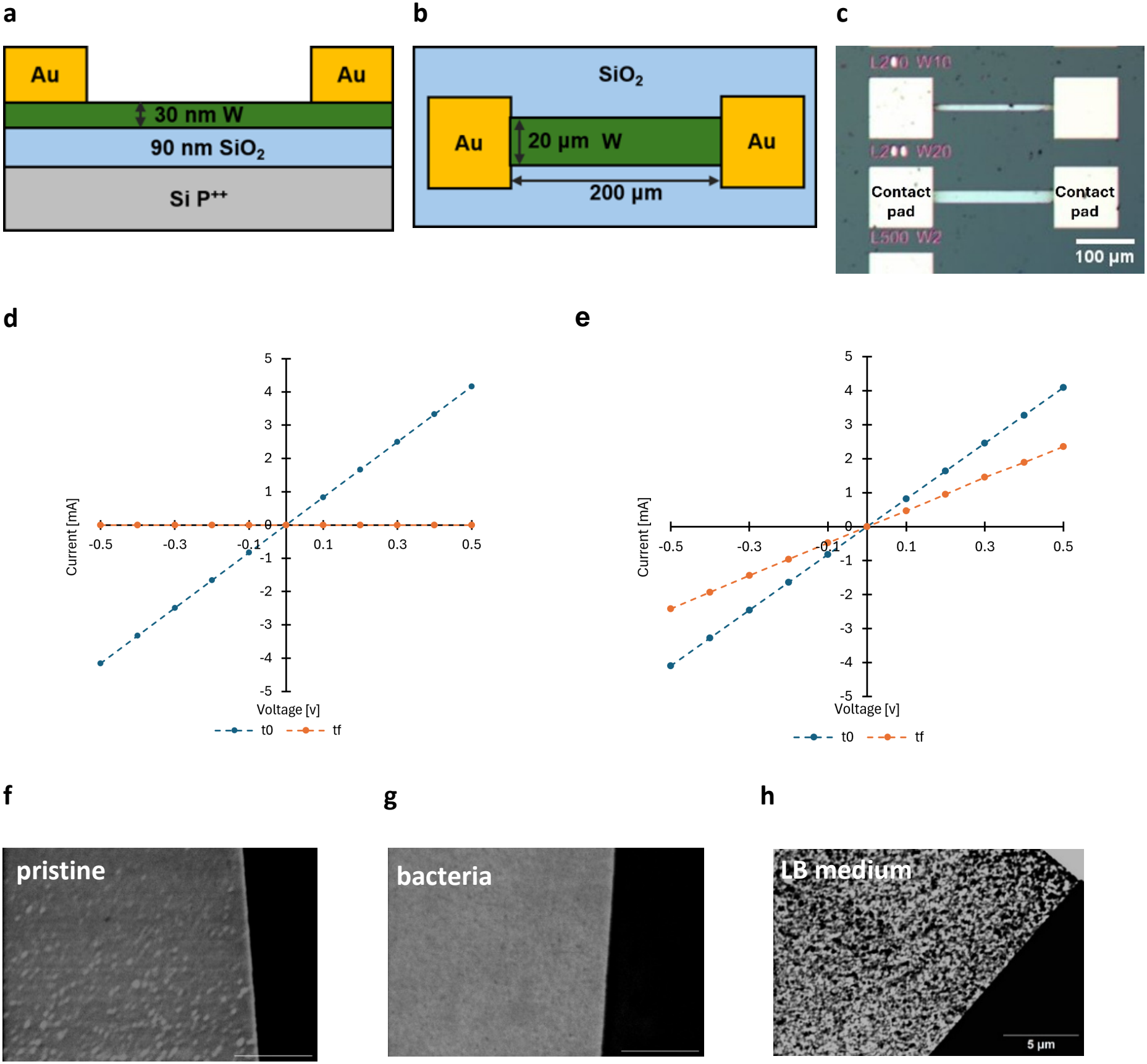
Electrical and morphological characterization of the geno-electronic device. (**a**) Cross-sectional view schematic representation of the nanowire device. (**b**) Top-view schematic representation of the tungsten nanowire device. **(c)** Microscope image of the fabricated tungsten nanowire device, showing the tungsten channel connected to Au contact pads; scale bar represents 100 µm. **(d,e)** Current–voltage (I–V) characteristics of devices measured before immersion (*t*_₀_) and after 4 hours (*t*_f_) in LB medium without bacteria **(d)** and with bacteria **(e)**. (**f-h)** SEM images of tungsten nanowire surfaces under different conditions: pristine device **(f)**, device in LB medium without bacteria **(g)**, device in LB medium (h). SEM images at X20K magnification; scale bar represents 5 μm.

We next investigated the corrosion kinetics of the geno-electronic device with time. Devices immersed in LB medium exhibited the largest time-dependent increase in resistance, with a pronounced rise after 4–5 h, indicating progressive corrosion of the tungsten nanowire (Fig. 3a). Devices immersed in water showed an intermediate resistance increase, consistent with slower corrosion, whereas devices incubated in LB medium containing bacteria showed the smallest resistance change over time, suggesting that the presence of bacteria suppresses corrosion and preserves the device conductance. Then, we investigated whether reactive oxygen species accelerate tungsten nanowire corrosion and suppress the effect under oxidative stress. Time-dependent resistance measurements were repeated following the addition of hydrogen peroxide (H₂O₂) at a 1:50,000 dilution, yielding a final concentration of approximately 200 µM (Fig. 3b). In both water and LB medium supplemented with H₂O₂, the device resistance increased rapidly, reaching approximately 0.5–0.6 kΩ within 3 hours, indicating accelerated corrosion of the tungsten nanowire. In contrast, devices incubated in LB medium containing bacteria and H₂O₂ exhibited only a modest resistance increase, even after 5 h, suggesting that bacterial presence mitigates corrosion under oxidative conditions (for representation of the data in conductance see Supplementary Section 1, Supplementary Fig. 2).

**Figure 3.**
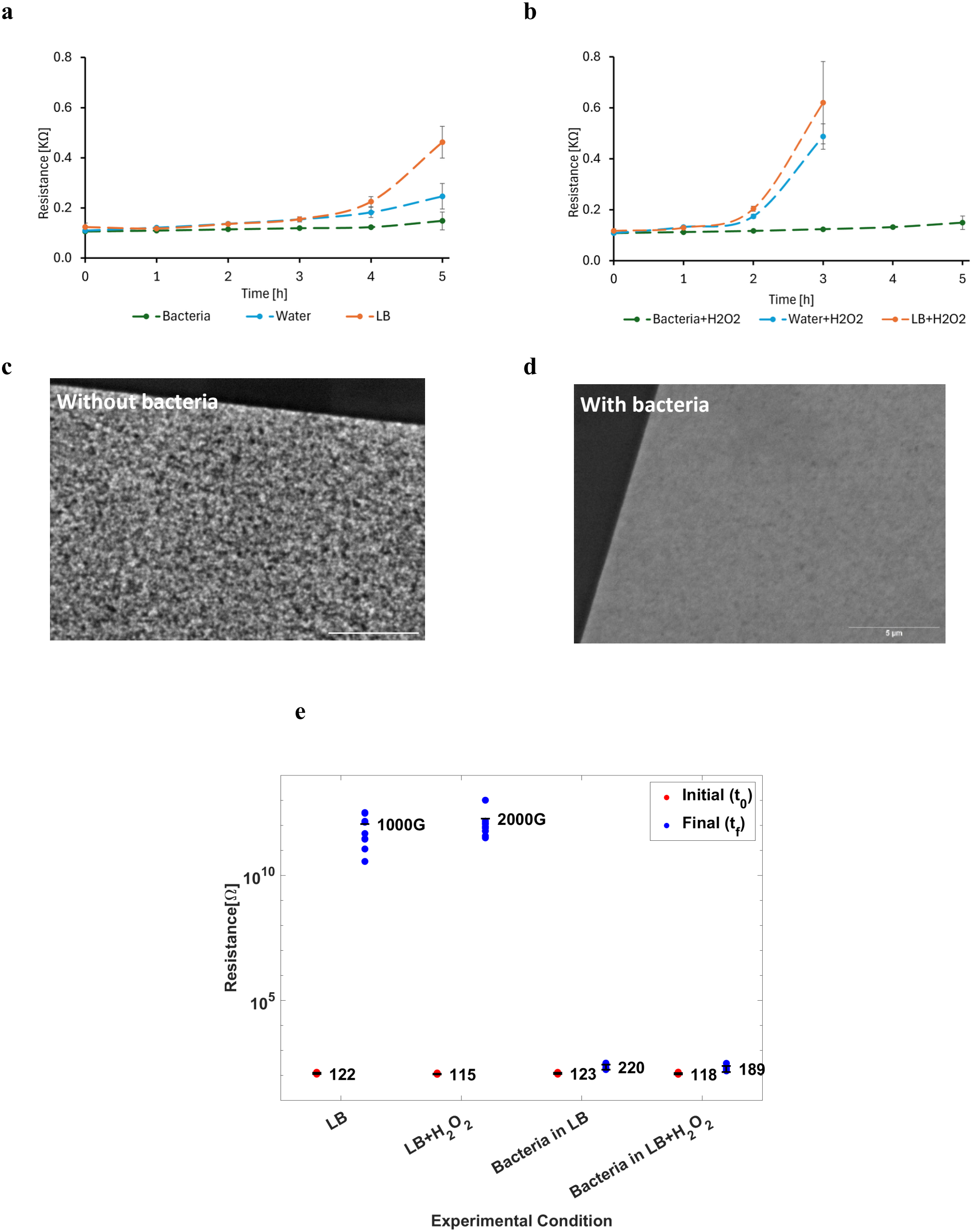
Corrosion kinetics and bacterial protection of geno-electronic devices under oxidative conditions. **(a,b)** Time-dependent resistance changes of tungsten nanowire devices immersed in water, LB medium, or LB medium containing bacteria, in the absence **(a)** and presence **(b)** of H₂O₂. **(c,d)** SEM images of tungsten nanowire surfaces after exposure to H₂O₂-supplemented LB medium in the absence **(c)** or presence **(d)** of bacteria. SEM images at X20K magnification; scale bar represents 5 μm. **(e)** Resistance of tungsten nanowire devices following immersion in LB medium alone, LB medium supplemented with H₂O₂, or bacteria-containing LB medium with or without H₂O₂. H₂O₂ was diluted 1:50,000. Individual measurements are shown as data points. Error bars represent the standard deviation for finite-value measurements only.

SEM analysis further confirmed the effect of H₂O₂-induced oxidative stress on the nanowire surface, with and without bacteria. Devices exposed to LB medium supplemented with H₂O₂ exhibited a rough and heterogeneous surface morphology, with pronounced granular and pit-like features consistent with accelerated oxidation and corrosion of the tungsten layer (Fig. 3c).These findings are consistent with previous reports of H₂O₂-induced tungsten degradation^20^, and further suggest that H₂O₂ accelerates nanowire corrosion, whereas bacterial presence can partially suppress oxidative degradation and preserve device conductance.

In contrast, devices incubated with bacteria containing H₂O₂ retained a smooth, uniform and continuous surface morphology (Fig. 3d). Bacterial growth, both in the presence and absence of H₂O₂ (see Supplementary Section 1, Supplementary Fig. 3) was associated with preserved nanowire integrity and only minor resistance changes in comparison to the cut-off of the resistance LB causes (Fig. 3e). Overall, these results support the protective role of bacteria in mitigating corrosion-driven resistance changes in the nanowire device.

### Model and Simulation of the geno-electronic device

To gain deeper insight into the device behavior, we developed a biophysical model that couples the dynamics of nanowire corrosion, bacterial cell growth (N), EPS-layer formation (h_EPS_), tungsten nanowire thickness (H), and electrical resistance properties (*R*).

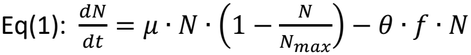

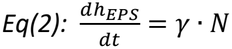

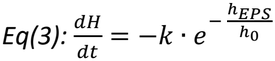

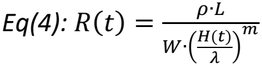

The bacterial population dynamics are described in equation 1 using a logistic growth model that accounts for both normal cell growth and cell loss due to induced lysis. In this model, *N* represents the bacterial cell density, *μ* is the bacterial growth rate, *N*_max_ is the maximum carrying capacity, *θ* is the lysis rate and *f* is the induction function, varying between 0 and 1. The growth component captures the expansion of the bacterial population at early times and its saturation at later times as nutrient availability and spatial constraints limit further growth. The lysis component accounts for the reduction in cell density following induction, with stronger induction producing a larger effective lysis response. The formation of the EPS layer, *h_EPS_*, in equation 2, is assumed to be proportional to the bacterial cell density, where *γ* represents the EPS formation rate. This assumption reflects the increased EPS production associated with growing bacteria. A more comprehensive model could include EPS degradation or loss, represented with *ε*, due to enzymatic breakdown, detachment from the surface, or mechanical stress generated by fluid motion near the nanowire surface 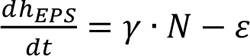. However, because the system tested in this study is closed and does not involve external flow, shear-induced EPS removal is expected to be negligible. In equations 3, nanowire corrosion is modelled as a degradation process attenuated by EPS accumulation. The intrinsic corrosion rate, *k*, represents the degradation rate of the tungsten nanowire. It depends on the transport and reactivity of corrosive species, including dissolved oxygen and hydrogen peroxide. As EPS accumulates, it is assumed to form a protective barrier that limits tungsten corrosion by restricting the transport of corrosive species toward the metal surface. This effect is modeled using an exponential attenuation term. The parameter *h*₀ represents the characteristic EPS thickness required for corrosion attenuation and reflects the effective protective properties of EPS layer. This parameter may depend on factors such as EPS composition, structure, hydration and adhesion to tungsten, as well as environmental factors including of pH, ionic strength, oxygen availability and medium composition. Physically, *h_0_* can be interpreted as an effective diffusion reaction length scale, approximated as 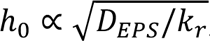, where *D_EPS_* is the effective diffusion coefficient of corrosive species through the EPS layer and *K_r_* is the effective reaction or consumption rate within the EPS or at the EPS–nanowire interface. Alternatively, protection against corrosion can be described by a biochemical reaction model, in which the cells secrete molecular inhibitors into the medium that bind and neutralize the corrosive species.In this formulation, the inhibitor concentration (E) accumulates in proportion to the viable cell density at the rate *γ*, and decays at rate *ω,* according to 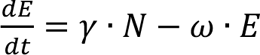. While its effect on the corrosion of the nanowire is represented by an inhibitory Hill function, 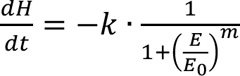, where *E₀* is the association binding constant. Both models reproduce the device behavior in a closed chamber. We adopt the diffusion-barrier formulation because it describes protection in device-level terms — the thickness and permeability of the protective layer — rather than through the underlying biochemical reactions. Alternatively, corrosion protection can be modelled through bacterial secretion of soluble inhibitors that directly neutralize corrosive species. This approach is further supported by previous studies demonstrating bacterial EPS possess strong anticorrosive properties, effectively inhibiting metal corrosion^24,25^.

The time-dependent resistance of the nanowire device, presented in equation 4, is governed by changes in the effective geometric thickness, *H(t)*. As the initial film thickness approaches to the electron mean free path of tungsten at room temperature, λ≈19nm^26^, electron scattering at the film surfaces and grain boundaries increases the effective resistivity above the bulk value^27^. In the resistance model, *ρ* represents the effective tungsten resistivity, *L* and *W* denote the nanowire length and width, respectively, and m=2, when the nanowire thickness becomes comparable to or smaller than the electron mean-free path. Although the geometrical thickness of the tungsten layer was 30 nm, the initial measured resistance was approximately 100Ω, which is significantly higher than the predicted value of bulk tungsten resistivity. This discrepancy may arise from increased effective resistivity in an ultrathin sputtered film due to surface and grain-boundary scattering, structural disorder, high-resistivity tungsten phases, and contact resistance.

We developed an analytical model to describe the nanowire degradation kinetics and identify the key parameters controlling device behavior. Using the normalized time variable *τ* = *μ* · *t*, which expresses time in units of bacterial cell cycles, the nanowire degradation rate can be written as;

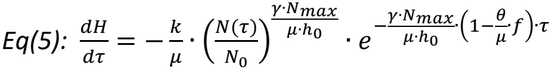

This expression (Eq.5) demonstrates that nanowire degradation is governed by the competition between two coupled biologicaleffects. The first term depends on the normalized bacterial density, *N/N_0_*, and reflects the influence of cell growth on the system. As the bacterial population increases, this term can enhance the time-dependent contribution to the degradation kinetics 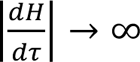. The second factor represents the exponential attenuation of corrosion as EPS accumulates, restricting the transport of corrosive species toward the tungsten surface and reducing the effective corrosion rate. As EPS accumulates on the nanowire surface, it suppresses the transport of corrosive species to the tungsten layer and therefore reduces the effective corrosion rate 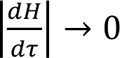. The factor 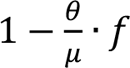 determines the balance between bacterial growth and inducer-triggered lysis. In the absence of induction (*f=0*), this factor equals unity, and the obtained term describes EPS accumulation under normal bacterial growth.. The ratio between EPS formation rates and bacterial growth, 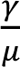, plays a key role in determining the time required for memory formation. The higher the ratio, the stronger EPS formation relative to bacterial growth, enabling rapid development of a protective layer that suppresses corrosion and shortens memory-formation time. Conversely, the lower ratio indicates slower and weaker EPS formation becomes weaker relative to cell growth, delaying the time required for the EPS layer to reach the protective threshold.

Based on the mathematical models (Eq. 1-4), we investigated how the ratio of EPS formation to bacterial growth rates, 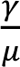, affects nanowire degradation and memory-state formation. In the absence of lysis, growing bacteria secrete EPS and promote its accumulation, which progressively suppresses tungsten corrosion, corresponding to high 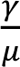 ratio. Higher 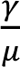 values enhance EPS accumulation and the formation of thicker protective layers, enabling the system to reach the protection threshold earlier (Fig. 4a). As the EPS layer accumulates, the transport of corrosive species to the tungsten surface, suppressing further degradation and slowing nanowire thinning and maintaining the device in a high-thickness state for longer times. The corresponding EPS-layer dynamics (Fig. 4b) increase with time as bacteria grow and secrete EPS.

**Figure 4.**
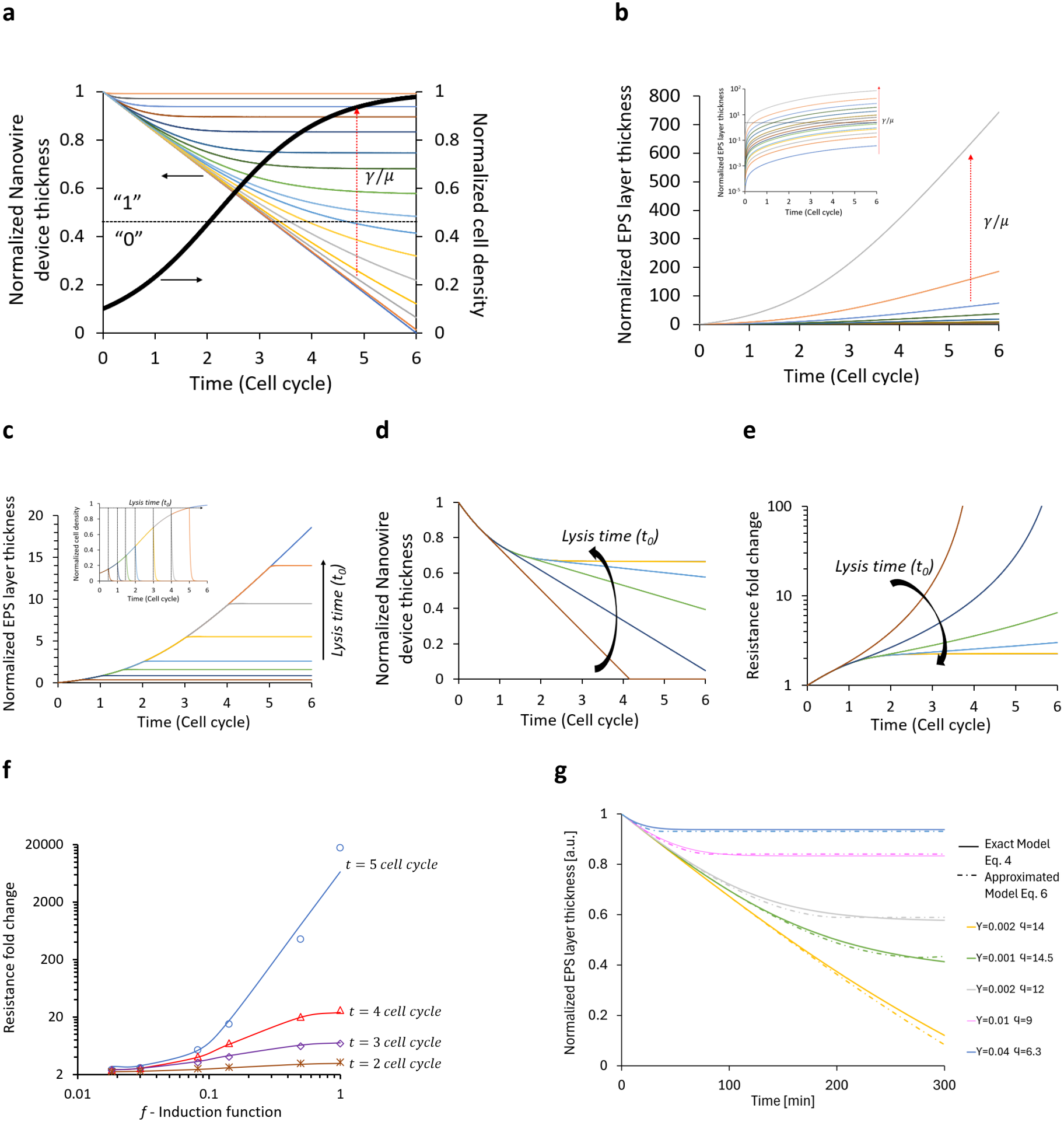
Model of EPS-mediated memory formation in bio-programmable nanowire devices. **(a)** Simulated evolution of normalized nanowire thickness *H(t)* and bacterial cell growth over cell-cycle time. The black sigmoidal curve represents normalized bacterial growth, while the colored curves show nanowire-thickness dynamics for different *γ/μ* ratios. The dashed horizontal line indicates a threshold separating high- and low-thickness memory states, labelled “1” and “0”. **(b)** Simulated EPS-layer accumulation for the same range of *γ/μ* values. The inset shows the same data on a logarithmic scale. For a, and b we used 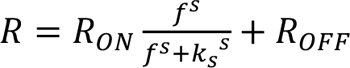. **(c-d)** Model simulation of lysis-time-dependent programming of the geno-electronic device. Normalized EPS-layer thickness **(c)**. Normalized nanowire thickness **(d)**. Resistance fold changes as a function of time **(e)**. Parameters: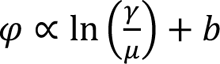, induction time for lysis *t*_0_ = 50, 100, 150, 200, 300, 400, 500 *min*. **(f)** Resistance fold changes as a function of the induction function at different cell-cycle times after induction. **(g)** Comparison of exact and approximated model for EPS-mediated nanowire stabilization and normalized nanowire thickness as a function of time for different EPS-production rates, *γ*. Solid curves represent the exact model described by Eqs. 1-4, and dash–dot curves represent the modified approximation in Eq. 6 incorporating the empirical fitting parameter 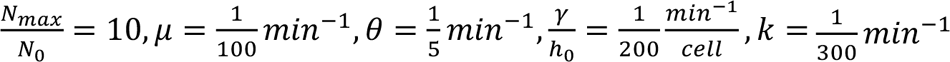.

Memory-state formation is defined as the point at which the accumulated EPS layer provides sufficient protection of the nanowire surface against further corrosion to finally stabilize resistance state. Once this protective barrier is established, subsequent exposure to biological or chemical cues has only a limited effect on device behavior, even if additional cell lysis occurs, as EPS barrier suppresses further corrosion-driven changes in conductance. The logarithmic inset illustrates differences in EPS accumulation across several orders of magnitude. Simulations revealed an approximately linear relationship between memory-formation time and *ln(μ/γ)* (see Supplementary Section 4, Supplementary Fig. 13c), indicating that slower EPS formation relative to bacterial growth delays resistance stabilization. We defined the memory-state formation time as the time at which the nanowire degradation rate becomes negligible, defined here as *|dH/dt|≈0.1.* We observed linear relationship between memory-formation time and *ln(μ/γ)* (see Supplementary section 4, Supplementary Fig. 13c), indicating that faster bacterial growth relative to EPS formation, delays corrosion suppression and stabilizes the resistance.

We next investigated how the timing of inducer-triggered lysis, (*t_0_*), influences device programming and memory formation using the coupled dynamics of bacterial growth, EPS accumulation, nanowire degradation and resistance evolution (Eqs 1-4). The simulation results show that lysis timing strongly regulates the balance between EPS-mediated protection and corrosion-driven degradation (Fig. 4 c-e). Early lysis induction before sufficient EPS accumulation, leaves the nanowire vulnerable to excessive corrosion, accelerating its degradation and increasing electrical resistance, consistent with a transition toward a corrosion-dominated state. In contrast, delayed lysis induction prolong bacterial growth and EPS accumulation before induction strengthens the protective layer and reduces subsequent corrosion. Later lysis allows greater EPS accumulation before cell death, resulting in a thicker residual protective layer and improved preserving the nanowire (Fig. 4c). The corresponding bacterial-density dynamics show an increase in cell density prior lysis induction, followed by a sharp decline upon lysis activation (Fig. 4c). Delayed induction allows the population to reach higher densities before lysis, resulting in greater EPS accumulation. Delayed induction allows greater bacterial growth and EPS accumulation, thereby enhancing nanowire protection. Accordingly, early lysis accelerates nanowire degradation and produces a pronounced increase in electrical resistance, whereas delayed lysis preserves nanowire thickness (Fig. 4d) and limits resistance changes (Fig. 4e). These results identify lysis timing (*t*₀) as a programmable parameter governing the final electrical state of the device. with early induction favors degradation and resistance amplification, and delayed induction favors EPS-protected memory stabilization.

To further characterize the system, we performed parameter-sweep simulations varying lysis strength, the EPS formation-to-growth ratio, bacterial growth rate, and intrinsic corrosion rate (see Supplementary Section 4, Supplementary Fig. 14–18). The simulations revealed that these parameters modulate the competition between EPS-mediated protection and corrosion. For example, increasing the corrosion rate (*k*) accelerated nanowire thinning and resistance increase, consistent with the experimentally observed response under oxidative conditions (Fig. 3b).

To gain further insight into the tuneable resistance response of the geno-electronic device, we simulated the resistance fold change across different induction strengths and observation times (Fig. 4f). As the observation time increases, the resistance becomes increasingly sensitive to the induction strength. At early times (*t* = 2 cell cycles), resistance remained nearly unchanged across the induction range. At later times (*t* = 3–4), increasing induction strength produced progressively larger resistance changes, whereas at *t* = 5, the response became highly nonlinear, with a sharp increase at stronger induction function values. This behavior suggests that strong induction causes extensive bacterial lysis, reduces EPS-layer formation and shifts the device toward a corrosion-dominated state. This behavior was fitted using a Hill-type function 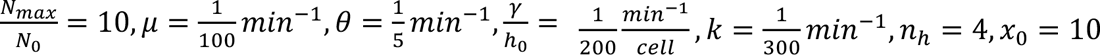 where R_OFF_ represents the baseline resistance at weak or negligible induction, R_ON_ the inducible resistance amplitude, *k_s_*, the half-maximal induction level, and *s* the Hill coefficient describing response steepness or cooperativity of the resistance transition. A larger *k_s_* indicates a sharper switching-like response, whereas a smaller *k_s_* corresponds to a more gradual resistance change. These simulations suggest that induction strength and timing can tune the electrical resistance state of the geno-electronic device.

Finally, we developed a simplified analytical model for the geno-electronic device. The model aims to provide a compact framework that relates the nanowire thickness, H(t), to the key biological and physical parameters governing device behavior. We first considered the regime in which EPS layer remains thinner than the characteristic protective thickness, h_EPS_<h_0_, (as described in Eq. 14 of the Supplementary section 3). To improve agreement with the exact model described by Eqs. 1-4, we further introduced an empirical fitting parameter, *φ*, which accounts for deviations from the idealized approximation and provides a more accurate representation of the full model behavior:

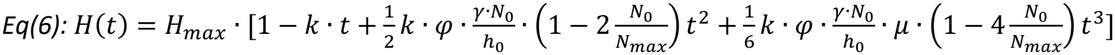

The approximate nanowire thickness, H(t), was evaluated using Eq. 3 until reaching its minimum value, after which it was held constant to represent a stabilized memory state. Normalized nanowire thickness predicted by the full model are compared with the analytical approximation incorporating the empirical fitting parameter *φ*, across different EPS formation rates (*γ*) (Fig. 4g). The full model predicts nonlinear stabilization of nanowire thickness, particularly at higher *γ* values, where faster EPS accumulation suppresses further corrosion. The modified approximation captures these trends across a broad range of *γ* values. Empirically, *φ* exhibited an approximately logarithmic dependence on the EPS formation-to-growth ratio, 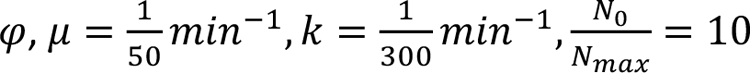, with *b* representing a fitting constant. (Estimations for further parameters, the memory-formation time and the minimum nanowire thickness see Supplementary Section, Eqs. 18 and 19).

### Programmable geno-electronic device

Our results demonstrate that bacteria can mitigate tungsten nanowire corrosion and maintain low electrical resistance. To enable programmable control, we engineered bacteria with genetic circuits that trigger lysis in response to chemical inputs, regulating EPS-mediated protection and corrosion to determine the final resistance state. We developed three systems: a single-input sensing circuit, a two-input AND-gate circuit, and a heme-responsive system for detecting bleeding-associated biomarkers. The first system was constructed as a genetic circuit activated by the quorum-sensing molecule 3OC_6_-HSL, an acyl-homoserine lactone (AHL) signal (Fig. 5a)^28,29^. AHL binds to the transcriptional regulator LuxR, forming an active complex that regulates P_Lux_ promoter. Upon activation, P_Lux_ promoter drives expression of the ØX174 lysis protein E, by inhibiting peptidoglycan synthesis and disrupting bacterial envelope formation^30^. In this circuit, we used a low-basal-activity promoter to minimize unintended lysis gene expression and prevent cell death in the absence of induction. To investigate the effect of bacterial density on device resistance, tungsten nanowire devices were immersed in bacterial cultures from the start of the experiment (*t* = 0). Cell lysis was induced by AHL addition at different bacterial densities (O.D._600_) of 0.05, 0.1, 0.2, and 0.3. Each experiment was terminated four hours after induction. Bacterial growth was monitored qualitatively using real-time O.D._600_ and quantitatively by the viable cell counting method (Fig. 5b and c). In the absence of AHL, bacteria exhibited typical growth, whereas AHL addition resulted in a marked decrease in O.D.₆₀₀, consistent with activation of the lysis circuit. Quantitative analysis shows a decrease in viable cells to approximately 3×10^5^_CFU/ml_, corresponding to a ∼3-log₁₀ (≈1000-fold; 99.9%) reduction. This marked decrease confirms effective activation of the lysis system and substantial elimination of the bacterial population^31,32^. Following confirmation of AHL-induced bacterial lysis, we measured the electrical resistance of the geno-electronic devices exposed to each bacterial culture. At low bacterial densities (O.D._600_ 0.05 and 0.1), induction resulted in strong corrosion driving the device to a cut-off state. Induction at higher density (O.D._600_ =0.3) produced only minor resistance changes, suggesting that the dense bacterial population had already established sufficient EPS-mediated protection to preserve nanowire conductance, even after AHL-triggered cell death. At an intermediate density (O.D._600_ =0.2), produced a pronounced but measurable resistance response, with resistance increasing into the kiloohm range (p-value=0.0006). These results, summarized in Table 1, reveal a sharp bacterial density-dependent transition from resistance preservation to extensive corrosion, consistent with the predictions of our biophysical model (Fig. 4 e and f).

**Figure 5.**
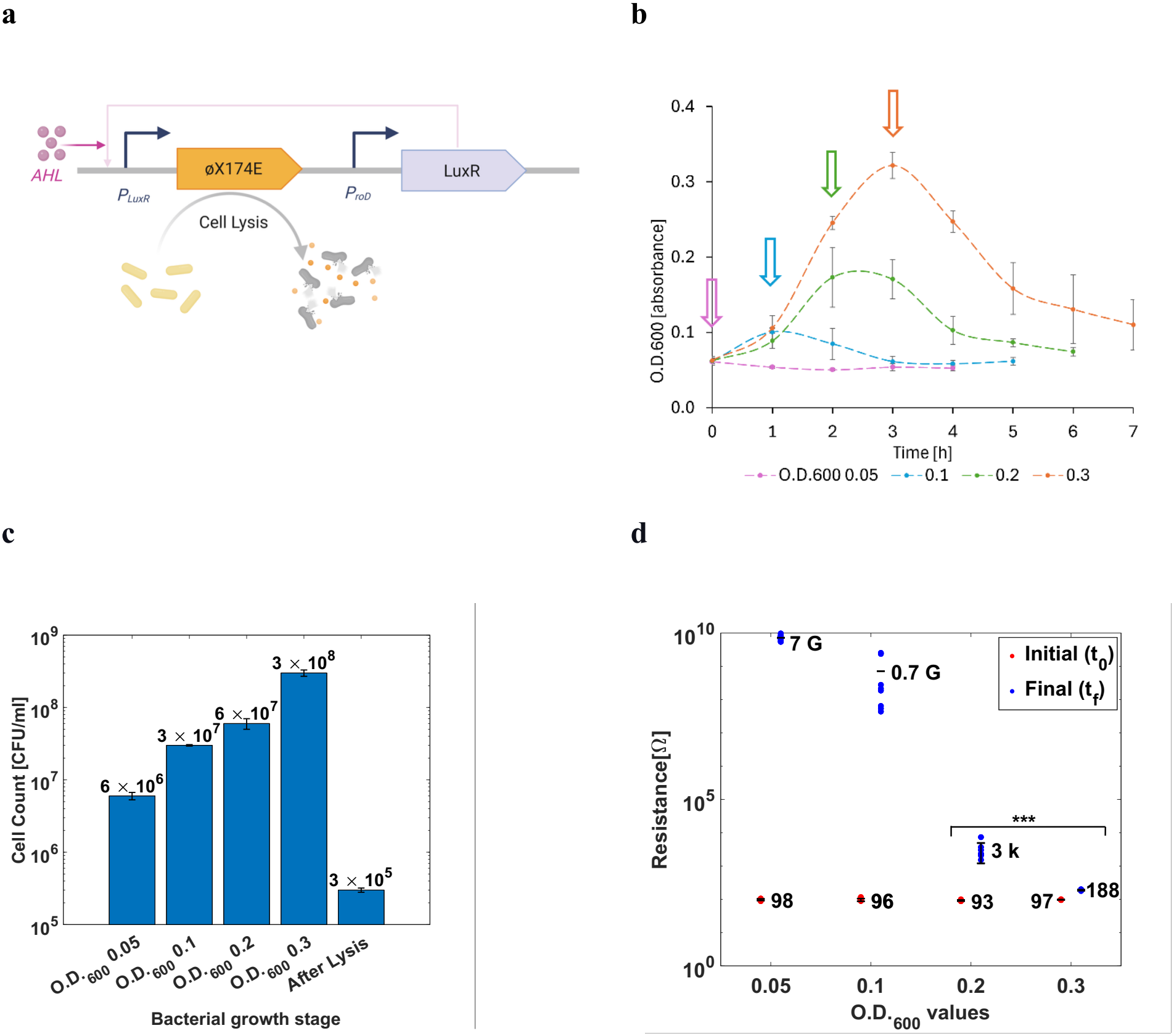
Programmable geno-electronic device behavior upon inducer activation. **(a)** Schematic of the plasmid-based genetic circuit. Externally added AHL inducer binds LuxR, causing a conformational change that enables the AHL–LuxR complex to activate P_Lux_ promoter driving expression of the bacteriophage ØX174 lysis gene *E*, resulting in self-destruction of the bacterial cell and cell death. **(b)** Optical density (O.D.₆₀₀) was monitored over time. AHL was added at different stages of bacterial growth (O.D.₆₀₀ = 0.05, 0.1, 0.2, and 0.3), with induction time points indicated by arrows in their corresponding colors. Values represent the mean ± SD from three replicates. **(c)** Viable bacterial counts (CFU/ml) measured immediately before and 4 h after AHL addition at each O.D.₆₀₀ value. Cell count data represent the mean ± SD of five independent plating replicates. **(d)** Resistance changes of geno-electronic device following AHL-induced bacterial lysis. Individual measurements are shown as data points. Error bars represent the standard deviation for finite values measurements only. (***, p-value<0.001). scheme a was created in BioRender https://BioRender.com/xxp035x

**Table 1:** Resistance response of geno-electronic devices following AHL-induced lysis at different bacterial densities. The ratio of final to initial resistance (R_f_/R_0_) was calculated for each tungsten-based nanowire. The resulting resistance ratios were first averaged for each device, followed by calculation of the overall average and standard deviation across three independent devices.

| *O.D.<sub>600</sub>* | *Average<br>R<sub>f</sub>/R<sub>0</sub>* | *std* |
|---|---|---|
| *0.05* | *Open circuit* | *-* |
| *0.1* | *Open circuit* | *-* |
| *0.2* | *20* | *9.1* |
| *0.3* | *2* | *0.1* |

Having demonstrated AHL-induced programming of geno-electronic resistance, we next examined lysis timing influence on effective bacterial protection and tungsten corrosion. Devices were exposed to cultures at the same initial bacterial density, with AHL added at *t* = 0, 3, or 6 h. Bacterial viability and device resistance were monitored over time (Fig. 6 a and b). Early induction (at 0 and 3 h) markedly reduced bacterial viability compared to non inducer group and caused electrical cut-off (*P-value* = 2.3 × 10⁻¹³ and 7.3 × 10⁻¹¹, respectively). In contrast, induction at 6 h produced only minor resistance changes compared with the non-induced control (*P-value* = 0.34). These results indicate that lysis timing strongly determines the corrosion state of the tungsten nanowire., delayed lysis allows the bacterial population to establish a protective interface before their death, thereby preserving device stability. SEM analysis revealed pronounced surface porosity and etching in devices lacking bacterial protection (Fig. 6 c–f), consistent with corrosion-driven resistance increases. The formation of these pits disrupts the continuity of the tungsten film, which impairs current propagation which accounts for the observed increase in electrical resistance. Cell counts decline upon inducer addition was followed by recovery and bacterial survival and regrowth. This behavior is consistent with previous reports where bacterial populations gradually recovered from programmed bacterial lysis^33^. Notably, this regrowth had no detectable effect on the resistance states established.

**Figure 6.**
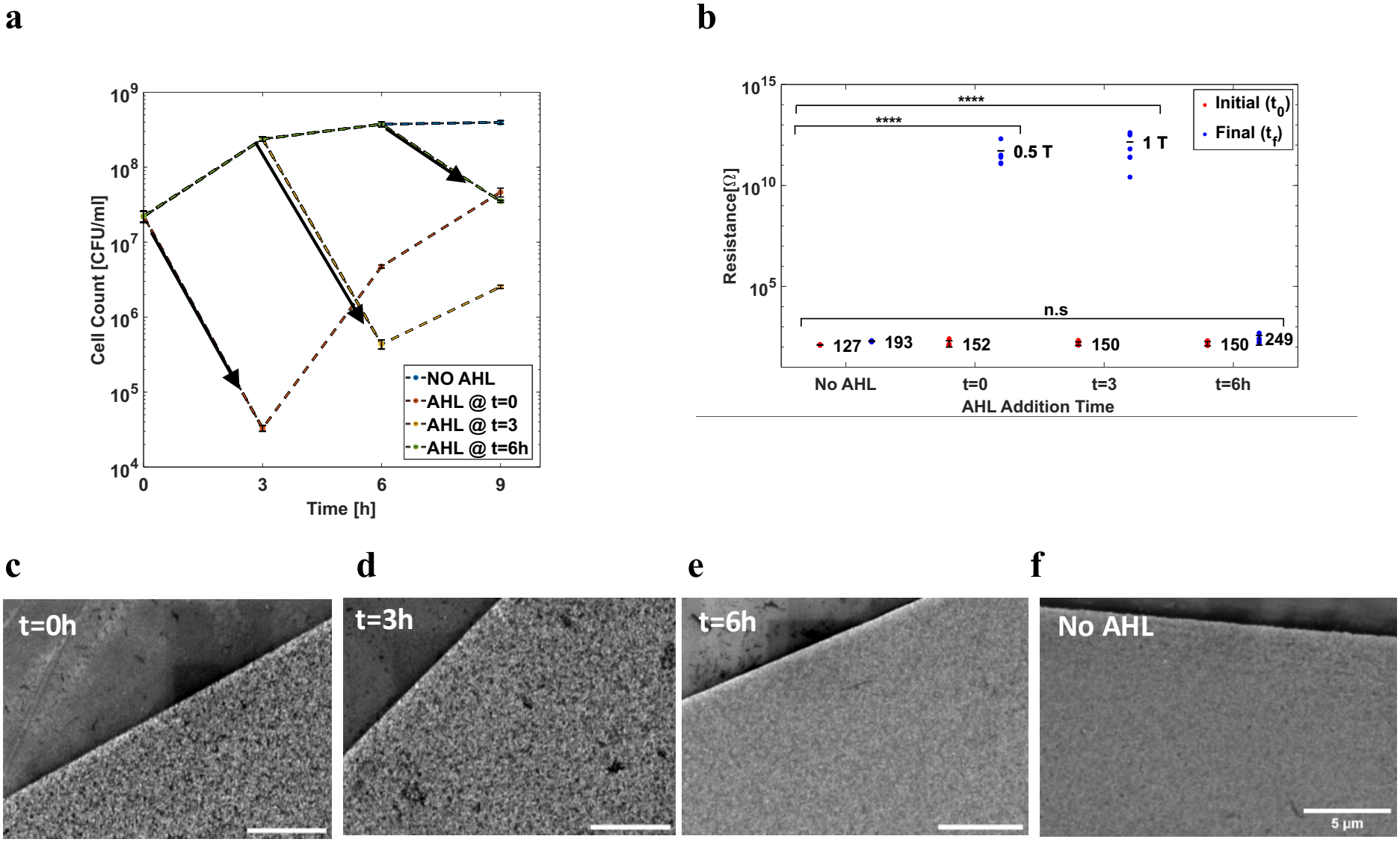
Lysis timing controls bacteria-mediated corrosion protection and resistance programming in geno-electronic devices. **(a)** Viable bacteria count (CFU/mL) following AHL-induced lysis at 0, 3, or 6h. Data are presented as the mean ± SD from five independent replicates; error bars represent the standard deviation. **(b)** Electrical resistance of geno-electronic devices measured before (*t*₀) and after (t_f_) treatment at different induction times. Individual measurements are shown as data points; Error bars represent the standard deviation for finite values measurements only. (c-f) SEM images of tungsten nanowire surfaces following AHL addition at 0 h **(c)**, 3 h **(d)**, or 6 h **(e)**, and the control condition without AHL addition **(f)**. Images at X20K magnification; scale bar represents 5 μm.

To investigate whether soluble bacterial factors contribute to nanowire protection, we exposed a fresh tungsten nanowire device to cell-free supernatant collected after 3 h of bacterial growth in the presence of another device. The fresh device reached an open-circuit state, indicating extensive corrosion (see Supplementary Section 1, Supplementary Fig. 4). This observation suggests that soluble factors alone are insufficient to maintain nanowire protection.

### Computational geno-electronic device

We next extended the single-input sensing system to a two-input AND-gate circuit, enabling the integration of multiple biological signals through genetic computation. This design allows the geno-electronic device to program its resistance state only when specific combinations of biological signals are present, providing a framework for more selective and programmable bioelectronic sensing (Fig. 7a). To implement this logic, we designed a genetic AND gate responsive to two acyl-homoserine lactone signals, AHL and CHL (3OHC14:1-HSL) (Fig. 7b). In this design, the first input promoter drives expression of the amber suppressor tRNA supD, while the second input promoter drives expression of T7ptag, a T7 RNA polymerase variant containing amber stop codons that prevent full translation in the absence of suppression^34^. Only when both inputs are present, the circuit components transcribed: supD enables readthrough of the amber stop codons, allowing production of functional T7 RNA polymerase. The assembled T7 RNA polymerase then binds the T7 output promoter and turns the gate “ON”. initiating transcription of gene of interest.

**Figure 7.**
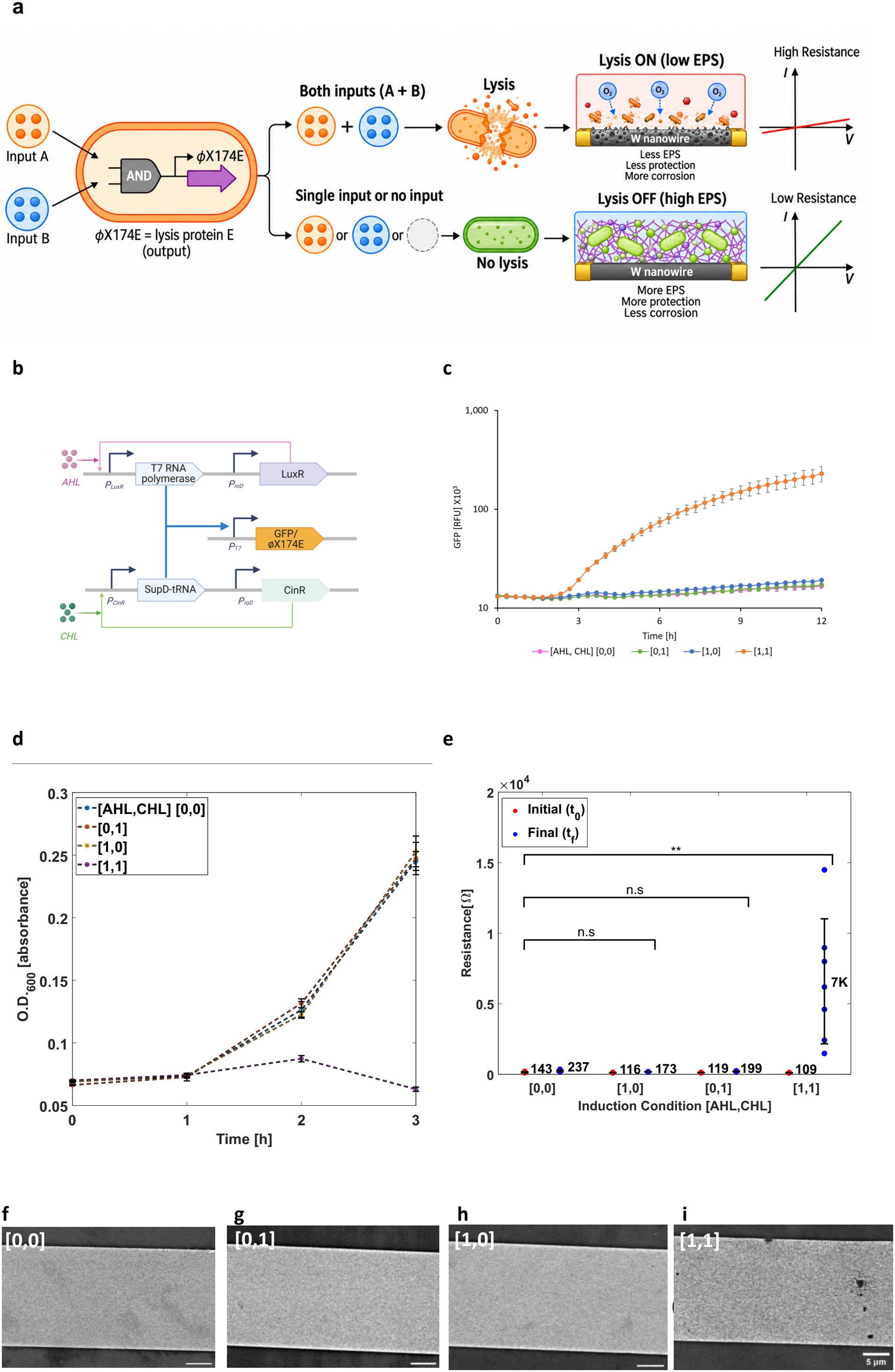
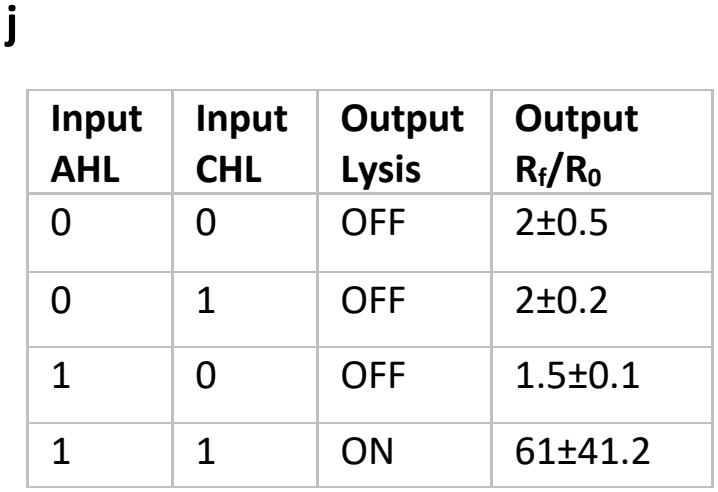
Genetic AND-gate control of lysis-mediated resistance programming in geno-electronic devices. **(a)** Schematic illustrating AND-gate-mediated bacterial lysis of geno-electronic device, which limits EPS protection and promotes nanowire corrosion when both inputs are present. Schematics were generated using AI-assisted tools. The prompt used for image generation are provided in the Supplementary Information (see Supplementary Section 2, Supplementary Fig. 12). **(b)** Schematic representation of the genetic AND-gate circuit integrating two molecular inputs, AHL and CHL, to generate a single output response. The first input drives expression of the amber suppressor tRNA supD, while the second input drives expression of T7ptag. Only when both inputs are present is functional T7 RNA polymerase produced, activating the T7 output promoter. **(c)** AND-gate validation using a GFP reporter. **(d)** AND-gate behavior under ΦX174 lysis gene E. **(e)** Device resistance response under the four logic states. **(f–i)** SEM images of tungsten nanowires under [AHL, CHL] = [0,0] (f), [0,1] (g), [1,0] (h), and [1,1] (i). **(j)** Truth table summarizing inputs and outputs of AND gate. Inducers (100 nM AHL and 0.6 nM CHL) were added at *t* = 0 h; Experiments were terminated after 3 hours. (n.s, not significant; **, p-value<0.01). Scheme b was created in BioRender. https://BioRender.com/xxp035x

We first validated the AND-gate response using green fluorescent protein (GFP) as a reporter. Fluorescence increased only in the presence of both inducers, confirming the expected AND-gate behavior (Fig. 7c; See Supplementary Section 1, Supplementary Fig. 5a). We then replaced GFP with the ΦX174 lysis gene *E* and examined bacterial growth under all four input combinations of [AHL,CHL]: [0,0], [0,1], [1,0], and [1,1] (Fig. 7d). Bacteria exhibited normal growth without induction, whereas simultaneous addition of both inputs inhibited bacterial growth, consistent with activation of the lysis circuit (see Supplementary Section 1, Supplementary Fig. 5b).

The electrical response of the geno-electronic device was consistent with the logic-gate behavior. In the OFF states, [0,1] and [1,0], where bacterial growth was largely maintained, and the device resistance remained stable compared to the non-induced state (Fig. 7e; p-value=0.3 and p-value=0.8, respectively), with *R_f_/R_0_*≈2, where *R_f_* and *R_0_* corresponds to initial and final resistance value respectively. In contrast, activation of the AND gate in the ON state, [1,1] response, produced a significantly larger resistance change (*R_f_/R_0_* ≈60, *P-value* = 0.002), reaching the kiloohm range.

This response is consistent with both AND-gate-mediated bacterial lysis and tungsten nanowire corrosion. SEM analysis further revealed pronounced surface degradation under lysis-inducing conditions, whereas devices exposed to growing bacterial cultures retained a more continuous tungsten surface (Fig. 7 f–i). The corresponding truth table (Fig. 7 j) summarizes inputs and outputs of the geno-electronic device. These results demonstrate the integration of two molecular inputs into a genetically controlled resistance-switching response.

### Geno-electronic device-based blood sensing

To investigate the potential of the geno-electronic device for biological sensing, we developed a heme-responsive system based on heme-responsive genetic regulation^5,35^. Heme is an iron-containing cofactor of haemoglobin and is released when red blood cells are lysed or degraded and serves as a molecular indicator of blood in biological samples, including stool^36^. Blood detection in the gastrointestinal tract is clinically important, as bleeding can indicate underlying pathological conditions and is associated with significant morbidity and mortality^37^. In this system (Fig. 8a), the outer membrane transporter ChuA facilitates heme uptake^38^, allowing intracellular heme to interact with the *Lactococcus lactis* transcriptional repressor HrtR^39^, which regulates the heme-responsive P_L(HrtO)_ promoter^5^. Our initial design placed the ΦX174 lysis gene E directly under P_L(HrtO)_ control. However, repeated plasmid assembly attempts resulted in mutations, potentially due to leakiness. To overcome this limitation, we implemented a cascade architecture using the low-basal-activity P_LuxR_ promoter (Fig. 8a). In this design, heme does not activate the lysis gene directly; instead, it activates LuxR production through the heme-responsive module. Heme-responsive activation drives LuxR expression, which, in the presence of AHL, activates P_LuxR_ and induces expression of the lysis gene. (Bacterial growth at different input combinations and the effects of basal promoter activity are presented in Supplementary Section 1, Supplementary Fig. 6).

**Figure 8.**
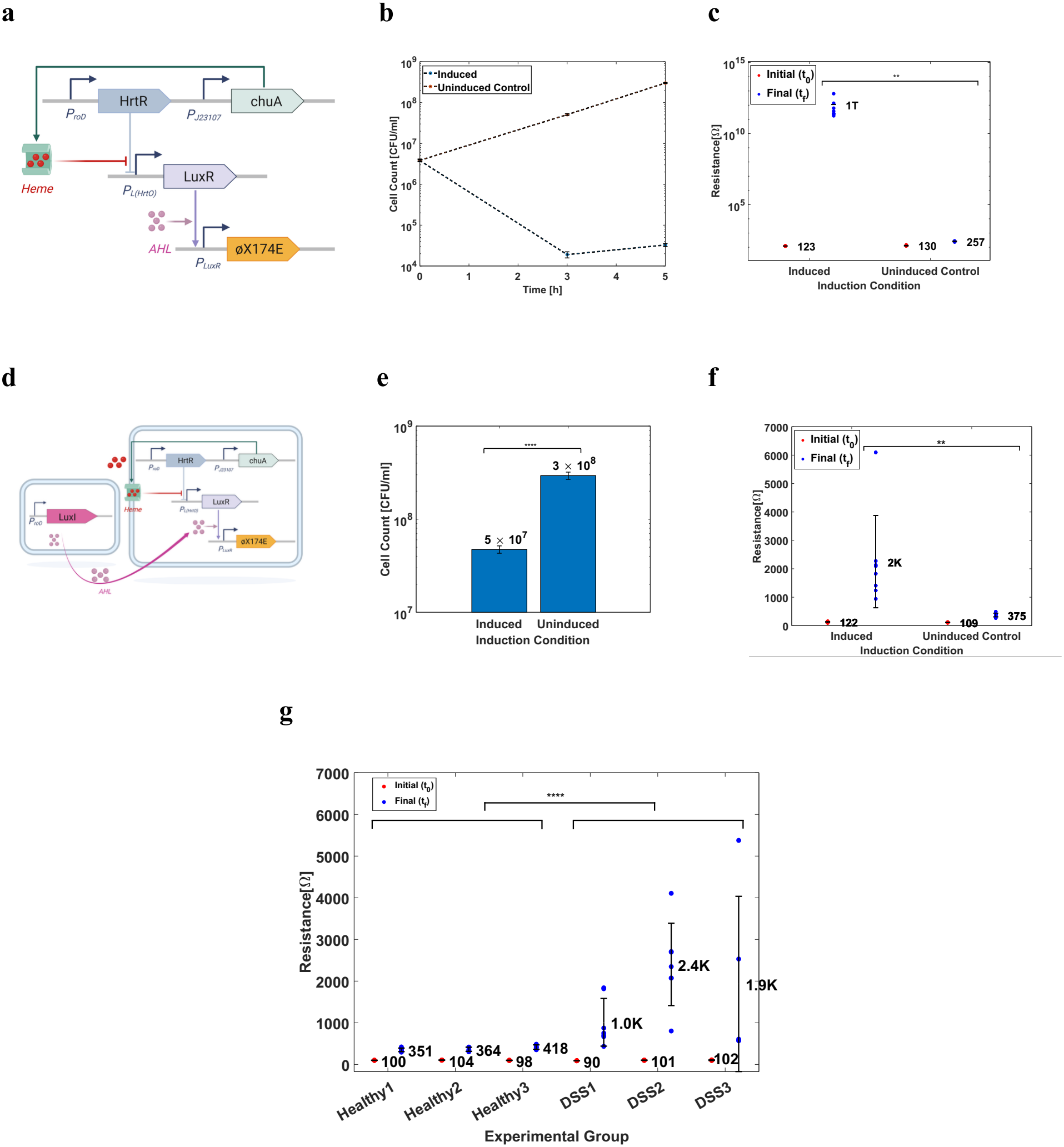
Heme-responsive bacterial sensing and geno-electronic detection. **(a)** Schematic of the heme-responsive lysis circuit, in which ChuA-mediated heme uptake activates LuxR expression through HrtR/P_L(HrtO)_, enabling AHL-dependent lysis. **(b)** Bacterial viability following induction with heme (4 µM) and AHL (100 nM) at *t* = 0 (45 mL culture). **(c)** Resistance response tungsten nanowire devices with and without heme and AHL induction. **(d)** Schematic of the bacterial consortium comprising AHL-producing sender cells and heme-responsive receiver cells. **(e)** Viable cell counts of the consortium (sender-to-receiver ratio, 1:25) following heme induction in a 400 µL system. **(f)** Resistance response of tungsten nanowire devices interfaced with the engineered bacterial consortium following heme induction. **(g)** Resistance response of geno-electronic device to fecal samples from healthy and DSS-treated mice. Cell counts are presented as mean ± SD from five independent plating replicates. (**, p-value<0.01; ****, p-value<0.0001). schemes a and d were created in BioRender. https://BioRender.com/xxp035x

We first evaluated the heme-responsive sensing system by externally supplying AHL and heme and monitoring bacterial growth over time. Induction resulted in a progressive decline in bacterial viability compared with non-induced controls, consistent with activation of the engineered lysis circuit (Fig. 8b; for time-dependent blood lysis system, see Supplementary Section 1, Supplementary Fig. 7). Correspondingly, device resistance increased markedly following induction by the end of the experiment (Fig. 8c).

To eliminate the need for external AHL supplementation, we next engineered a bacterial consortium comprising two populations: sender cells constitutively expressing the LuxI synthase to produce AHL, and receiver cells carrying the heme- and AHL-responsive lysis circuit (Fig. 8d). In this configuration, AHL produced by the sender population serves as an intercellular communication signal, enabling heme-dependent activation of the receiver cells in the presence of heme. We next evaluated the consortium at a sender-to-receiver ratio of 1:25 by monitoring bacterial growth and device resistance over time (see Supplementary Section 1, Supplementary Fig. 8).

To accommodate limited sample availability, we reduced the experimental volume to 400 µL. Heme induction significantly decreased bacterial viability compared with the non-induced control (*P-value* = 3.1 × 10⁻⁸; Fig. 8e), accompanied by a pronounced increase in device resistance with *R_f_/R_0_*≈18, compared with only *R_f_/R_0_*≈3 in the absence of heme (*P-value* = 0.003; Fig. 8f). However, the bacterial viability and resistance profiles differed from those observed in the single-population system, likely reflecting the distinct dynamics of the sender population. Unlike the receiver cells, the sender cells are not programmed to undergo heme-dependent lysis and therefore continue growing. Furthermore, the time required for AHL to accumulate to a level sufficient to trigger receiver-cell lysis introduces an additional delay, allowing live bacteria to replicate and further enhance EPS formation and nanowire protection.

Finally, we evaluated the geno-electronic system *ex vivo* using fecal samples from a dextran sodium sulfate (DSS)-induced murine model of acute colitis, which is associated with intestinal inflammation and bleeding (see Methods). Samples were prepared by combining LB medium, filtered fecal samples, and the engineered bacterial consortium at a volumetric ratio of 1:3:4, yielding a final volume of 400µL. Devices exposed to fecal samples from DSS-treated mice exhibited significantly greater resistance changes than those exposed to samples from healthy controls, *R_f_/R_0_*≈18, in comparison to *R_f_/R_0_*≈4 of healthy mice (*P-value* = 2 × 10⁻⁵; Fig. 8g), supporting the potential of the system to detect bleeding-associated biomarkers in complex biological samples. Resistance changes in healthy controls were higher than expected, potentially reflecting basal promoter activity and unintended bacterial lysis (see Supplementary Section 1, Supplementary Fig. 9b).

## Discussion

In this study we introduce a geno-electronic platform that interfaces engineered genetic circuits with metallic tungsten nanowires, enabling biological responses to be encoded as persistent electrical resistance states. Engineered bacteria serve as biological sensing and processing units, while tungsten nanowires record their responses through corrosion-dependent changes in resistance. By exploiting the competition between electrochemical corrosion and biologically mediated surface protection, the platform establishes a direct link between synthetic biological sensing and computation and electronic information storage. We demonstrate the versatility of this approach through programmable single-input sensing, two-input AND-gate logic, multicellular bacterial consortia, and *ex vivo* blood detection using mouse fecal samples.

The central principle underlying our platform is inspired by the natural bacteria–metal interactions: we program the biology, and the material remembers the response. Our proposed mechanism is based on extracellular polymeric substances (EPS) produced by surviving bacteria contribute to the formation of a protective interface that inhibits and suppresses tungsten corrosion and stabilizes electrical resistance. Conversely, bacterial lysis occurring before sufficient protection develops accelerates tungsten’s degradation and potentially leading to electrical cut-off. The irreversible corrosion-induced changes in nanowire geometry enable persistent recording of biological events without continuous electrical power. The persistence of bacterial protection after lysis induction at 6 h (Fig. 6), together with the absence of protection in cell-free supernatant (supplementary Fig.4), suggests that corrosion suppression involves a surface-associated mechanism rather than soluble factors alone, consistent with the proposed role of EPS.

Building on this proposed mechanism, we developed a biophysical model coupling bacterial growth, EPS accumulation, nanowire corrosion and electrical resistance. The model reproduced the observed device behavior and identified key governing parameters, particularly the ratio of EPS formation to bacterial growth rate and the initial nanowire thickness, as determinants of resistance programming. Both experimental results and model simulations indicate that resistance states are physically encoded through irreversible changes in nanowire thickness, enabling nonvolatile information recording without an applied electrical bias.

A central challenge of the geno-electronic platform is balancing bacterial survival and programmed lysis, as both unintended cell death and sustained bacterial growth can impair resistance switching. Promoter leakiness and basal lysis-gene expression may cause unintended bacterial death and corrosion. Here, we mitigated this limitation using a low-basal-activity promoter and a genetic cascade design that further restricts lysis-gene expression. Additional strategies involve promoter engineering^39,40^, tuning transcription factor binding affinity^41^, or incorporating regulatory network motifs and the incorporation of regulatory network motifs, such as incoherent feedforward loops^42^ or mutual feedback circuits^43^.

Conversely, sustained growth of sender cells in the bacterial consortium may maintain EPS-mediated protection despite induction. In the current multicellular architecture, receiver cell growth is dependent on the presence of heme and sender-derived AHL, whereas sender cell growth is independent of either input. This growth profile potentially maintains nanowire protection even after lysis is activated. Furthermore, EPS may continue to accumulate before AHL reaches the threshold required to trigger receiver cell lysis. We partially addressed this limitation by adjusting the sender-to-receiver ratio. Future designs could coordinate lysis across both populations or developing genetic circuit directly regulating EPS production to improve resistance switching.

Beyond individual sensing devices, geno-electronic networks can be implemented for distributed computation by combining biologically programmable tungsten nanowire through electrical connections Parallel and series configurations can implement AND and OR logic, respectively, while their combination enables more complex Boolean functions, such as three-input majority logic (see Supplementary Section 1, Supplementary Fig. 10). This approach enables Boolean computation through network topology in accordance with Kirchhoff’s circuit laws, without increasing the genetic complexity of individual sensing units.

The combination of molecular programmability and persistent memory without continuous electrical power offers potential for recording transient biological events. Our *ex vivo* experiments with fecal samples from DSS-treated mice demonstrate the feasibility of detecting bleeding-associated signals through resistance changes. With further validation, this approach could enable ingestible diagnostics with electrical readout after the device is excreted in feces. Beyond gastrointestinal sensing, the same genetically programmable resistance-recording mechanism could be adapted to detect other biological biomarkers or environmental contaminants.

## Conclusion

This work introduces geno-electronic devices that integrate engineered bacteria with tungsten nanowire electronics for signal detection and processing without external electrical power. By integrating sensing, responding, and recording within a unified platform, these devices provide a route toward autonomous biological-to-electrical information transduction and storage.

## Material and method

### Bacterial strains

Chemically heat shock and electroporation-competent *E. coli* cells were prepared using standard protocols. Escherichia coli (*E. coli*) 10β strain from New England Biolabs (Beverly, MA) was used for all palsmid construction (genotype: *araD139D (ara-leu) 7697 fhuA lacX74 galK (W80 D (lacZ) M15) mcrA galU recA1 endA1 nupG rpsL (StrR) D (mrr-hsdRMS-mcrBC)*). *E.coli BW25113 strain w*as utilized for engineering and building the bacterial systems (genotype: *lacI*^+^*rrnB*_T14_ Δ*lacZ*_WJ16_ *hsdR*514Δ*araBAD*_AH33_ Δ*rhaBAD*_LD78_ *rph-1*Δ*(araB–D)567* Δ*(rhaD–B) 568* Δ*lacZ4787*(::*rrnB-3*) *hsdR514 rph-1*).

### Bacterial culture

Escherichia coli strains were stored in glycerol stocks at −80 °C and then grown overnight at 37 °C in SSI5 shaking incubator (Shel Laboratories) at 200 rpm in 5 ml of LB medium (10 g/l NaCl, 10 g/l tryptone, and 5 g/l yeast extract) with the appropriate antibiotics. On the next day, prior the experiment, bacteria were diluted again 1:100 in fresh LB with antibiotics. For quantitative assessment, viable cell counts were determined using the colony-forming unit (CFU) method and expressed as CFU/ml. Samples were serially diluted tenfold, and 20 µl aliquots (droplets) of the diluted cultures were plated onto LB agar plates. Colonies were counted following overnight incubation at 37 °C.

### Plate reader measurements

Kinetic measurements were performed using a Synergy H1 monochromator-based multimode microplate reader at 37 °C with continuous shaking at a frequency of 282 cycles per minute (cpm). GFP fluorescence and optical density were measured at 20-min intervals. GFP fluorescence was recorded at excitation and emission wavelengths of 485 and 516 nm, respectively, and expressed in relative fluorescence units (RFU). Bacterial growth was monitored by measuring optical density at 600 nm (O.D.₆₀₀).

### Plasmid construction and Molecular method

All the plasmids in this work were constructed using basic molecular cloning techniques^44^ or Gibson Assembly^45^. Additional details are provided in Supplementary section 3, Supplementary Table 1 and 2. DNA fragments were digested using FastDigest restriction enzymes (Thermo Fisher Scientific, USA). T4 DNA ligase and Taq DNA polymerase (New England Biolabs, USA) were used for DNA ligation. All cloning and modification steps were performed according to established standard protocol or as recommended by the suppliers. Colony PCR screening for determining the right sequence after transformation was carried out using forward and reverse primer pairs. Positive clones were sequence verified. DNA sequences for building plasmids by PCR with the right primers. PCR was performed with a Bio-Rad S1000™ Thermal Cycler. Primers or synthetic oligonucleotides for gene amplification for PCR were purchased from Integrated DNA Technologies (Coralville, USA). Gibson assembly was carried out using New England Biolabs (Beverly, MA) NEBuilder HiFi DNA assembly cloning kit. Plasmids were transformed into E. coli using a standard heat shock protocol or a MicroPulser electroporator.^46^ Plasmid was extracted from the bacteria using Wizard® Plus SV Minipreps DNA Purification System (Promega, U.S.A). The concentration was determined using Nanodrop2000 device (Thermo scientific). Final DNA sequencing of the plasmids were carried out by Macrogen Sequencing Service (Macrogen Europe, The Netherlands). Macrogen Sequencing Service performed DNA sequencing (Macro-gen Europe, The Netherlands).

### Chemicals

Qurom sensing molecules; AHL, acyl-homoserine lactone 3OC_6_HSL(C_10_H_15_NO_4_) (Sigma–Aldrich, Germany), and CHL, Homoserine lactone 3OHC14:1-HSL(C_18_H_31_NO_4_) (Cayman chemicals, USA) were used as the inducers of our systems. A stock solution of AHL was prepared as 1mM dissolved in ultrapure water (Sigma–Aldrich, Germany), while CHL’s stock solution is 1mM in cold Ethanol (Sigma–Aldrich, Germany). Heme was prepared by dissolving hemin powder (ferric chloride heme or Heme, Sigma–Aldrich, Germany) in 1M NaOH (Sigma–Aldrich, Germany) to a concentration of 25mM, then diluted with UPW to the tested concentrations and sterilized with a 0.22 μm polyether sulfone (PES) filter. A stock solution of Hydrogen peroxide, H₂O₂, 30% w/w was sued for dilutions (J.T. Baker, USA)

### chip Fabrication

The tungsten-based nanowire devices were fabricated on heavily p-doped silicon (Si P++) substrates with a 90-nm-thick SiO₂ insulating layer that electrically isolated the devices from the silicon substrate. A 30-nm-thick tungsten (W) layer was deposited onto the SiO₂/Si substrate by magnetron sputtering. Photolithography using direct laser writing, followed by reactive ion etching (RIE), was performed to define the nanowire geometry. The contact pads were subsequently patterned using a second photolithography step, followed by Titanium/gold (Ti/Au) deposition via electron-beam evaporation. All devices were fabricated at the Technion Micro-Nano Fabrication Unit (MNFU). Additional fabrication details are provided in Supplementary section 3, Supplementary Table 3 and 2.

### I–V measurements

Current–voltage (*I–V*) measurements were performed at room temperature using a Keysight B1500A semiconductor device analyzer connected to a probe station in a two-probe configuration. The applied voltage range was [−0.5,+0.5]V while the corresponding current was measured. The electrical resistance was calculated from the linear region of the *I–V* curve using Ohm’s law, *R* = *V*/*I*.

### ESEM device

The surface morphology of tungsten nanowires was characterized using a Thermo Fisher Prisma environmental scanning electron microscope (ESEM). Immediately after the experiments, samples were rinsed with double-distilled water and 70% ethanol. Prior to imaging, the samples were mounted on aluminium cone stubs using conductive carbon tape. Imaging was performed under a beam energy of 7.5 kV, with water vapor serving as the sole gas in the ESEM chamber.

### Ethics

Mouse experiments were approved by the Technion IACUC (IL-151-10-21 and IL-135-09-22). Human fecal samples were collected from a healthy male volunteer with informed consent under a protocol approved by the Rambam Health Care Campus IRB approval NCT03167398.

### Animal procedures

Four- to five-week-old male and female germ-free (GF) C57BL/6 mice from the Technion colony were housed in a GF facility under a 12-hour light/dark cycle at room temperature. Food and water were available *ad libitum*. Human stool samples stored at −80 °C were resuspended in sterile LB (1 g/10 mL). Humanized mice were obtained by receiving an oral gavage of 200 µL of this fecal suspension.

### Acute DSS-induced colitis mouse model

For acute DSS-induced colitis in humanized mice, they were treated with 3% (w/v) DSS in their drinking water for 9 consecutive days followed by drinking water only. Control mice were administered distilled water. Fecal samples for analysis were collected at different time points before sacrifice. Mice were monitored daily, tracking vital parameters including body weight, behavior, stress response, stool consistency, and blood in stool.

### Feces suspension

Mice fecal samples (10–30mg) were flash-freezed in liquid nitrogen before storing at −80°C^47^. Prior to experiments, samples were thawed on ice, resuspended in sterile LB in 1ml/ per 100mg feces and centrifuged at 4500rpm for 7min at 4°C. The supernatants were collected, filtered using the Millex-VV Syringe Filter Unit, 0.22 µm, PVDF membrane, and supplemented with the appropriate antibiotics.

## Acknowledgements

The authors extend their gratitude to Dr. Tal Gefen, Valeriia Kravchick, and Dr. Rongying Huang of the Technion-Israel Institute of Technology for their invaluable contributions in this work. We acknowledge Technion Micro-Nano Fabrication Unit (MNFU) for fabricated the tungsten nanowire devices.

## Author contributions

N.Z., R.D. and E.Y. designed the study. N.Z. performed the in vitro and ex vivo experiments, designed and constructed the genetic circuits, analyzed the data, and conducted the electrical measurements. T.Kh. and N.Z. performed the SEM imaging, under the supervision of L.Kh.. N.G.Z. supplied fecal sample. E.B. and N.A. designed the tungsten nanowire under the supervision of E.Y.. R.D. and N.Z. developed the mathematical models and performed the simulations. Y.K. provided guidance and assistance with the electrical measurements. N.Z. and R.D. wrote the manuscript. All authors contributed to data analysis, discussed the results, and reviewed and approved the final manuscript.

## Use of Generative Artificial Intelligence Tools

The authors used generative AI tools, including ChatGPT (GPT-5.6 Sol, OpenAI) and Gemini (Gemini 3.8 Flash, Google) to improve the language and readability, support writing MATLAB codes, and assist in the creation of conceptual schematics. The prompts are documented in the Supplementary Section 2. No empirical data, or statistical graphs were generated by AI technologies. All AI-assisted content were reviewed, verified, and edited by the authors, who take full responsibility for the work.

