## Supplementary file for "Engineered Bacteria Program Persistent Electronic States in Nanowires for Sensing and Computation"

ramizda@bm.technion.ac.il

### Table of figures

### Table of tables

### Supplementary Section 1- figure and schemes of experimental data

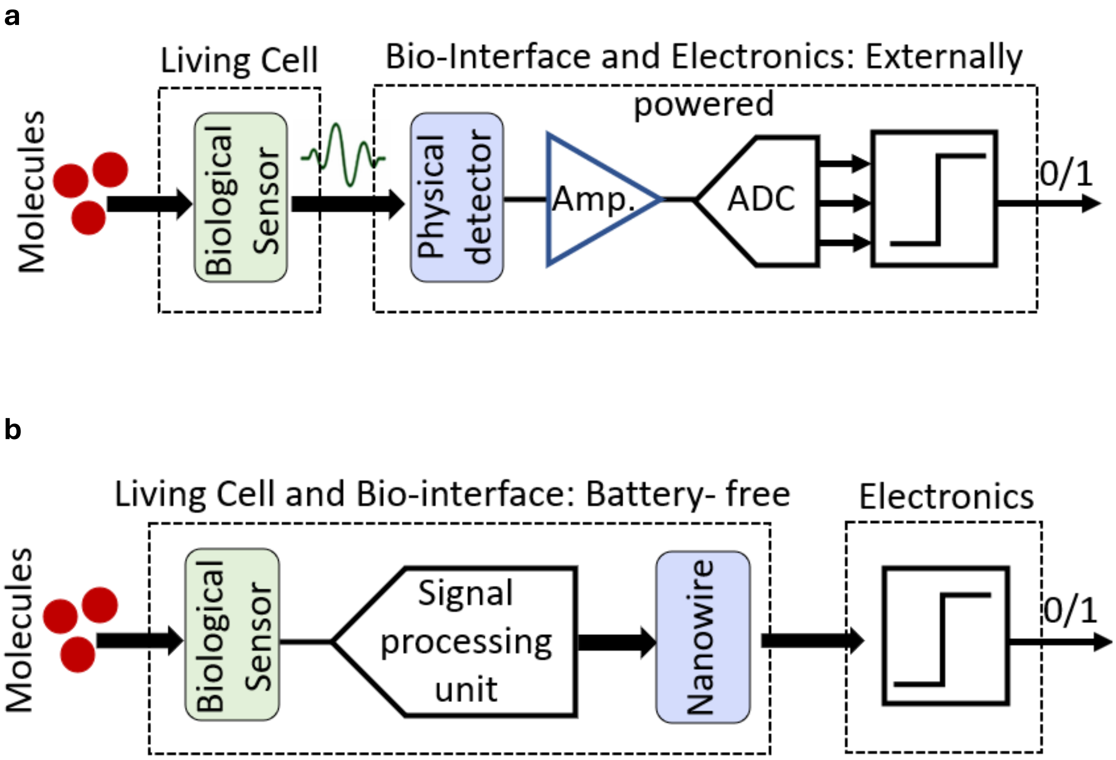

Supplementary Fig. 1| Bioelectronic architectures. (a) Conventional bioelectronic architecture: Biological signals are converted into electrical signals through a physical detector, amplified, digitized, and processed electronically to generate binary outputs (0/1). (b) geno-electrical device architecture in which engineered living cells integrate biological sensing and signal processing with nanowire-based information storage, enabling direct encoding of molecular signals into electronic memory states for binary output (0/1). Biological programming does not require continuous external electrical power; electrical readout is performed separately.

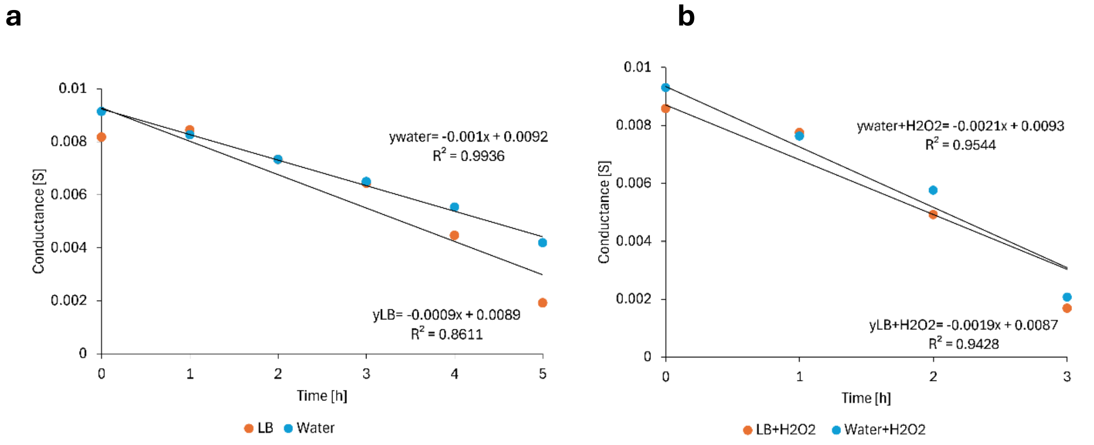

Supplementary Fig. 2| Corrosion kinetics of tungsten nanowire devices**.** (a) Time-dependent conductance change of tungsten nanowire when immersed in LB or water medium. (b) Time-dependent conductance change of tungsten nanowire when immersed in LB or water medium in the presence of $H_2O_2$.

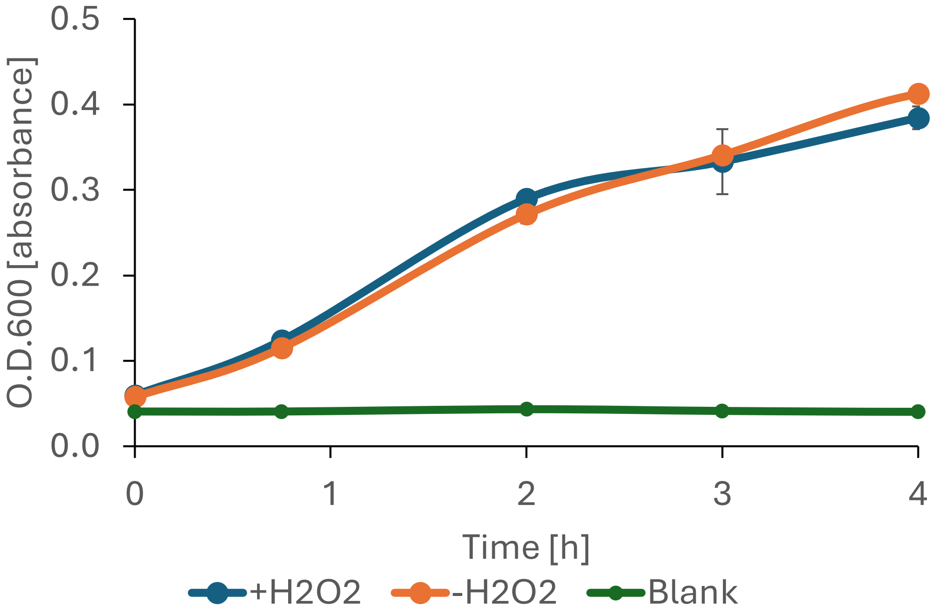

Supplementary Fig. 3 | Effect of $H_2O_2$ on bacterial growth. Bacterial growth in LB medium with or without $H_2O_2$ (1:50,000 dilution of stock) was monitored by measuring optical density at 600 nm ($O.D._{600}$) over 4 h. The blank condition is shown for comparison.

To assess whether soluble bacterial products alone can inhibit corrosion, we compared the resistance of devices exposed to culture supernatant and fresh LB medium. Both devices reached a cut-off. Although the difference was not statistically significant (P-value $= 0.13>0.05$), nanowire protection may arise from multiple complementary mechanisms rather than soluble bacterial products alone.

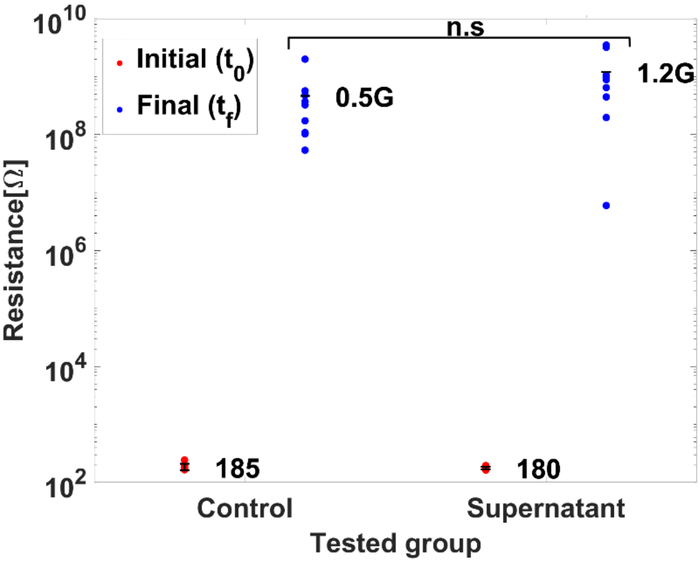

Supplementary Fig. 4 | Effect of bacterial culture supernatant on tungsten nanowire resistance. Bacteria were initially cultured in LB medium (control) for 3 hours in the presence of a tungsten device, till $O.D._{600} = 0.35$. The cultures were then centrifuged to remove bacterial cells, and the collected supernatant was supplemented with kanamycin to inhibit the growth of any remaining viable bacteria. Fresh tungsten nanowire devices were subsequently exposed to either the cell-free supernatant or fresh LB medium as a control. Electrical resistance was measured after 5 hours to assess the protective effect of soluble bacterial products. Points represent individual measurements (p-value$> 0.1$, n.s.).

In the absence of both inputs, or in the presence of AHL alone, bacterial growth was observed. Growth was slower in the presence of CHL alone, potentially reflecting basal activity of the $P_{LuxR}$. When both inputs were present, optical density decreased and subsequently increased. Regrowth may reflect survival of a subpopulation that escaped lysis; plasmid loss or circuit instability are possible explanations

**a**

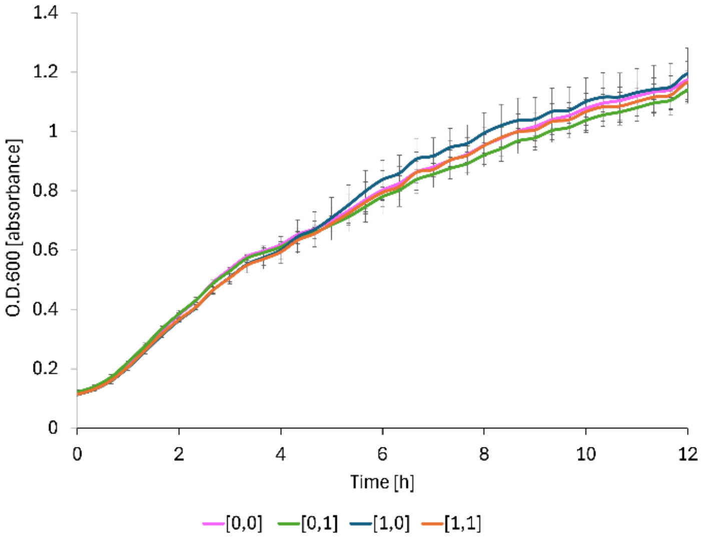

**b**

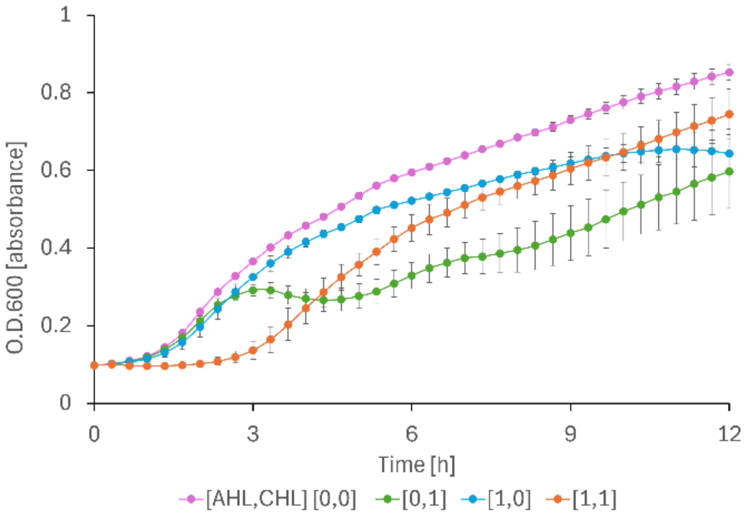

Supplementary Fig. 5|Bacterial growth in the AND-gate system. (a) growth profiles for the circuit with green fluorescent protein (GFP) as the gene output. (b) growth profiles for the circuit with the ΦX174 lysis protein E as the output at different inducers combination.

Lysis activation, in the presence of both inducers, produced a clear reduction in bacterial growth relative to untreated growth. When the inducers were added, bacterial survival decreased, showing that the engineered system retained self-destruction activity. In the absence of Heme, and the presence of AHL, there is a minor effect on bacterial growth. This happens likely due to leakiness of $P_{L(hrtO)}$ promoter that produces LuxR and activates the $P_{LuxR}$ in the presence of AHL.

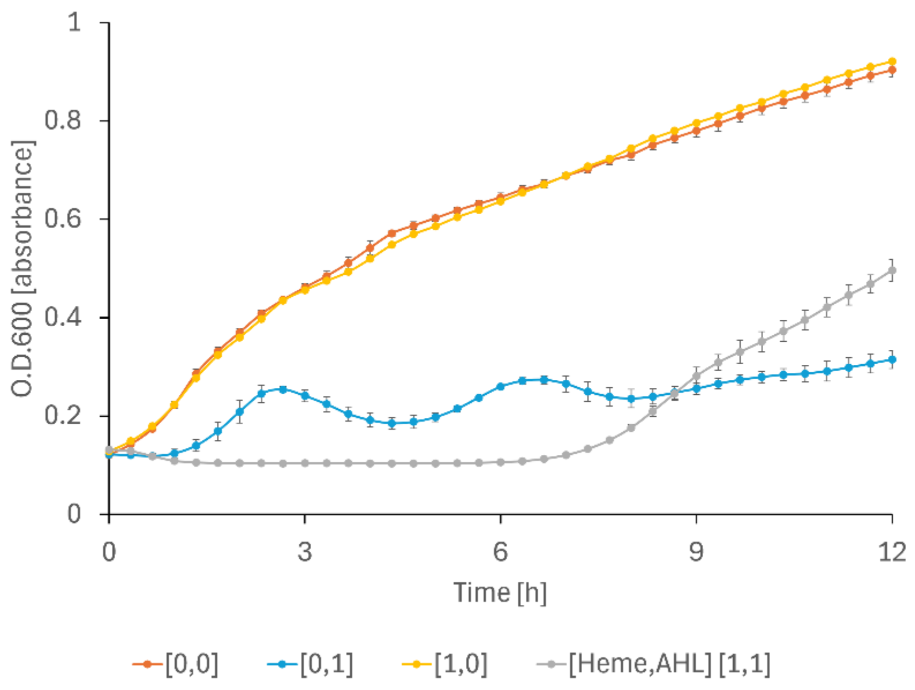

Supplementary Fig. 6 | Heme AHL-induced lysis system. Bacterial growth profiles following addition of the indicated inputs at t = 0 h (heme, 4 µM; AHL, 100 nM).

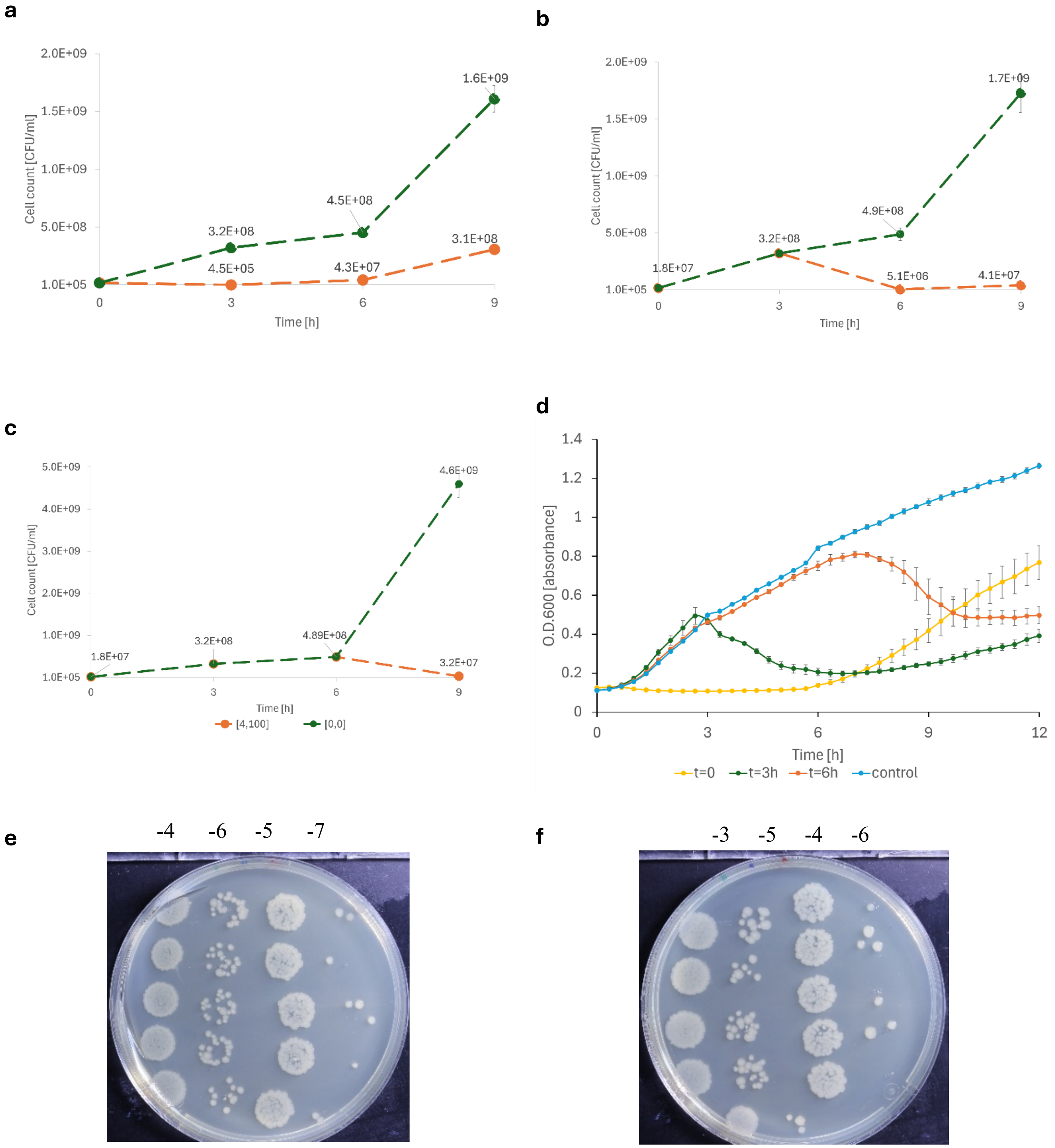

Supplementary Fig. 7 | Time-dependent blood lysis system. (a-c) Cell viability (colony-forming units per millilitre, CFU/ml) following inducers addition at $t = 0$ h (a), $t = 3$ h (b), and $t = 6$ h (c). Data represents the mean ± SD of several 20 µl droplets per condition. (d) Bacterial growth profiles following inducer addition at different time points. (e-f) Representative photographs of E. coli colonies on agar plates following overnight incubation. Cultures were sampled 6 h after inducer addition, without inducers (e), with inducers (f). Inducers were added at t=0h 4 µM heme and 100 nM AHL . Numbers indicate successive tenfold serial dilutions.

The growth profiles of the blood-sensing consortium depended on the initial sender-to-receiver ratio. At high sender-to-receiver ratios (1:10), increased AHL production promoted receiver lysis and reduced overall bacterial growth, even at basal levels without Heme. In contrast, at low sender ratios (1:100), AHL accumulation is insufficient to efficiently activate the lysis circuit of the dominant population of the receiver, resulting in weaker lysis and higher cell density. At intermediate ratios (1:25 and 1:50), an initial increase in optical density was observed, likely reflecting bacterial growth and the gradual accumulation of AHL by the sender population before lysis initiation. Notably, at high sender ratios, promoter leakiness likely causes partial receiver lysis even in the absence of Heme, whereas low sender ratios exhibited normal growth without heme due to reduced effective AHL signalling.

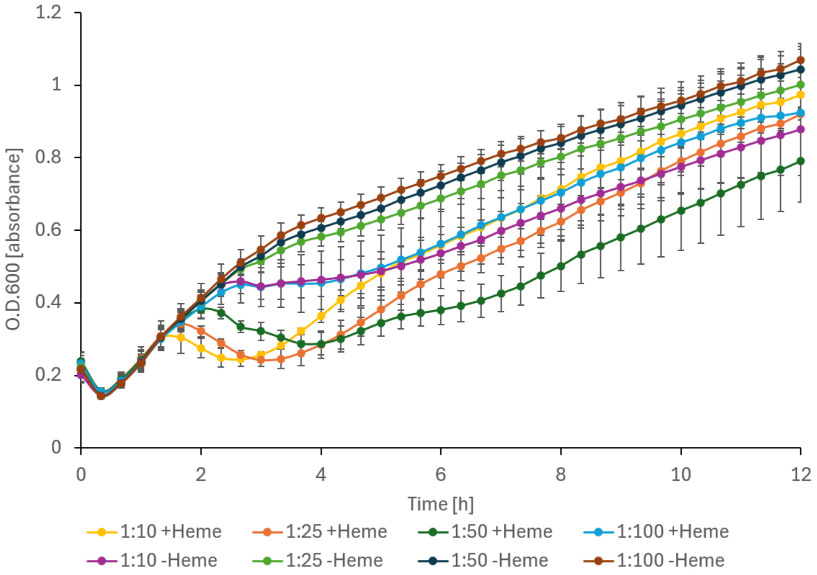

Supplementary Fig. 8| Growth profiles of the blood-sensing bacterial consortium at different sender-to-receiver ratios. Growth profiles are shown for initial sender:receiver ratios of 1:10, 1:25, 1:50 and 1:100 in the indicated Heme conditions.

**a**

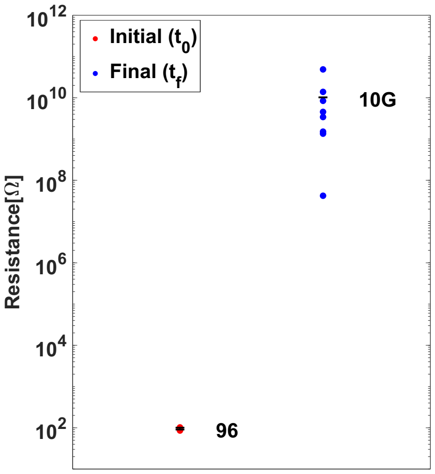

**b**

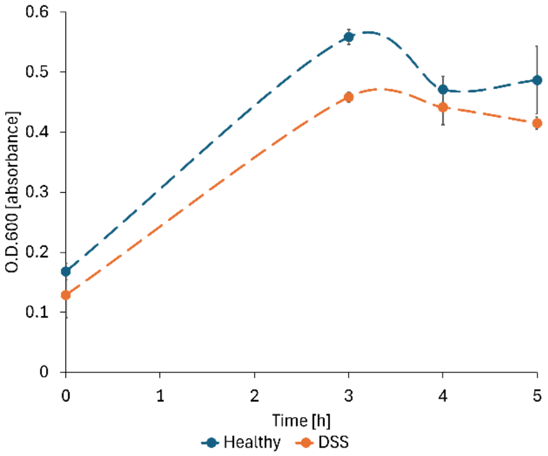

Supplementary Fig. 9| Ex-vivo evaluation of blood-sensing bacterial consortium. (a) Electrical response of the geno-electric device following immersion in a fecal sample collected from a healthy mouse (final volume 400 µL). (b) Bacterial growth profiles of the blood-sensing consortium in fecal samples from healthy and DSS-treated mice.

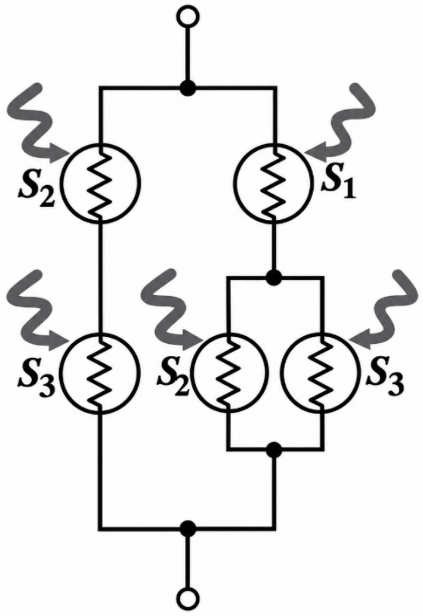

Supplementary Fig. 10 | Conceptual design of programmable gene–electronic logic networks. Each geno–electronic device functions as a biologically programmable resistor controlled by molecular inputs. Parallel and serial connections implement OR and AND logic gates, respectively. A three-input majority gate is implemented using geno-electric devices. The output becomes conductive when at least two of the three inputs are active. Biologically controlled corrosion enables persistent resistance states, allowing data storage without continuous external power, with energy required only for subsequent electrical readout.

#### Supplementary Section 2- AI-assisted generation of scientific schematics

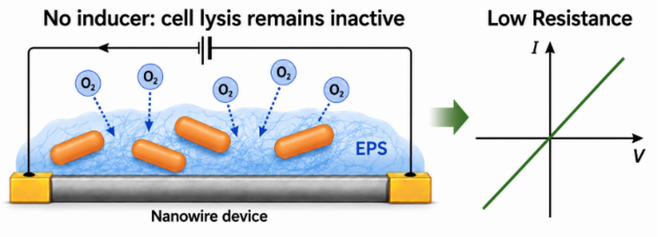

Prompt for figure 1(a): An educational scientific diagram of a nanowire device. On the left, text at the top reads 'No inducer: cell lysis remains inactive'. Below this text, a biological illustration shows a nanowire device covered by extracellular polymeric substance (EPS) containing orange bacterial cells and downwards blue oxygen arrows. On the right, text at the top reads 'Low Resistance', accompanied by an I-V graph with a steep green line passing through the origin.

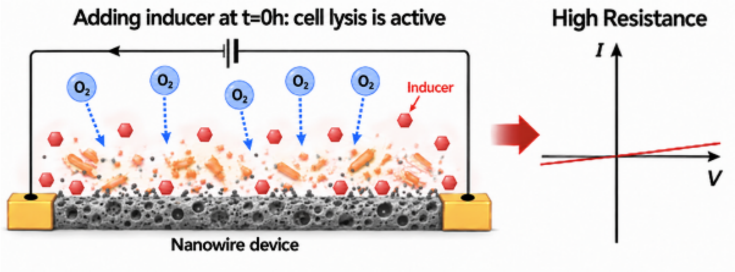

Prompt for figure 1(b): An educational scientific diagram of a nanowire device. On the left, text at the top reads 'Adding inducer at t=0h: cell lysis is active'. Below this text, a biological illustration shows a nanowire device covered by lysed and broken orange bacterial cells and downwards blue oxygen arrows. Hexagonal red molecules, explicitly labeled 'Inducer'. On the right, text at the top reads 'High Resistance', accompanied by an I-V graph with a very low, flat slope passing through the origin . break all the orange bacetria make the pink bachkgorund blurred, more to white make the grey nanowire area with small pores on the top, add black dots above the nanowire, illustrating corrosion.

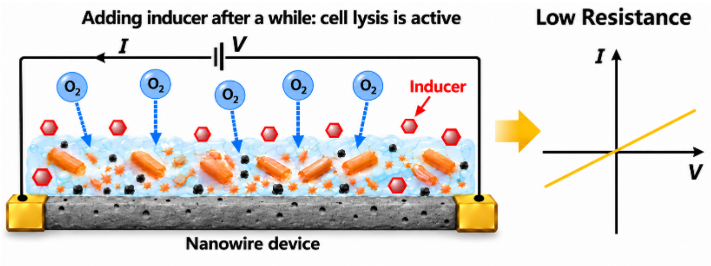

Prompt for figure 1(c): An educational scientific diagram of a nanowire device. On the left, text at the top reads ‘Adding inducer after a while : cell lysis is active’. Below this text, a biological illustration shows a nanowire device covered by lysed and broken orange bacterial cells and downwards blue oxygen arrows. The nanowire device covered with blue EPS. Hexagonal red molecules, explicitly labelled 'Inducer'. On the right, text at the top reads 'Low Resistance', accompanied by an I-V graph with a low, slope yellow curve passing through the origin. make the grey nanowire area with 10 small pores on the top, add black dots above the nanowire, illustrating partial corrosion.

Supplementary Fig. 11| AI-generated scientific schematics and associated prompts for Fig. 1 of the main manuscript. The schematics were generated using ChatGPT to visually illustrate the proposed biological and electrochemical mechanisms. The illustrations were reviewed by the authors for scientific accuracy.

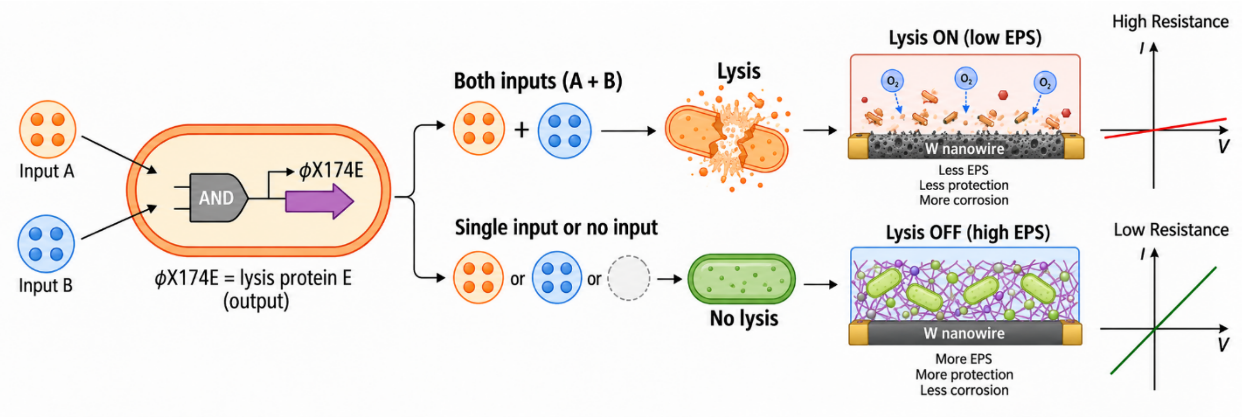

“Prompt for figure 7(a): Create a clean scientific infographic on a white background illustrating a synthetic biology AND-gate that controls bacterial lysis.

On the left, show two circular input icons:

Input A: orange outline with four small orange dots inside.

Input B: blue outline with four small blue dots inside.

Draw black arrows from both inputs into a large horizontal rounded bacterial/capsule-shaped cell with a pale beige fill and orange outline. Inside the cell, show a grey AND logic gate receiving the two inputs. The AND gate leads to a purple output arrow labelled ϕX174E.

Beneath the cell write:

ϕX174E = lysis protein E (output)

From the right side of the central cell, split the pathway into two branches.

Upper branch:

Title: Both inputs (A + B)

Show the orange Input A icon plus the blue Input B icon, followed by a black arrow pointing to a visibly ruptured/lysed bacterium. Above the lysed bacterium write Lysis.

Lower branch:

Title: Single input or no input

Show the orange Input A icon, then the word or, then the blue Input B icon, then or, then an empty/no-input symbol shown as a dashed grey circle. Continue with a black arrow pointing to an intact bacterium. Beneath the intact bacterium write No lysis.

Use a flat vector scientific-illustration style, crisp black arrows and text consistent line weights, white space, for a professional figure suitable for a scientific paper.

ϕX174E = lysis protein E (output)

From the right side of the central cell, split the diagram into two horizontal branches.

Upper branch

Title: Both inputs (A + B)

Show the orange Input A icon, a + sign, and the blue Input B icon. Follow with a black arrow to an orange bacterium undergoing clear rupture/lysis. Above the lysed bacterium write:

Lysis

Continue with a black arrow to a simplified electrochemical/electrode panel. Show a grey horizontal bar labelled: W-nanowire

Above the electrode, illustrate sparse orange bacterial fragments, blue $O_2$ circles, red circular species, reduced extracellular matrix / EPS, small corrosion or surface-damage features.

Above this panel write: Lysis ON (low EPS)

Below it write: Less EPS, Less protection, More corrosion

Lower branch

Title: Single input or no input

Show orange Input A icon, the word or, blue Input B icon, the word or, a dashed gray empty circle representing no input.

Follow with a black arrow to an intact green bacterium. Beneath it write: No lysis

Continue with a black arrow to a second electrode panel matching the upper panel in size and style. Show: a grey horizontal W-nanowrire, dense purple EPS/network material, intact green bacteria embedded in the EPS, blue $O_2$ circles, small colored matrix components, no visible electrode damage.

Above this panel write: Lysis OFF (high EPS)

Below it write: More EPS, More protection, Less corrosion”

Supplementary Fig. 12| AI-generated scientific schematics and associated prompts for Fig. 7a of the main manuscript. The schematics were generated using ChatGPT (OpenAI) to visually illustrate AND gate function and the proposed biological and electrochemical mechanisms. The illustrations were reviewed by the authors for scientific accuracy.

### Supplementary Section 3- Tables

**Supplementary Table 1** | DNA sequences of the genetic circuits in this study

| **Part** | **DNA sequence** |
| --- | --- |
| **CmR** | ATGGAGAAAAAAATCACTGGATATACCACCGTTGATATATCCCAATGGCATCGTAAAGAACATTTTGAGGCATTTCAGTCAGTTGCTCAATGTACCTATAACCAGACCGTTCAGCTGGATATTACGGCCTTTTTAAAGACCGTAAAGAAAAATAAGCACAAGTTTTATCCGGCCTTTATTCACATTCTTGCCCGCCTGATGAATGCTCATCCGGAATTTCGTATGGCAATGAAAGACGGTGAGCTGGTGATATGGGATAGTGTTCACCCTTGTTACACCGTTTTCCATGAGCAAACTGAAACGTTTTCATCGCTCTGGAGTGAATACCACGACGATTTCCGGCAGTTTCTACACATATATTCGCAAGATGTGGCGTGTTACGGTGAAAACCTGGCCTATTTCCCTAAAGGGTTTATTGAGAATATGTTTTTCGTCTCAGCCAATCCCTGGGTGAGTTTCACCAGTTTTGATTTAAACGTGGCCAATATGGACAACTTCTTCGCCCCCGTTTTCACCATGGGCAAATATTATACGCAAGGCGACAAGGTGCTGATGCCGCTGGCGATTCAGGTTCATCATGCCGTTTGTGATGGCTTCCATGTCGGCAGAATGCTTAATGAATTACAACAGTACTGCGATGAGTGGCAGGGCGGGGCGTAA |
| **KanR** | ATGATTGAACAAGATGGATTGCACGCAGGTTCTCCGGCCGCTTGGGTGGAGAGGCTATTCGGCTATGACTGGCACAACAGACAATCGGCTGCTCTGATGCCGCCGTGTTCCGGCTGTCAGCGCAGGGGCGCCCGGTTCTTTTTGTCAAGACCGACCTGTCCGGTGCCCTGAATGAACTGCAGGACGAGGCAGCGCGGCTATCGTGGCTGGCCACGACGGGCGTTCCTTGCGCAGCTGTGCTCGACGTTGTCACTGAAGCGGGAAGGGACTGGCTGCTATTGGGCGAAGTGCCGGGGCAGGATCTCCTGTCATCTCACCTTGCTCCTGCCGAGAAAGTATCCATCATGGCTGATGCAATGCGGCGGCTGCATACGCTTGATCCGGCTACCTGCCCATTCGACCACCAAGCGAAACATCGCATCGAGCGAGCACGTACTCGGATGGAAGCCGGTCTTGTCGATCAGGATGATCTGGACGAAGAGCATCAGGGGCTCGCGCCAGCCGAACTGTTCGCCAGGCTCAAGGCGCGCATGCCCGACGGCGAGGATCTCGTCGTGACCCATGGCGATGCCTGCTTGCCGAATATCATGGTGGAAAATGGCCGCTTTTCTGGATTCATCGACTGTGGCCGGCTGGGTGTGGCGGACCGCTATCAGGACATAGCGTTGGCTACCCGTGATATTGCTGAAGAGCTTGGCGGCGAATGGGCTGACCGCTTCCTCGTGCTTTACGGTATCGCCGCTCCCGATTCGCAGCGCATCGCCTTCTATCGCCTTCTTGACGAGTTCTTCTGA |
| **AmpR/CarbR** | CACCCAGAAACGCTGGTGAAAGTAAAAGATGCTGAAGATCAGTTGGGTGCACGAGTGGGTTACATCGAACTGGATCTCAACAGCGGTAAGATCCTTGAGAGTTTTCGCCCCGAAGAACGTTTTCCAATGATGAGCACTTTTAAAGTTCTGCTATGTGGCGCGGTATTATCCCGTATTGACGCCGGGCAAGAGCAACTCGGTCGCCGCATACACTATTCTCAGAATGACTTGGTTGAGTACTCACCAGTCACAGAAAAGCATCTTACGGATGGCATGACAGTAAGAGAATTATGCAGTGCTGCCATAACCATGAGTGATAACACTGCGGCCAACTTACTTCTGACAACGATCGGAGGACCGAAGGAGCTAACCGCTTTTTTGCACAACATGGGGGATCATGTA |

| | |
|---|---|
| | ACTCGCCTTGATCGTTGGGAACCGGAGCTGAATGAAGCCATACCAAACGA<br>CGAGCGTGACACCACGATGCCTGTAGCAATGGCAACAACGTTGCGCAAA<br>CTATTAACTGGCGAACTACTTACTCTAGCTTCCCGGCAACAATTAATAGACT<br>GGATGGAGGCGGATAAAGTTGCAGGACCACTTCTGCGCTCGGCCCTTCC<br>GGCTGGCTGGTTTATTGCTGATAAATCTGGAGCCGGTGAGCGTGGGTCTC<br>GCGGTATCATTGCAGCACTGGGGCCAGATGGTAAGCCCTCCCGTATCGT<br>AGTTATCTACACGACGGGGAGTCAGGCAACTATGGATGAACGAAATAGAC<br>AGATCGCTGAGATAGGTGCCTCACTGATTAAGCATTGGTAA |
| **p15A (medium copy number)** | TTGAGATCGTTTTGGTCTGCGCGTAATCTCTTGCTCTGAAAACGAAAAAACC<br>GCCTTGCAGGGCGGTTTTTCGAAGGTTCTCTGAGCTACCAACTCTTTGAAC<br>CGAGGTAACTGGCTTGGAGGAGCGCAGTCACCAAAACTTGTCCTTTCAGT<br>TTAGCCTTAACCGGCGCATGACTTCAAGACTAACTCCTCTAAATCAATTAC<br>CAGTGGCTGCTGCCAGTGGTGCTTTTGCATGTCTTTCCGGGTTGGACTCAA<br>GACGATAGTTACCGGATAAGGCGCAGCGGTCGGACTGAACGGGGGGTT<br>CGTGCATACAGTCCAGCTTGGAGCGAACTGCCTACCCGGAACTGAGTGT<br>CAGGCGTGGAATGAGACAAACGCGGCCATAACAGCGGAATGACACCGG<br>TAAACCGAAAGGCAGGAACAGGAGAGCGCACGAGGGAGCCGCCAGGG<br>GGAAACGCCTGGTATCTTTATAGTCCTGTCGGGTTTCGCCACCACTGATTT<br>GAGCGTCAGATTTCGTGATGCTTGTCAGGGGGGCGGAGCCTATGGAAA |
| **ColE1 (high copy number)** | TTGAGATCCTTTTTTTCTGCGCGTAATCTGCTGCTTGCAAACAAAAAAACCA<br>CCGCTACCAGCGGTGGTTTGTTTGCCGGATCAAGAGCTACCAACTCTTTTT<br>CCGAAGGTAACTGGCTTCAGCAGAGCGCAGATACCAAATACTGTCCTTCT<br>AGTGTAGCCGTAGTTAGGCCACCACTTCAAGAACTCTGTAGCACCGCCTA<br>CATACCTCGCTCTGCTAATCCTGTTACCAGTGGCTGCTGCCAGTGGCGAT<br>AAGTCGTGTCTTACCGGGTTGGACTCAAGACGATAGTTACCGGATAAGGC<br>GCAGCGGTCGGGCTGAACGGGGGGTTCGTGCACACAGCCCAGCTTGGA<br>GCGAACGACCTACACCGAACTGAGATACCTACAGCGTGAGCATTGAGAA<br>AGCGCCACGCTTCCCGAAGGGAGAAAGGCGGACAGGTATCCGGTAAGC<br>GGCAGGGTCGGAACAGGAGAGCGCACGAGGGAGCTTCCAGGGGGAAA<br>CGCCTGGTATCTTTATAGTCCTGTCGGGTTTCGCCACCTCTGACTTGAGCG<br>TCGATTTTTGTGATGCTCGTCAGGGGGGCGGAGCCTATGGAAA |
| **pSC101 (low copy number)** | GTTTTGCTGCCCGCAAACGGGCTGTTCTGGTGTTGCTAGTTTGTTATCAGAA<br>TCGCAGATCCGGCTTCAGCCGGTTTGCCGGCTGAAAGCGCTATTTCTTCC<br>AGAATTGCCATGATTTTTTCCCCACGGGAGGCGTCACTGGCTCCCGTGTT<br>GTCGGCAGCTTTGATTCGATAAGCAGCATCGCCTGTTTCAGGCTGTCTATG<br>TGTGACTGTTGAGCTGTAACAAGTTGTCTCAGGTGTTCAATTTCATGTTCTAG<br>TTGCTTTGTTTTACTGGTTTCACCTGTTCTATTAGGTGTTACATGCTGTTCATC<br>TGTTACATTGTCGATCTGTTCATGGTGAACAGCTTTAAATGCACCAAAAACT<br>CGTAAAAGCTCTGATGTATCTATCTTTTTTACACCGTTTTCATCTGTGCATATG<br>GACAGTTTTCCCTTTGATATCTAACGGTGAACAGTTGTTCTACTTTTGTTTGTT<br>AGTCTTGATGCTTCACTGATAGATACAAGAGCCATAAGAACCTCAGATCCT |

| | |
| --- | --- |
| | TCCGTATTTAGCCAGTATGTTCTCTAGTGTGGTTCGTTGTTTTTGCGTGAGCC<br>ATGAGAACGAACCATTGAGATCATGCTTACTTTGCATGTCACTCAAAAATTTT<br>GCCTCAAAACTGGTGAGCTGAATTTTTGCAGTTAAAGCATCGTGTAGTGTTT<br>TTCTTAGTCCGTTACGTAGGTAGGAATCTGATGTAATGGTTGTTGGTATTTTG<br>TCACCATTCATTTTTATCTGGTTGTTCTCAAGTTCGGTTACGAGATCCATTTGT<br>CTATCTAGTTCAACTTGGAAAATCAACGTATCAGTCGGGCGGCCTCGCTTA<br>TCAACCACCAATTTCATATTGCTGTAAGTGTTTAAATCTTTACTTATTGGTTTC<br>AAAACCCATTGGTTAAGCCTTTTAAACTCATGGTAGTTATTTTCAAGCATTAA<br>CATGAACTTAAATTCATCAAGGCTAATCTCTATATTTGCCTTGTGAGTTTTCTT<br>TTGTGTTAGTTCTTTTAATAACCACTCATAAATCCTCATAGAGTATTTGTTTTCA<br>AAAGACTTAACATGTTCCAGATTATATTTTATGAATTTTTTTAACTGGAAAAGAT<br>AAGGCAATATCTCTTCACTAAAAACTAATTCTAATTTTTCGCTTGAGAACTTG<br>GCATAGTTTGTCCACTGGAAAATCTCAAAGCCTTTAACCAAAGGATTCCTG<br>ATTTCCACAGTTCTCGTCATCAGCTCTCTGGTTGCTTTAGCTAATACACCAT<br>AAGCATTTTCCCTACTGATGTTCATCATCTGAGCGTATTGGTTATAAGTGAAC<br>GATACCGTCCGTTCTTTCCTTGTAGGGTTTTCAATCGTGGGGTTGAGTAGTG<br>CCACACAGCATAAAATTAGCTTGGTTTCATGCTCCGTTAAGTCATAGCGAC<br>TAATCGCTAGTTCATTTGCTTTGAAAACAACTAATTCAGACATACATCTCAAT<br>TGGTCTAGGTGATTTTAATCACTATACCAATTGAGATGGGCTAGTCAATGAT<br>AATTACTAGTCCTTTTCCTTTGAGTTGTGGGTATCTGTAAATTCTGCTAGACC<br>TTTGCTGGAAAACTTGTAAATTCTGCTAGACCCTCTGTAAATTCCGCTAGAC<br>CTTTGTGTGTTTTTTTTGTTTATATTCAAGTGGTTATAATTTATAGAATAAAGAAA<br>GAATAAAAAAAGATAAAAAGAATAGATCCCAGCCCTGTGTATAACTCACTA<br>CTTTAGTCAGTTCCGCAGTATTACAAAAGGATGTCGCAAACGCTGTTTGCT<br>CCTCTACAAAACAGACCTTAAAACCCTAAAGGCTTAAGTAGCACCCTCGC<br>AAGCTCGGGCAAATCGCTGAATATTCCTTTTGTCTCCGACCATCAGGCAC<br>CTGAGTCGCTGTCTTTTTCGTGACATTCAGTTCGCTGCGCTCACGGCTCTG<br>GCAGTGAATGGGGGTAAATGGCACTACAGGCGCCTTTTATGGATTCATGC<br>AAGGAAACTACCCATAATACAAGAAAAGCCCGTCACGGGCTTCTCAGGG<br>CGTTTTATGGCGGGTCTGCTATGTGGTGCTATCTGACTTTTTGCTGTTCAGC<br>AGTTCCTGCCCTCTGATTTTCCAGTCTGACCACTTCGGATTATCCCGTGAC<br>AGGTCATTCAGACTGGCTAATGCACCCAGTAAGGCAGCGGTATCATCAAC<br>AGGCTTACCCGTCTTACTGTCCCTAGTGCTTGG |
| **T7p** | TAATACGACTCACTATAGG |
| **PLuxR(LBL)** | ACCTGTAGGATCGTACAGGTTTACGCAAGAAAATGGTTTGTTACTTTCGAAT<br>AAA |
| **PLuxR(Wt)** | ACCTGTAGGATCGTACAGGTTTACGCAAGAAAATGGTTTGTTATAGTCGAAT<br>AAA |
| **ProD** | CACAGCTAACACCACGTCGTCCCTATCTGCTGCCCTAGGTCTATGAGTGG<br>TTGCTGGATAACTTTACGGGCATGCATAAGGCTCGTATAATATATTCAGGGA<br>GACCACAACGGTTTCCCTCTACAAATAATTTTGTTTAACTTT |

| | |
| --- | --- |
| **Pcinv** | CCCTTTGTGCGTCCAAACGGACGCACGGCGCTCTAAAGCGGGTCGCGAT<br>CTTTCAGATTCGCTCCTCGCGCTTTCAGTCTTTGTTTTGGCGCATGTCGTTA<br>TCGCAAAACCGCTGCACACTTTTGCGCGACATGCTCTGATCCCCCTCATC<br>TGGGGGGGCCTATCTGAGGGAATTTCCGATCCGGCTCGCCTGAACCATT<br>CTGCTTTCCACGAACTTGAAAACGCT |
| **pJ23107** | TTTACGGCTAGCTCAGCCCTAGGTATTATGCTAGC |
| **plHrtO** | ATAAATGACACAGTGTCATTTGACAAAATGACACAGTGTCATGATACTGAGC<br>ACA |
| **RBS0030** | AAAGAGGAGAAA |
| **RBS0031** | TCACACAGGAAACC |
| **RBS3** | TATACTCTAATTAATCACATAATAAGGACGAATTT |
| **GFP** | ATGAGTAAAGGAGAAGAACTTTTCACTGGAGTTGTCCCAATTCTTGTTGAAT<br>TAGATGGTGATGTTAATGGGCACAAATTTTCTGTCAGTGGAGAGGGTGAAG<br>GTGATGCAACATACGGAAAACTTACCCTTAAATTTATTTGCACTACTGGAAA<br>ACTACCTGTTCCATGGCCAACACTTGTCACTACTTTCGGTTATGGTGTTCAA<br>TGCTTTGCGAGATACCCAGATCATATGAAACAGCATGACTTTTTCAAGAGTG<br>CCATGCCCGAAGGTTATGTACAGGAAAGAACTATATTTTTCAAAGATGACG<br>GGAACTACAAGACACGTGCTGAAGTCAAGTTTGAAGGTGATACCCTTGTTA<br>ATAGAATCGAGTTAAAAGGTATTGATTTTAAAGAAGATGGAAACATTCTTGGA<br>CACAAATTGGAATACAACTATAACTCACACAATGTATACATCATGGCAGACA<br>AACAAAAGAATGGAATCAAAGTTAACTTCAAAATTAGACACAACATTGAAGA<br>TGGAAGCGTTCAACTAGCAGACCATTATCAACAAAATACTCCAATTGGCGA<br>TGGCCCTGTCCTTTTACCAGACAACCATTACCTGTCCACACAATCTGCCCT<br>TTCGAAAGATCCCAACGAAAAGAGAGACCACATGGTCCTTCTTGAGTTTGT<br>AACAGCTGCTGGGATTACACATGGCATGGATGAACTATACAAATAA |
| **T7 RNA Polymerase with two Amber Mutation** | ATGATTACCGTGCACTAGAATACCATTAACATTGCTAAGAACGACTTCTCTG<br>ACATCGAACTGGCTGCTATCCCGTTCAACACTCTGGCTGACCATTACGGT<br>GAGCGTTTAGCTCGCGAACAGTTGGCCCTTGAGCATGAGTCTTACGAGAT<br>GGGTGAAGCACGCTTCCGCAAGATGTTTGAGCGTCAACTTAAAGCTGGTG<br>AGGTTGCGGATAACGCTGCCGCCAAGCCTCTCATCACTACCCTACTCCCT<br>AAGATGATTGCACGCATCAACGACTGGTTTGAGGAAGTGAAAGCTAAGCG<br>CGGCAAGCGCCCGACAGCCTTCCAGTTCCTGTAGGAAATCAAGCCGGAA<br>GCCGTAGCGTACATCACCATTAAGACCACTCTGGCTTGCCTAACCAGTGC<br>TGACAATACAACCGTTCAGGCTGTAGCAAGCGCAATCGGTCGGGCCATTG<br>AGGACGAGGCTCGCTTCGGTCGTATCCGTGACCTTGAAGCTAAGCACTTC<br>AAGAAAAACGTTGAGGAACAACTCAACAAGCGCGTAGGGCACGTCTACAA<br>GAAAGCATTTATGCAAGTTGTCGAGGCTGACATGCTCTCTAAGGGTCTACT<br>CGGTGGCGAGGCGTGGTCTTCGTGGCATAAGGAAGACTCTATTCATGTAG<br>GAGTACGCTGCATCGAGATGCTCATTGAGTCAACCGGAATGGTTAGCTTA<br>CACCGCCAAAATGCTGGCGTAGTAGGTCAAGACTCTGAGACTATCGAACT |

| | |
| --- | --- |
| | CGCACCTGAATACGCTGAGGCTATCGCAACCCGTGCAGGTGCGCTGGCT<br>GGCATCTCTCCGATGTTCCAACCTTGCGTAGTTCCTCCTAAGCCGTGGAC<br>TGGCATTACTGGTGGTGGCTATTGGGCTAACGGTCGTCGTCCTCTGGCGC<br>TGGTGCGTACTCACAGTAAGAAAGCACTGATGCGCTACGAAGACGTTTAC<br>ATGCCTGAGGTGTACAAAGCGATTAACATTGCGCAAAACACCGCATGGAA<br>AATCAACAAGAAAGTCCTAGCGGTCGCCAACGTAATCACCAAGTGGAAGC<br>ATTGTCCGGTCGAGGACATCCCTGCGATTGAGCGTGAAGAACTCCCGATG<br>AAACCGGAAGACATCGACATGAATCCTGAGGCTCTCACCGCGTGGAAAC<br>GTGCTGCCGCTGCTGTGTACCGCAAGGACAAGGCTCGCAAGTCTCGCC<br>GTATCAGCCTTGAGTTCATGCTTGAGCAAGCCAATAAGTTTGCTAACCATAA<br>GGCCATCTGGTTCCCTTACAACATGGACTGGCGCGGTCGTGTTTACGCTG<br>TGTCAATGTTCAACCCGCAAGGTAACGATATGACCAAAGGACTGCTTACG<br>CTGGCGAAAGGTAAACCAATCGGTAAGGAAGGTTACTACTGGCTGAAAAT<br>CCACGGTGCAAACTGTGCGGGTGTCGATAAGGTTCCGTTCCCTGAGCGC<br>ATCAAGTTCATTGAGGAAAACCACGAGAACATCATGGCTTGCGCTAAGTCT<br>CCACTGGAGAACACTTGGTGGGCTGAGCAAGATTCTCCGTTCTGCTTCCTT<br>GCGTTCTGCTTTGAGTACGCTGGGGTACAGCACCACGGCCTGAGCTATAA<br>CTGCTCCCTTCCGCTGGCGTTTGACGGGTCTTGCTCTGGCATCCAGCACT<br>TCTCCGCGATGCTCCGAGATGAGGTAGGTGGTCGCGCGGTTAACTTGCTT<br>CCTAGTGAAACCGTTCAGGACATCTACGGGATTGTTGCTAAGAAAGTCAAC<br>GAGATTCTACAAGCAGACGCAATCAATGGGACCGATAACGAAGTAGTTAC<br>CGTGACCGATGAGAACACTGGTGAAATCTCTGAGAAAGTCAAGCTGGGCA<br>CTAAGGCACTGGCTGGTCAATGGCTGGCTTACGGTGTTACTCGCAGTGTG<br>ACTAAGCGTTCAGTCATGACGCTGGCTTACGGGTCCAAAGAGTTCGGCTT<br>CCGTCAACAAGTGCTGGAAGATACCATTCAGCCAGCTATTGATTCCGGCA<br>AGGGTCTGATGTTCACTCAGCCGAATCAGGCTGCTGGATACATGGCTAAG<br>CTGATTTGGGAATCTGTGAGCGTGACGGTGGTAGCTGCGGTTGAAGCAAT<br>GAACTGGCTTAAGTCTGCTGCTAAGCTGCTGGCTGCTGAGGTCAAAGATA<br>AGAAGACTGGAGAGATTCTTCGCAAGCGTTGCGCTGTGCATTGGGTAACT<br>CCTGATGGTTTCCCTGTGTGGCAGGAATACAAGAAGCCTATTCAGACGCG<br>CTTGAACCTGATGTTCCTCGGTCAGTTCCGCTTACAGCCTACCATTAACAC<br>CAACAAAGATAGCGAGATTGATGCACACAAACAGGAGTCTGGTATCGCTC<br>CTAACTTTGTACACAGCCAAGACGGTAGCCACCTTCGTAAGACTGTAGTGT<br>GGGCACACGAGAAGTACGGAATCGAATCTTTTGCACTGATTCACGACTCC<br>TTCGGTACCATTCCGGCTGACGCTGCGAACCTGTTCAAAGCAGTGCGCG<br>AAACTATGGTTGACACATATGAGTCTTGTGATGTACTGGCTGATTTCTACGA<br>CCAGTTCGCTGACCAGTTGCACGAGTCTCAATTGGACAAAATGCCAGCAC<br>TTCCGGCTAAAGGTAACTTGAACCTCCGTGACATCTTAGAGTCGGACTTCG<br>CGTTCGCATAA |
| **SupD-tRNA<br>(BBa_K228001)** | CAATTCGGAGAGATGCCGGAGCGGCTGAACGGACCGGTCTCTAAAACCG<br>GAGTAGGGGCAACTCTACCGGGGGTTCAAATCCCCCTCTCTCCGCCACT<br>ACAGATCCTTAGCGAAAGCTAAGGATTTTTTTTAAGCT |

| | |
| --- | --- |
| **ØX174E** | ATGGTACGCTGGACTTTGTGGGATACCCTCGCTTTCCTGCTCCTGTTGAGT<br>TTATTGCTGCCGTCATTGCTTATTATGTTCATCCCGTCAACATTCAAACGGC<br>CTGTCTCATCATGGAAGGCGCTGAATTTACGGAAAACATTATTAATGGCGT<br>CGAGCGTCCGGTTAAAGCCGCTGAATTGTTCGCGTTTACCTTGCGTGTAC<br>GCGCAGGAAACACTGACGTTCTTACTGACGCAGAAGAAAACGTGCGTCAA<br>AAATTACGTGCGGAAGGAGTGA |
| **LuxI** | ATGACTATAATGATAAAAAAATCGGATTTTTTGGCAATTCCATCGGAGGAGT<br>ATAAAGGTATTCTAAGTCTTCGTTATCAAGTGTTTAAGCAAAGACTTGAGTGG<br>GACTTAGTTGTAGAAAATAACCTTGAATCAGATGAGTATGATAACTCAAATG<br>CAGAATATATTTATGCTTGTGATGATACTGAAAATGTAAGTGGATGCTGGCG<br>TTTATTACCTACAACAGGTGATTATATGCTGAAAAGTGTTTTTCCTGAATTGCT<br>TGGTCAACAGAGTGCTCCCAAAGATCCTAATATAGTCGAATTAAGTCGTTTT<br>GCTGTAGGTAAAAATAGCTCAAAGATAAATAACTCTGCTAGTGAAATTACAA<br>TGAAACTATTTGAAGCTATATATAAACACGCTGTTAGTCAAGGTATTACAGAA<br>TATGTAACAGTAACATCAACAGCAATAGAGCGATTTTTAAAGCGTATTAAAGT<br>TCCTTGTCATCGTATTGGAGACAAAGAAATTCATGTATTAGGTGATACTAAAT<br>CGGTTGTATTGTCTATGCCTATTAATGAACAGTTTAAAAAAGCAGTCTTAAAT<br>TAA |
| **HrtR** | ATGCCAAAATCAACCTATTTTAGTCTTTCTGACGAAAAACGAAAACGTGTCT<br>ATGATGCCTGTTTACTAGAATTTCAAACGCACTCTTTCCATGAAGCTAAAAT<br>CATGCACATCGTAAAAGCACTTGATATCCCAAGAGGAAGTTTTTATCAATAC<br>TTTGAAGATTTGAAGGATTCATACTATTATATCTTGTCACAGGAAACTGTCGA<br>GATTCATGATTTATTTTTTAATTTACTAAAAGAATATCCTCTAGAAGTTGCTCTT<br>AATAAATACAAGTATCTTCTTCTTGAAAATTTAGTAAATTCGCCCCAATATAAT<br>CTTTATAAATATCGATTTTTAGATTGGACTTATGAATTAGAAAGAGATTGGAAG<br>CCTAAAGGCGAGGTAACTGTTCCCGCTCGTGAACTTGATAATCCTATTTCC<br>CAAGTATTAAAATCAGTCATTCACAATCTAGTTTATCGCATGTTTAGTGAAAAT<br>TGGGATGAACAAAAGTTTATTGAAACTTACGATAAAGAAATCAAATTGCTCA<br>CAGAGGGCTTGCTTAATTATGTTACTGAAAGCAAAAAATAG |
| **ChuA** | ATGTCACGTCCGCAATTTACCTCGTTGCGTTTGAGTTTATTGGCCTTAGCTG<br>TTTCTGCCACCTTGCCAACGTTTGCTTTTGCTACTGAAACCATGACCGTTAC<br>GGCAACGGGGAATGCCCGTAGTTCCTTCGAAGCGCCTATGATGGTCAGC<br>GTCATCGACACTTCCGCTCCTGAAAATCAAACGGCTACTTCAGCCACCGA<br>TCTGCTGCGTCATGTTCCTGGAATTACTCTGGATGGTACCGGACGAACCA<br>ACGGTCAGGATGTAAATATGCGTGGCTATGATCATCGCGGCGTGCTGGTT<br>CTTGTCGATGGTGTTCGTCAGGGAACGGATACCGGACACCTGAATGGCA<br>CTTTTCTCGATCCGGCGCTGATCAAGCGTGTTGAGATTGTTCGTGGACCTT<br>CAGCATTACTGTATGGCAGTGGCGCGCTGGGTGGAGTGATCTCCTACGAT<br>ACGGTCGATGCAAAAGATTTATTGCAGGAAGGACAAAGCAGTGGTTTTCGT<br>GTCTTTGGTACTGGCGGCACGGGGGACCATAGCCTGGGATTAGGCGCGA<br>GCGCGTTTGGGCGAACTGAAAATCTGGATGGTATTGTGGCCTGGTCCAGT |

| | |
| --- | --- |
| | CGCGATCGGGGTGATTTACGCCAGAGCAATGGTGAAACCGCGCCGAATG<br>ACGAGTCCATTAATAACATGCTGGCGAAAGGGACCTGGCAAATTGATTCA<br>GCCCAGTCTCTGAGCGGTTTAGTGCGTTACTACAACAACGACGCGCGTGA<br>ACCAAAAAATCCGCAGACCGTTGGGGCTTCTGAAAGCAGCAACCCGATG<br>GTTGATCGTTCAACAATTCAACGCGATGCGCAGCTTTCTTATAAACTCGCC<br>CCGCAGGGCAACGACTGGTTAAATGCAGATGCAAAAATTTATTGGTCGGA<br>AGTCCGTATTAATGCGCAAAACACGGGGAGTTCCGGCGAGTATCGCGAA<br>CAGATAACAAAAGGAGCCAGGCTGGAGAACCGTTCCACTCTCTTTGCCGA<br>CAGTTTCGCTTCTCACTTACTGACATATGGCGGTGAGTATTATCGTCAGGAA<br>CAACATCCGGGCGGCGCGACGACGGGCTTCCCGCAAGCAAAAATCGAT<br>TTTAGCTCCGGCTGGCTACAGGATGAGATCACCTTACGCGATCTGCCGAT<br>TACCCTGCTTGGCGGAACCCGCTATGACAGTTATCGCGGTAGCAGTGAC<br>GGTTACAAAGACGTTGATGCCGACAAATGGTCATCTCGTGCGGGGATGAC<br>TATCAATCCGACTAACTGGCTGATGTTATTTGGCTCATATGCCCAGGCATTC<br>CGCGCCCCGACGATGGGCGAAATGTATAACGATTCTAAGCACTTCTCGAT<br>TGGTCGCTTCTATACCAACTATTGGGTGCCAAACCCGAACTTACGTCCGG<br>AAACTAACGAAACTCAGGAGTACGGTTTTGGGCTGCGTTTTGATGACCTGA<br>TGTTGTCCAATGATGCTCTGGAATTTAAAGCCAGCTACTTTGATACCAAAGC<br>GAAGGATTACATCTCCACGACCGTCGATTTCGCGGCGGCGACGACTATGT<br>CGTATAACGTCCCGAACGCCAAAATCTGGGGCTGGGATGTGATGACGAA<br>ATATACCACTGATCTGTTTAGCCTTGATGTGGCCTATAACCGTACCCGCGG<br>CAAAGACACCGATACCGGCGAATACATCTCCAGCATTAACCCGGATACTG<br>TTACCAGCACTCTGAATATTCCGATCGCTCACAGTGGCTTCTCTGTTGGGT<br>GGGTTGGTACGTTTGCCGATCGCTCAACACATATCAGCAGCAGTTACAGC<br>AAACAACCAGGCTATGGCGTGAATGATTTCTACGTCAGTTATCAAGGACAA<br>CAGGCGCTCAAAGGTATGACCACTACTTTGGTGTTGGGTAACGCTTTCGA<br>CAAAGAGTACTGGTCGCCGCAAGGCATCCCACAGGATGGTCGTAACGGA<br>AAAATTTTCGTGAGTTATCAATGGTAA |
| **LuxR** | ATGAAAAACATAAATGCCGACGACACATACAGAATAATTAATAAAATTAAAG<br>CTTGTAGAAGCAATAATGATATTAATCAATGCTTATCTGATATGACTAAAATG<br>GTACATTGTGAATATTATTTACTCGCGATCATTTATCCTCATTCTATGGTTAAA<br>TCTGATATTTCAATCCTAGATAATTACCCTAAAAAATGGAGGCAATATTATGA<br>TGACGCTAATTTAATAAAATATGATCCTATAGTAGATTATTCTAACTCCAATCA<br>TTCACCAATTAATTGGAATATATTTGAAAACAATGCTGTAAATAAAAAATCTCC<br>AAATGTAATTAAAGAAGCGAAAACATCAGGTCTTATCACTGGGTTTAGTTTC<br>CCTATTCATACGGCTAACAATGGCTTCGGAATGCTTAGTTTTGCACATTCAG<br>AAAAAGACAACTATATAGATAGTTTATTTTTACATGCGTGTATGAACATACCAT<br>TAATTGTTCCTTCTCTAGTTGATAATTATCGAAAAATAAATATAGCAAATAATA<br>AATCAAACAACGATTTAACCAAAAGAGAAAAAGAATGTTTAGCGTGGGCAT<br>GCGAAGGAAAAAGCTCTTGGGATATTTCAAAAATATTAGGTTGCAGTGAGC<br>GTACTGTCACTTTCCATTTAACCAATGCGCAAATGAAACTCAATACAACAAA |

| | |
|---|---|
| | CCGCTGCCAAAGTATTTCTAAAGCAATTTTAACAGGAGCAATTGATTGCCC<br>ATACTTTAAAAATTAA |
| **CinR** | ATGATTGAGAATACCTATAGCGAAAAGTTCGAGTCCGCGTTCGAACAGATC<br>AAAGCGGCGGCCAACGTGGATGCCGCCATCCGTATTCTCCAGGCGGAAT<br>ATAACCTCGATTTCGTCACCTACCATCTCGCCCAGACAATCGCGAGCAAG<br>ATCGATTCGCCCTTCGTGCGCACCACCTATCCGGATGCCTGGGTTTCCC<br>GTTACCTCCTCAACTGCTATGTGAAGGTCGATCCGATCATCAAGCAGGGC<br>TTCGAACGCCAGCTGCCCTTCGACTGGAGCGAGGTCGAACCGACGCCG<br>GAGGCCTATGCCATGCTGGTCGACGCCCAGAAACACGGCATCGATGACA<br>ATGGCTACTCCATCCCCGTCGCCGACAAGGCGCAGCGCCGCGCCCTG<br>CTGTCGCTGAATGCCCATATACCGGCCGACGAATGGACCGAGCTCGTGC<br>GCCGCTGCCGCAATGAGTGGATCGAGATCGCCCATCTGATCCACCGCAA<br>GGCCGTATATGAGCTGCATGGCGAAAACGATCCGGTGCCGGCATTGTCG<br>CCGCGCGAGATCGAGTGTCTGCACTGGACCGCCCTCGGCAAGGATTAC<br>AAGGATATTTCGGTCATCCTGGGCATATCAGAGCATACCACACGCGATTAC<br>CTGAAAACCGCCCGCTTCAGGCTCGGCTGCACCACGATCTCGGCCGCC<br>GCGTCGCGGGCTGTTCAATTGCGCATCATCAATCCCTATAGGATCCGCAT<br>GACGCGACGTAATTGGTAA |
| **lambda t0 terminator** | ATTCTCACCAATAAAAAACGCCCGGCGGCAACCGAGCGTTCTGAACAAAT<br>CCAGATGGAGTTCTGAGGTCATTACTGGATCTATCAACAGGAGTC |
| **rrnB T1 terminator** | CAAATAAAACGAAAGGCTCAGTCGAAAGACTGGGCCTTTCGTTTTATCTGTT<br>GTTTGTCGGTGAACGCTCTCCTGAGTAGGACAAAT |

**Supplementary Table 2** | Table of plasmids and circuit combinations used in this study

| Circuit design | Name | Plasmid sequence |
|---|---|---|
| **Single inducer** | Lysis_single_inducer_1_1 | Carb-$P_{LuxR(LBL)}$-RBS0030-ØX174E-term-proD- RBS0030-LuxR-term-LCN |
| **AND** | AND_GATE_Plasmid1_3 | kan-$P_{cin}$- RBS0030-supD-T-prod-RBS0030-CinR- term -LCN |
| | AND_GATE_Plasmid2_3 | Carb-$P_{LuxR(WT)}$-RBS0031-T7tag- term -ProD-RBS0030-LuxR-term- MCN |
| | AND_GATE_Plasmid3_3_GFP | Cm-$P_{T7}$- RBS0030- GFP-term-HCN |
| | AND_GATE_Plasmid3_3_Lysis | Cm- $P_{T7}$-RBS0030- ØX174E- term -HCN |
| **Blood sensor** | Blood_sensor_sender_Plasmid1_3 | Cm-$P_{roD}$-RBS0030-LuxI-term-HCN |
| | Blood_sensor_sender_Plasmid2_3 | Kan-MCN |
| | Blood_sensor_sender_Plasmid3_3 | Carb-LCN |

| | | |
|---|---|---|
| | Blood_sensor_receiver_Plasmid1_3 | Cm-$P_{roD}$-RBS3-HrtR-term-$P_{J23107}$-RBS0030-ChuA-term-MCN |
| | Blood_sensor_receiver_Plasmid2_3 | Kan-$P_{L(HrtO)}$- RBS0030-LuxR- term -HCN |
| | Blood_sensor_receiver_Plasmid3_3 | Carb-$P_{LuxR(LBL)}$- RBS0030- ØX174E -term-LCN |

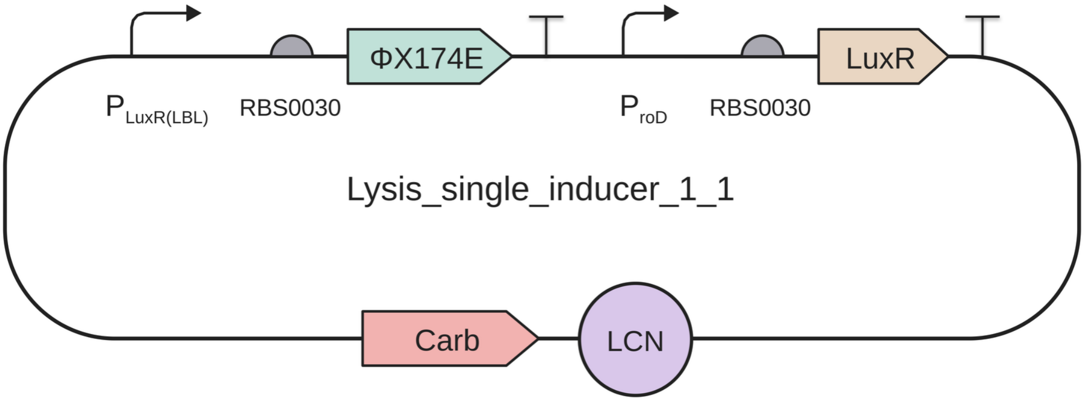

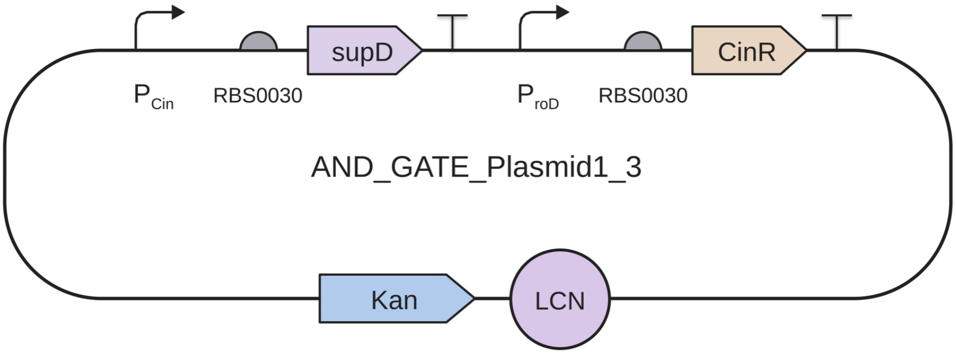

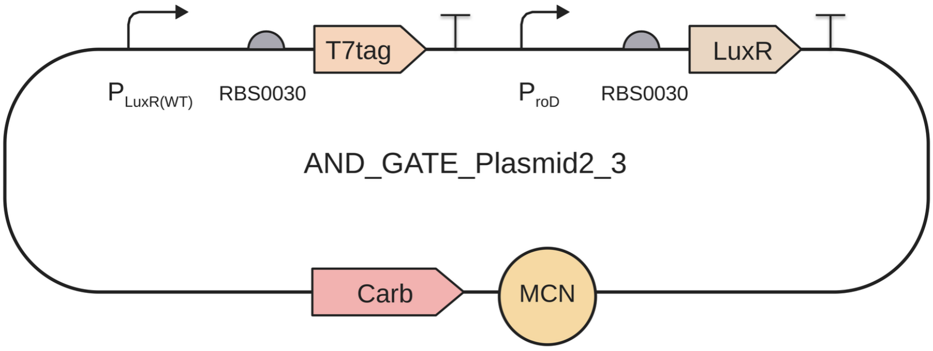

$P_{LuxR(WT)}$
RBS0030
T7tag
$P_{roD}$
RBS0030
LuxR
AND_GATE_Plasmid2_3
Carb
MCN

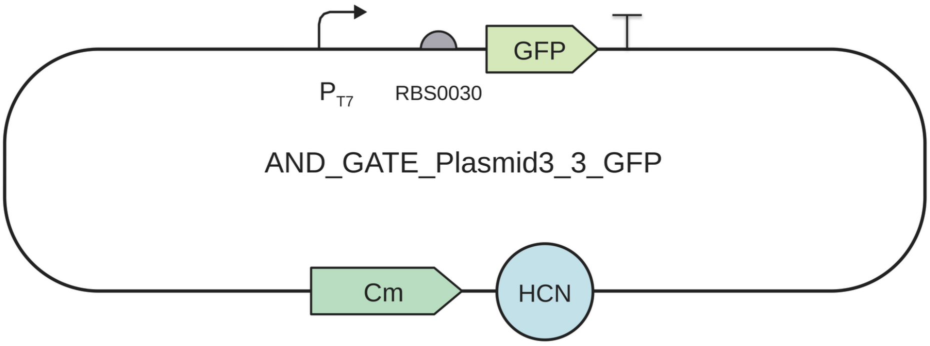

$P_{T7}$
RBS0030
GFP
AND_GATE_Plasmid3_3_GFP
Cm
HCN

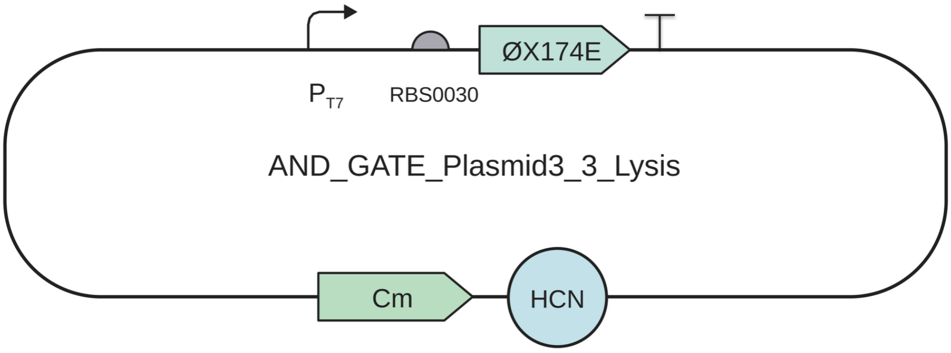

$P_{T7}$
RBS0030
ØX174E
AND_GATE_Plasmid3_3_Lysis
Cm
HCN

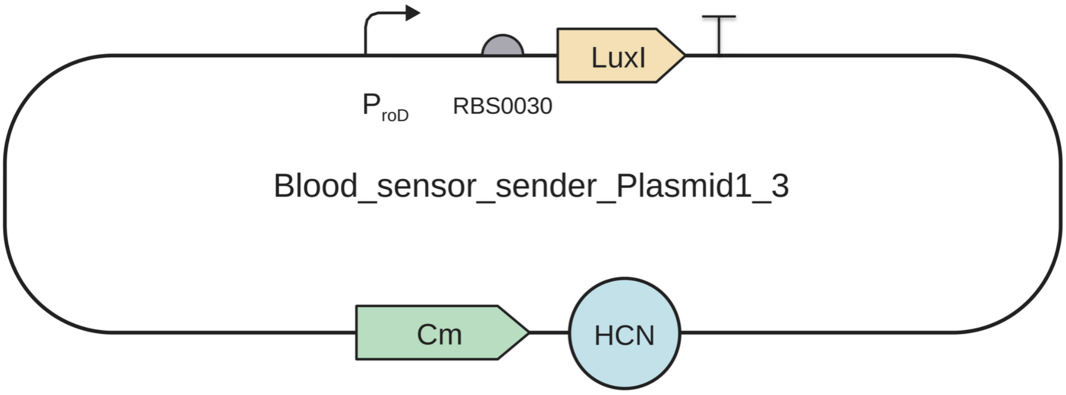

LuxI
$P_{roD}$
RBS0030
Blood_sensor_sender_Plasmid1_3
Cm
HCN

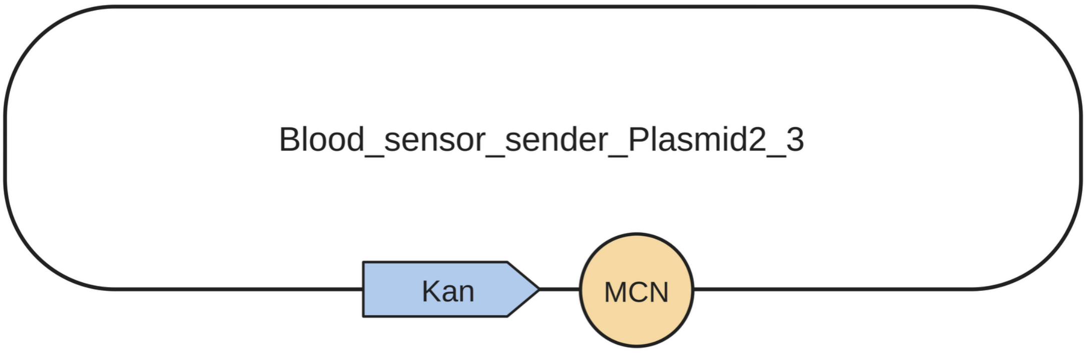

Blood_sensor_sender_Plasmid2_3
Kan
MCN

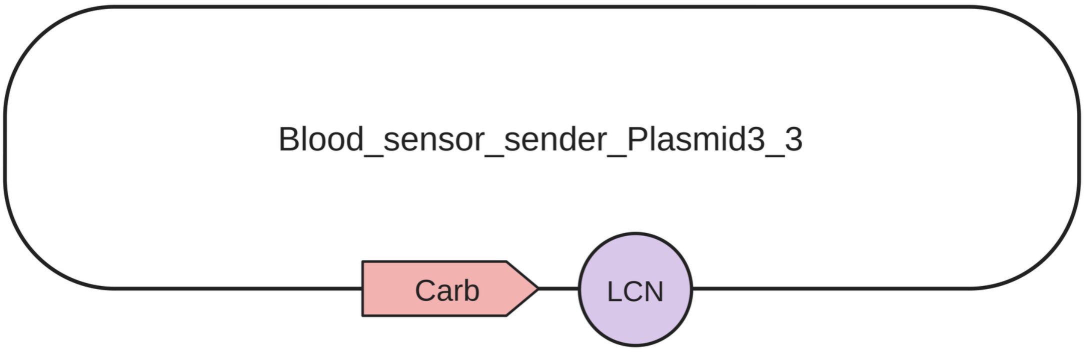

Blood_sensor_sender_Plasmid3_3
Carb
LCN

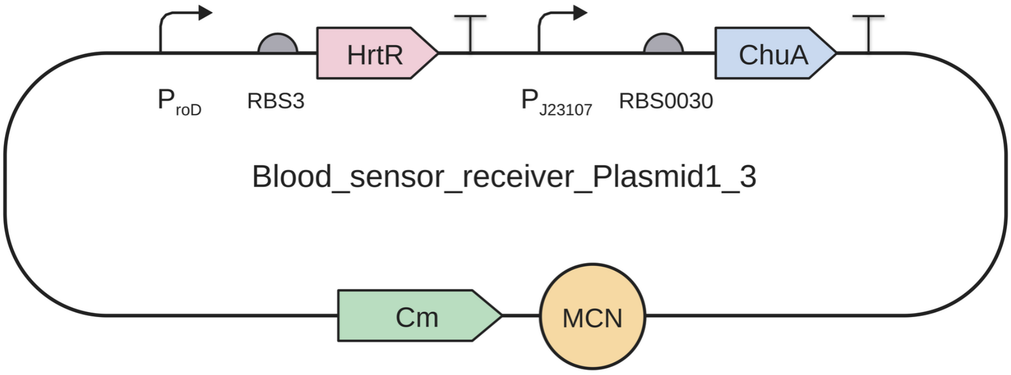

$P_{roD}$
RBS3
HrtR
$P_{J23107}$
RBS0030
ChuA
Blood_sensor_receiver_Plasmid1_3
Cm
MCN

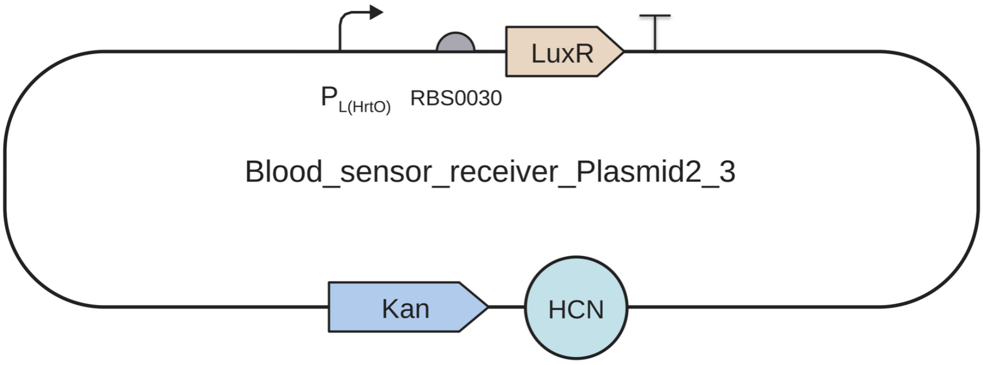

$P_{L(HrtO)}$
RBS0030
LuxR
Blood_sensor_receiver_Plasmid2_3
Kan
HCN

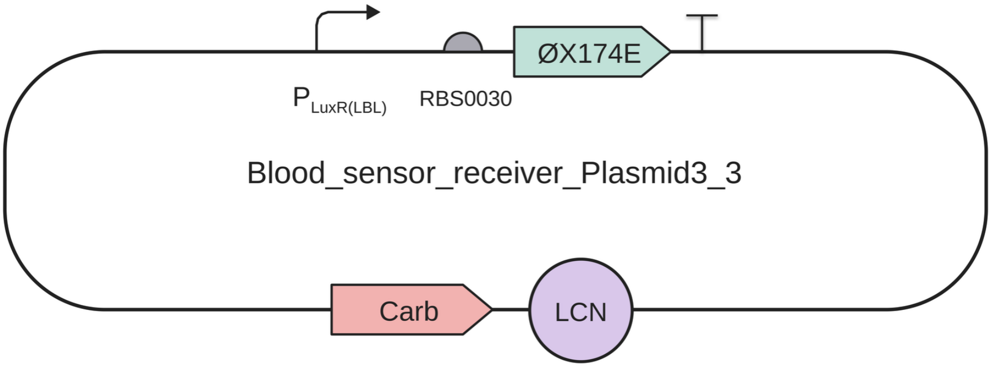

$P_{LuxR(LBL)}$
RBS0030
ØX174E
Blood_sensor_receiver_Plasmid3_3
Carb
LCN

**Supplementary Table 3** | Description of the fabrication process for tungsten-based nanowire devices

| Masks | Process |
| --- | --- |
| 1. W sputtering | Blanket coverage |
| 2. Channel definition | Alignment marks + W shaping |
| 3. Pads | Pads deposition and lift-off |

**Supplementary Table 4** | Fabrication protocol for tungsten-based nanowire devices

| | Step | Conditions | Results/Comments |
| --- | --- | --- | --- |
| **$1^{st}$ Level<br><br>W sputtering<br>(Layer 1)** | Magnetron sputtering | 30 nm W | |
| **$2^{nd}$ Level<br><br>Alignment marks + Channel definition<br>(Layer 2)** | PR AZ 1505 | 5000 rpm for 60 sec | |
| | Prebake | 1 min sec hot plate @ 110°C | |
| | Laser writing | MLA Dose: 28<br>Defocus: 0 | |
| | Bake | 60 sec oven @ 90°C | |
| | Develop | TMAH for 50 sec | Use fresh TMAH |
| | Spin dry | 3000 rpm for 60 sec | |
| | Microscope inspect | | |
| | Etch | 5 min | Recipe: W on Diamond |
| | Pmma removal | Acetone Methanol IPA Water wash | |
| | Microscope inspect | | |
| **$3^{rd}$ Level<br><br>Pads<br>(Layer 3)** | PR AZ 5214 spin | 5000 rpm for 60 sec | |
| | Prebake | 120 sec hot plate @ 110°C | |
| | Laser writing | MLA Dose: 85<br>Defocus: 0 | |
| | Bake | 60 sec hot plate @ 120°C | |
| | Exposure | 10 sec Flood exposure | |
| | Develop | TMAH for 60 sec | Use fresh TMAH |
| | Spin dry | 5000 rpm for 60 sec | |
| | Microscope inspect | | |
| | Evaporation | 100Å Ti @ 1 Å/sec<br>400Å AU @ 3 Å/sec | Temescal Evaporator |
| | Lift off | Acetone soak<br>Methanol IPA Water wash | Can use sonication or Acetone gun |
| | Microscope inspect | | |

### Supplementary Section 4- Mathematical model

The mathematical model describes the coupled dynamics of bacterial growth (N), EPS-layer formation $h_{EPS}$, nanowire degradation (H), and nanowire resistance (R) :

$$\frac{dN}{dt} = \mu \cdot N \cdot \left(1 - \frac{N}{N_{max}}\right) \qquad \textit{Eq.1.1}$$

$$\frac{dh_{EPS}}{dt} = \gamma \cdot N \qquad \textit{Eq. 1.2}$$

$$\frac{dH}{dt} = -k \cdot e^{-\frac{h_{EPS}}{h_0}} \qquad \textit{Eq. 1.3}$$

$$R(t) = \rho \cdot \frac{L}{(\frac{H(t)}{\lambda})^{m} \cdot W} \qquad \textit{Eq. 1.4}$$

*With initial conidiation:*

$$h_{EPS}(t = 0) = 0$$

$$H(t = 0) = H_{max}$$

$$N(t = 0) = N_0$$

Equation 1.1 describes bacterial population growth using a logarithmic growth (carrying-capacity) model, where $N$ is the bacterial cell density, $\mu$ is the growth rate and $N_{max}$ is the maximum carrying capacity. This equation captures the expansion of the bacterial population at early times and its saturation as nutrient availability and spatial constraints limit further growth.

Equation 1.2 describes the growth kinetics of the EPS layer. EPS accumulation is driven by the bacterial population, $N$, with $\gamma$ representing the EPS production rate assuming linear relation with N.

Equation 1.3 describes the corrosion-driven change in the effective nanowire thickness, (H), as regulated by EPS-mediated surface protection. In the absence of EPS, $h_{EPS}=0$, the corrosion rate is maximal and the nanowire degrades at the intrinsic rate, ($dH/dt=-k$). $h_0$ is the characteristic EPS thickness required to suppress corrosion. As the EPS layer grows, the ratio ($h_{EPS}/h_0$) increases, causing the exponential attenuation term to decrease and progressively suppressing corrosion. When $h_{EPS} >> h_0$, corrosion is strongly inhibited and the nanowire thickness becomes nearly stable, thereby preserving device conductance over time.

The parameter ($h_0$) represents the characteristic EPS thickness required to attenuate corrosion. It provides an effective measure of the protective efficiency of the EPS layer and depends on EPS composition, density, porosity, hydration, adhesion to the tungsten surface and permeability to oxidative species such as dissolved oxygen and $H_2O_2$. It is also influenced by environmental conditions, including pH, ionic strength, oxygen availability and medium composition, as well as by the surface chemistry and roughness of the tungsten nanowire. A smaller ($h_0$) indicates that a relatively thin EPS layer is sufficient to suppress corrosion, whereas a larger ($h_0$) indicates that thicker EPS coverage is required to achieve comparable protection.

Physically, $h_0$ can be interpreted as an effective diffusion–reaction length scale, approximated as $h_0 \propto \sqrt{D_{EPS}/k_r}$, where $D_{EPS}$ is the effective diffusion coefficient of corrosive species through the EPS layer and $K_r$ is the effective reaction or consumption rate within the EPS or at the EPS–nanowire interface.

Equation 1.4 describes the time-dependent resistance of the nanowire device (R), ρ is the resistivity of the nanowire material, (L) is the channel length, (W) is the channel width and (H(t)) is the time-dependent nanowire thickness. When the nanowire thickness becomes smaller than the electron mean free path, λ, size-dependent transport effects become important. For tungsten at room temperature, λ≈19nm which is comparable to our devices thickness. In this thickness regime, electron scattering at the nanowire surfaces and grain boundaries increases the effective resistivity beyond its bulk value. As a result, the resistance is no longer governed only by the geometrical cross-section W*H, but also by enhanced surface-scattering effects. This expression shows that resistance increases as the nanowire thickness decreases. Therefore, corrosion-driven thinning of the tungsten nanowire leads to an increase in resistance, whereas EPS-mediated protection preserves (H(t)) and stabilizes the electrical state of the device.

A simple solution for Eq. 1.1 is given by:

$$n(t) = \frac{N(t)}{N_0} = \frac{N_{max}/N_0}{1+\left(\frac{N_{max}}{N_0}-1\right)e^{-\mu \cdot t}} \qquad \text{Eq. 2.1}$$

$$N(t) = N_0 \cdot e^{\mu \cdot t} \frac{N_{max}}{e^{\mu \cdot t}N_0+N_{max}-N_0} \qquad \text{Eq. 2.2}$$

By substituting Equation 2 into Equation 1.2, we obtain:

$$h_{EPS}(t) = \frac{\gamma \cdot N_{max}}{\mu} ln\left(\frac{N_0 \cdot e^{\mu \cdot t}+N_{max}-N_0}{N_{max}}\right) \qquad \text{Eq. 3.1}$$

$$h_{EPS}(t) = \frac{\gamma \cdot N_{max}}{\mu} ln\left(\frac{N_0}{N(t)} \cdot e^{\mu \cdot t}\right) \qquad \text{Eq. 3.2}$$

By substituting Equation 3.2 into Equation 1.3, we obtain:

$$\frac{dH}{dt} = -k \cdot \left(\frac{N(t)}{N_0}\right)^{\frac{\gamma \cdot N_{max}}{\mu \cdot h_0}} \cdot e^{-\frac{\gamma \cdot N_{max}}{h_0} \cdot t} \qquad \text{Eq. 4}$$

For system without bacteria:

$$H_0(t) = H_{max} \cdot (1 - k \cdot t) \qquad \text{Eq. 6}$$

Assuming that corrosion effectively stops when the degradation rate becomes negligible, $\frac{dH}{dt} \approx -\varepsilon$, we can define the time required to reach this condition as the memory-formation time, $t_{opt}$ . This time represents the point at which EPS-mediated protection sufficiently suppresses further nanowire degradation, allowing the device state to stabilize:

$$t_{opt} = \frac{1}{\mu} ln\left[\frac{N_{max}}{N_0}\left(\frac{k}{\varepsilon}\right)^{\frac{\mu}{\gamma/h_0 \cdot N_{max}}} - \left(\frac{N_{max}}{N_0} - 1\right)\right] \qquad \text{Eq. 7.1}$$

$$t_{opt} \approx \frac{1}{\mu} ln\left[\frac{N_{max}}{N_0}\left(\left(\frac{k}{\varepsilon}\right)^{\frac{\mu}{\gamma/h_0 \cdot N_{max}}} - 1\right)\right] \qquad \text{Eq. 7.2}$$

Using our simulation results, we can study the effect of different parameters on the nanowire device. Supplementary Fig. *13*a illustrates the coupled dynamics between nanowire device degradation and bacterial cell growth over time. The black sigmoidal curve represents normalized cell growth, which increases over time and approaches saturation as the bacterial population reaches its carrying capacity. The colored curves represent the normalized nanowire device thickness, $H(t)$, under different values of the ratio $\mu/\gamma$, where $\mu$ describes cell growth and $\gamma$ represents EPS-production. The dashed black horizontal line marks a representative threshold device thickness, where represents two binary states. At early times, before sufficient bacterial growth and EPS formation, corrosion dominates and the nanowire thickness decreases. As cells grow, EPS accumulates at the device interface and progressively suppresses corrosion. Therefore, for conditions with stronger EPS-mediated protection, the device thickness reaches a plateau and is preserved at a higher final value. In contrast, when protection is weak, the nanowire continues to degrade and can approach complete loss of thickness. Supplementary Fig.13 b shows the simulated accumulation of the EPS protective layer over cell-cycle time for different values of the $\mu/\gamma$ ratio. The dashed horizontal line indicates a representative EPS-thickness threshold, set here at a normalized value of 0.5, above which the EPS layer is assumed to provide effective nanowire protection. Curves that cross this threshold are expected to suppress corrosion and stabilize the device state, whereas curves that remain below the threshold provide insufficient protection. Interestingly, increasing the $\mu/\gamma$ ratio leads to an approximately linear increase in EPS-layer thickness, while the resulting memory response is nonlinear, reflecting the threshold-dependent transition from active corrosion to EPS-mediated stabilization.

Supplementary Fig. *13 c* compares the simulated memory-formation time (when of $dH/dt \approx 0.1$) with the analytical prediction from Eq. 7 as a function of the ratio $\mu/\gamma$. The y-axis shows the normalized time, $t_{opt} \times \mu$, required for the device to reach the stabilized memory state, while the x-axis represents the balance between bacterial growth rate, $\mu$, and EPS-mediated protection rate, $\gamma$. Both the simulation results and Eq. 7 show the same monotonic trend: increasing $\mu/\gamma$ increases the normalized stabilization time. This indicates that when bacterial growth is fast relative to EPS-mediated protection, a longer time is required for the EPS layer to sufficiently suppress corrosion and stabilize the nanowire state (Sup Fig. 13 a and b). Conversely, smaller $\mu/\gamma$ values correspond to stronger or faster EPS protection relative to growth, allowing the device to enter the memory state earlier. The close agreement between the simulation data and Eq. 7 validates the analytical approximation and supports the model prediction that the timing of memory formation is governed primarily by the competition between cellular growth and EPS-mediated corrosion protection. Equation 7 also shows that the cell-capacity ratio, $N_{max}/N_o$ , has a relatively weak influence on $t_{opt}$ , indicating that the memory-formation time is governed primarily by the balance between cellular growth and EPS-mediated protection.

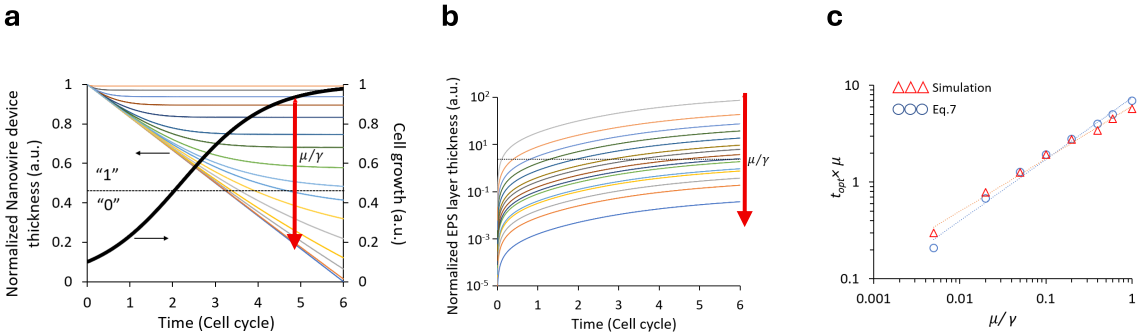

Supplementary Fig. 13| Model of EPS-mediated memory formation in bio-programmable nanowire devices.(a) Simulated evolution of normalized nanowire thickness H(t) and bacterial cell growth over cell-cycle time. The black sigmoidal curve represents normalized bacterial growth, while the colored curves show nanowire-thickness dynamics for different $\mu/\gamma$ ratios. The dashed horizontal line indicates a threshold separating high- and low-thickness memory states, labelled “1” and “0”. (b) Simulated EPS-layer accumulation for the same range of $\mu/\gamma$ values. The curves crossing the dashed threshold are expected to provide sufficient protection to stabilize the nanowire state. (c) Comparison between simulated memory-formation time and the analytical prediction from Eq. 7 (The normalized time $t_{opt} \times \mu$ versus $\mu/\gamma$)

#### Lysis Model:

Now, we incorporate an inducer-controlled lysis mechanism into the mathematical model:

$$\frac{dN}{dt} = \mu \cdot N \cdot \left(1 - \frac{N}{N_{max}}\right) - \theta \frac{x^{n_h}}{1+x^{n_h}} \cdot N \qquad \text{Eq. 8.1}$$

$$x = \begin{cases} 0, t < t_0 \\ x_0, t \geq t_0 \end{cases} \qquad \text{Eq. 8.2}$$

$\theta$ is the maximum lysis-induced degradation rate. The first term describes logistic bacterial growth, whereas the second term accounts for cell loss due to induced lysis. Here, x represents the inducer level, which is treated as a binary input with two possible states: low and high. In the low-inducer state, the Hill function $f(x) = \frac{x^{n_h}}{1+x^{n_h}}$ is close to zero, and cell lysis remains inactive. In the high-inducer state, the Hill function approaches one, activating the lysis program and increasing the rate of bacterial degradation. Thus, the model captures the transition from bacterial growth-dominated dynamics to lysis-dominated dynamics following inducer addition. Solution of Equation 8 gives:

$$n(t) = \begin{cases} \dfrac{N_{max}/N_0}{1+\left(\frac{N_{max}}{N_0}-1\right)e^{-\mu \cdot t}} & t < t_0 \\ \dfrac{N_{max}^F/N_0^F}{1+\left(\frac{N_{max}^F}{N_0^F}-1\right)e^{-\mu\left[1-f(x_0)\cdot\frac{\theta}{\mu}\right]\cdot(t-t_0)}} & t \geq t_0 \end{cases} \qquad \text{Eq. 9}$$

$$\frac{N_{max}^F}{N_0} = \frac{N_{max}}{N_0}\left[1 - f(x_0) \cdot \frac{\theta}{\mu}\right] \qquad \text{Eq. 9.1}$$

*Bacterial growth before lysis induction by substituting in Eq. 1.1 gives*

$$\frac{N_0^F}{N_0} = \frac{N_{max}/N_0}{1+\left(\frac{N_{max}}{N_0}-1\right)e^{-\mu \cdot t_0}} \qquad \text{Eq. 9.2}$$

*Thus, the final expression is*

$$\frac{N_{max}^F}{N_0^F} = \left[1 - f(x_0) \cdot \frac{\theta}{\mu}\right] \cdot \left[1 + \left(\frac{N_{max}}{N_0} - 1\right) e^{-\mu \cdot t_0}\right] \qquad \textit{Eq.9.3}$$

$$where\ f(x_0) = \frac{{x_0}^n}{1+{x_0}^n}$$

$$n(t) = \begin{cases} \dfrac{N_{max}/N_0}{1+\left(\frac{N_{max}}{N_0}-1\right)e^{-\mu \cdot t}} & t < t_0 \\[2ex] \dfrac{\left[1-f(x_0)\cdot\frac{\theta}{\mu}\right]\cdot\left[1+\left(\frac{N_{max}}{N_0}-1\right)e^{-\mu \cdot t_0}\right]}{1+\left(\left[1-f(x_0)\cdot\frac{\theta}{\mu}\right]\cdot\left[1+\left(\frac{N_{max}}{N_0}-1\right)e^{-\mu \cdot t_0}\right]-1\right)e^{-\mu\left[1-f(x_0)\cdot\frac{\theta}{\mu}\right]\cdot(t-t_0)}} & t \geq t_0 \end{cases} \qquad \text{Eq. 10}$$

For EPS-layer formation, we obtain:

$$\frac{h_{EPS}(t)}{h_0} = \begin{cases} \dfrac{\gamma \cdot N_{max}}{\mu \cdot h_0} ln\left(\dfrac{e^{\mu \cdot t}}{n(t)}\right) & t < t_0 \\[2ex] \dfrac{h_{EPS}(t_0)}{h_0} + \dfrac{\gamma \cdot N_{max}}{\mu \cdot h_0} ln\left(\dfrac{e^{\mu\left[1-f(x_0)\cdot\frac{\theta}{\mu}\right]\cdot(t-t_0)}}{n(t-t_0)}\right) & t \geq t_0 \end{cases} \qquad \text{Eq. 11}$$

$$\frac{h_{EPS}(t_0)}{h_0} = \frac{\gamma \cdot N_{max}}{\mu \cdot h_0} ln\left(\frac{N_0}{N_0^F} \cdot e^{\mu \cdot t_0}\right)$$

$$\frac{h_{EPS}(t_0)}{h_0} = \frac{\gamma \cdot N_{max}}{\mu \cdot h_0} ln\left(\frac{e^{\mu \cdot t_0}+(N_{max}/N_0-1)}{N_{max}/N_0}\right) \qquad \text{Eq. 12}$$

For the H kinetics, we obtain:

$$\frac{dH}{dt} = \begin{cases} -k \cdot n(t)^{\frac{\gamma \cdot N_{max}}{\mu \cdot h_0}} \cdot e^{-\frac{\gamma \cdot N_{max}}{\mu \cdot h_0}\cdot \mu \cdot t} & t < t_0 \\[2ex] -k \cdot e^{-\frac{h_{EPS}(t_0)}{h_0}} \cdot n(t-t_0)^{\frac{\gamma \cdot N_{max}}{\mu \cdot h_0}} \cdot e^{-\frac{\gamma \cdot N_{max}}{\mu \cdot h_0}\cdot \mu \cdot t \cdot \left[1-f(x_0)\cdot\frac{\theta}{\mu}\right]\cdot(t-t_0)} & t \geq t_0 \end{cases} \qquad \text{Eq. 13}$$

To examine how inducer-triggered lysis time controls device programming and memory formation, we simulated the coupled dynamics of bacterial growth (Eq. 10), EPS accumulation (Eqs. 11 and 12), nanowire degradation (Eq. 13), and device resistance (Eq. 1.4). The model predicts that early lysis strongly suppresses EPS formation, resulting in rapid nanowire degradation and a large change in device resistance. In contrast, delayed lysis allows bacteria to grow and establish a protective EPS layer before cell disruption, thereby reducing the degradation rate and stabilizing the nanowire state.

As shown in Supplementary Fig. 14 , the nanowire thickness decreases progressively as the lysis time, $t_0$, is delayed. When lysis occurs early, EPS protection is insufficient and the nanowire continues to degrade rapidly. However, when lysis is delayed, EPS accumulation attenuates corrosion, leading to a slower decrease in effective nanowire thickness (Sup Fig. 14a). The corresponding EPS dynamics show that later lysis times permit greater EPS-layer formation before induction, with EPS thickness reaching higher stabilized values (Sup Fig. 14b). This behavior reflects the ability of viable bacterial cells to establish a protective interface prior to lysis. The model further shows that bacterial density increases before induction and then decreases sharply after lysis activation (Sup Fig. 14c). Earlier induction results in rapid collapse of the bacterial population, whereas delayed induction allows the population to reach higher densities before lysis. These population dynamics directly affect the EPS layer and, consequently, the electrical state of the device (Sup Fig. 14d). The simulated resistance response shows a strong dependence on $t_0$; early lysis produces a rapid increase in resistance due to corrosion-dominated nanowire degradation, whereas delayed lysis leads to a smaller resistance change because EPS-mediated protection suppresses further corrosion. Together, these simulations indicate that the timing of cell lysis functions as a programming parameter that determines whether the device enters a corrosion-dominated high-resistance state or an EPS-protected memory state.

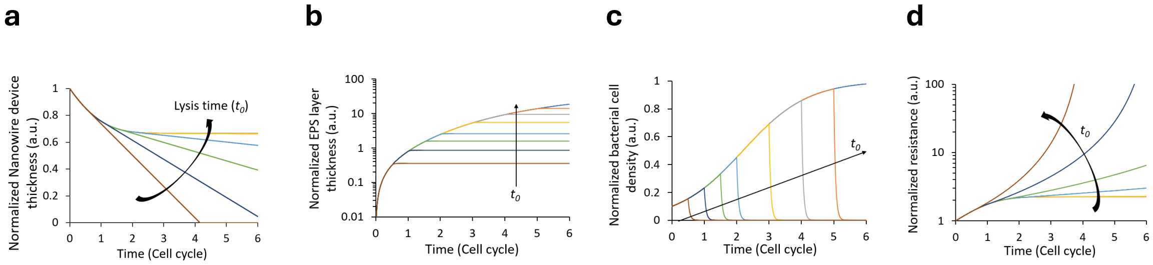

Supplementary Fig. 14 | Model simulation of lysis-time-dependent programming of the geno-electronic device. Parameters: $\frac{N_{max}}{N_0} = 10, \mu = \frac{1}{100} min^{-1}, \theta = \frac{1}{5} min^{-1}, \frac{\gamma}{h_0} = \frac{1}{200} \frac{min^{-1}}{cell}, k = \frac{1}{300} min^{-1}, n_h = 4, x_0 = 10,$ induction time for lysis $t_0 = 50, 100, 150, 200, 300, 400, 500\ min$. (a) Normalized thickness of the nanowire device, (b) Normalized EPS-layer thickness, (c) Normalized bacterial cell density, (d) Normalized resistance change, showing how nanowire degradation and EPS-mediated protection produce different resistance states over time.

The model simulations (Supplementary Fig. 15) show how the lysis strength, represented by the ratio ($\theta/\mu$), regulates nanowire degradation, EPS accumulation, bacterial density and device resistance following induction at (t=1) cell cycle. The dashed vertical line indicates the time of inducer-triggered lysis. After induction, increasing the lysis strength $\theta/\mu$ enhances bacterial lysis, reduces the surviving bacterial population and limits further EPS production (Sup Fig. 15 a and b). As a result, the EPS-mediated protection becomes weaker, causing faster nanowire thinning and a larger increase in resistance (Sup Fig. 15 c and d ). In the absence of lysis, bacterial cells continue to grow and produce EPS, resulting in strong protection of the nanowire surface and stabilization of the device thickness. In contrast, stronger lysis suppresses bacterial growth after induction, reduces EPS-layer accumulation and shifts the system toward corrosion-dominated behavior. This produces a larger decrease in normalized nanowire thickness and a stronger increase in normalized resistance. Therefore, the simulations demonstrate that $\theta/\mu$ is a key control parameter for programming the final resistance state of the geno-electronic device.

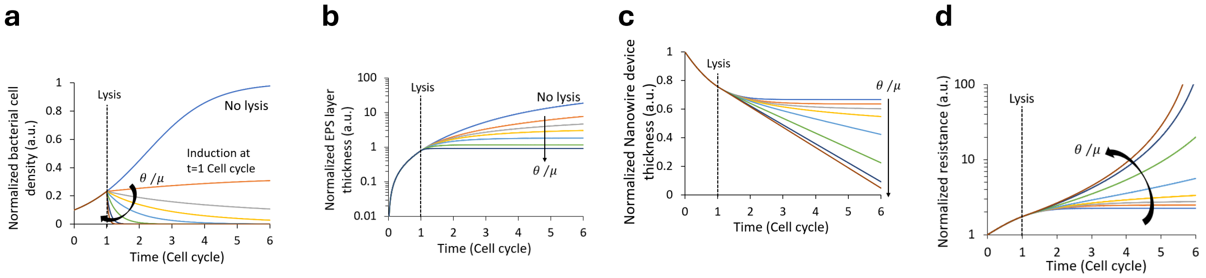

Supplementary Fig. 15| Model of Effect of lysis strength on geno-elecrtonic device programming**.** Simulated dynamics of normalized nanowire thickness, EPS-layer thickness, bacterial cell density and device resistance as a function of the lysis-to-growth ratio, $\theta/\mu$, following induction at (t=1) cell cycle. The dashed vertical line indicates the onset of inducer-triggered lysis. Parameters: $\frac{N_{max}}{N_0} = 10, \mu = \frac{1}{100} min^{-1}, \frac{\gamma}{h_0} = \frac{1}{200} \frac{min^{-1}}{cell}, k = \frac{1}{300} min^{-1}, n_h = 4, x_0 = 10, t_0 = 100\ min, \theta = \frac{1}{5}, \frac{1}{10}, \frac{1}{25}, \frac{1}{50}, \frac{1}{75}, \frac{1}{100}, \frac{1}{150}\ min^{-1}.$

(a) Normalized bacterial cell density. (b) Normalized EPS-layer thickness. (c) Normalized thickness of the nanowire device,(d) Normalized resistance change, showing how nanowire degradation and EPS-mediated protection produce different resistance states over time.

The model simulations show (Supplementary Fig. 16 ) how the EPS-production-to-growth ratio, $\frac{\gamma h_0}{\mu}$, controls nanowire degradation, EPS accumulation and resistance-state formation following inducer-triggered lysis at (t=1) cell cycle. The dashed vertical line indicates the onset of lysis. As $\frac{\gamma/h_0}{\mu}$ increases, EPS is produced more rapidly relative to bacterial growth, leading to stronger surface protection before and after induction (Sup Fig. 16 a and b). This enhanced EPS-mediated protection suppresses corrosion, slows nanowire thinning and helps preserve the normalized nanowire thickness (Sup Fig. 16 c and d). The EPS-layer-thickness curves show that higher $\frac{\gamma/h_0}{\mu}$ values result in faster and larger EPS accumulation, whereas lower values produce only weak protective layers. The bacterial-density plot shows that, after lysis is triggered, the bacterial population rapidly decreases, while the no-lysis case continues to grow toward saturation. These coupled effects are reflected in the resistance response: weak EPS production leads to strong corrosion-driven resistance increases, whereas strong EPS production stabilizes the device and limits resistance change. Overall, the simulations demonstrate that $\frac{\gamma/h_0}{\mu}$ is a key parameter governing the balance between biological protection and electrochemical degradation in the geno-electronic device.

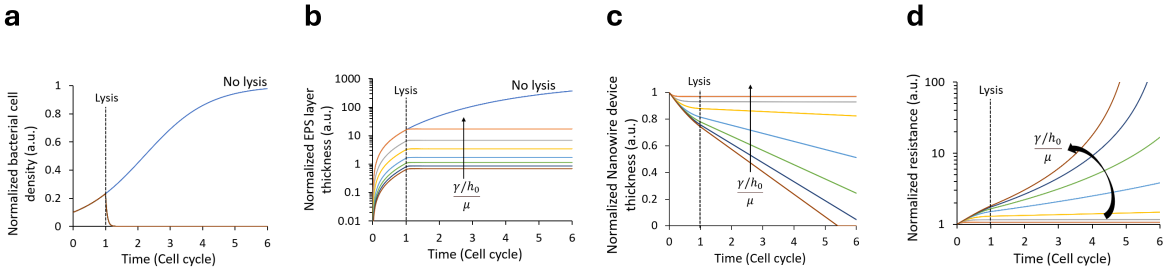

Supplementary Fig. 16| Model of Effect of EPS-production-to-growth ratio on geno-electronic device programming**.** Simulated dynamics of normalized nanowire thickness, EPS-layer thickness, bacterial cell density and device resistance as a function of the lysis-to-growth ratio, $\frac{\gamma/h_0}{\mu}$, following induction at (t=1) cell cycle. The dashed vertical line indicates the onset of inducer-triggered lysis. Parameters: $\frac{N_{max}}{N_0} = 10, \mu = \frac{1}{100} min^{-1}, \theta = \frac{1}{5} min^{-1}, k = \frac{1}{300} min^{-1}, n_h = 4, x_0 = 10, t_0 = 100\ min, \frac{\gamma}{h_0} = \frac{1}{10}, \frac{1}{25}, \frac{1}{50}, \frac{1}{100}, \frac{1}{200}, \frac{1}{250} \frac{min^{-1}}{cell}$.

(a) Normalized bacterial cell density. (b) Normalized EPS-layer thickness. (c) Normalized thickness of the nanowire device,(d) Normalized resistance change, showing how nanowire degradation and EPS-mediated protection produce different resistance states over time.

The model simulations (Supplementary Fig. 17) show how the bacterial growth rate, $\mu$, controls EPS formation, nanowire degradation and resistance evolution following inducer-triggered lysis. The dashed vertical line indicates the lysis time, set at approximately (t=100) min. Before induction, bacteria grow and produce EPS, forming a protective layer on the nanowire surface. After lysis is activated, the bacterial population rapidly decreases, limiting further EPS production and shifting the device behavior toward corrosion-dominated degradation. As $\mu$ increases, bacterial cells grow more rapidly before induction, resulting in greater EPS accumulation during the pre-lysis period (Sup Fig. 17 a and b). This enhanced EPS formation provides stronger surface protection, slows nanowire thinning and helps stabilize the device thickness (Sup Fig. 17 c and d). In contrast, lower $\mu$ values produce less EPS before lysis, leading to weaker protection, faster nanowire degradation and a larger increase in resistance. The no-lysis condition shows continued bacterial growth and sustained EPS accumulation, which strongly suppresses corrosion and preserves the nanowire state. Overall, these simulations demonstrate that the bacterial growth rate is a key biological parameter that determines how much protective EPS is formed before lysis and therefore controls the final resistance state of the geno-electronic device.

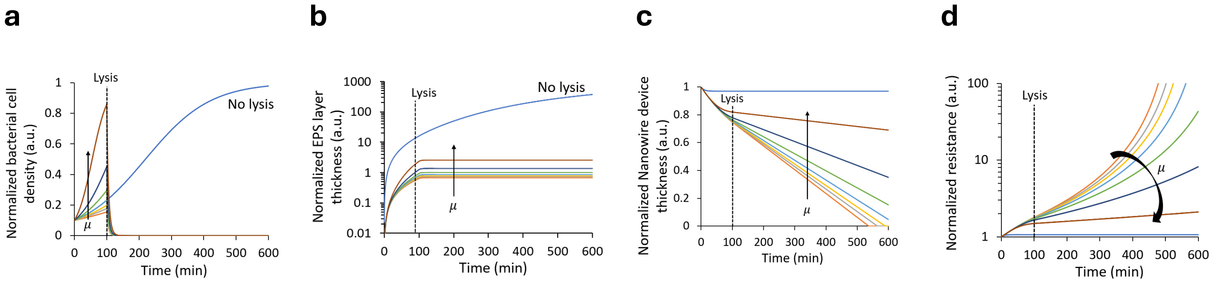

Supplementary Fig. 17 | Model of the effect of cell growth rate on geno-electronic device programming**.** Simulated dynamics of normalized nanowire thickness, EPS-layer thickness, bacterial cell density and device resistance as a function of the growth rate , $\mu$, following induction at (t=1) cell cycle. The dashed vertical line indicates the onset of inducer-triggered lysis. Parameters: $\frac{N_{max}}{N_0} = 10, \frac{\gamma}{h_0} = \frac{1}{200} \frac{min^{-1}}{cell}, \theta = \frac{1}{5} min^{-1}, k = \frac{1}{300} min^{-1}, n_h = 4, x_0 = 10,$ $t_0 = 100\ min, \mu, = \frac{1}{25}, \frac{1}{50}, \frac{1}{75}, \frac{1}{100}, \frac{1}{125}, \frac{1}{150}, \frac{1}{200}\ min^{-1}$. (a) Normalized bacterial cell density. (b) Normalized EPS-layer thickness. (c) Normalized thickness of the nanowire device.(d) Normalized resistance change, showing how nanowire degradation and EPS-mediated protection produce different resistance states over time.

The model simulations (Supplementary Fig. 18) show how the inducer-response strength, represented by the induction function $f(x) = \frac{x^{n_h}}{1+x^{n_h}}$, regulates nanowire degradation, EPS accumulation, bacterial density and device resistance after lysis is triggered at (t=1) cell cycle. The dashed vertical line indicates the onset of induction. Before lysis, bacterial cells grow and produce EPS, forming a protective layer on the nanowire surface. After induction, increasing induction function enhances the lysis response, reducing the bacterial population and limiting further EPS production. As induction function increases, EPS-mediated protection becomes weaker because fewer viable cells remain to sustain EPS accumulation (Sup Fig. 18 a and b). This causes a larger decrease in normalized nanowire thickness, indicating stronger corrosion-driven degradation (Sup Fig. 18 c and d). The bacterial-density plot shows that weak lysis allows continued bacterial growth, whereas strong lysis rapidly suppresses the cell population after induction. These differences directly affect the resistance response: weak lysis preserves EPS protection and produces only a small resistance change, while strong lysis shifts the system toward corrosion-dominated behavior and generates a large resistance increase. Overall, these simulations demonstrate that the induction function provides a tunable biological control parameter for programming the final resistance state of the geno-electronic device.

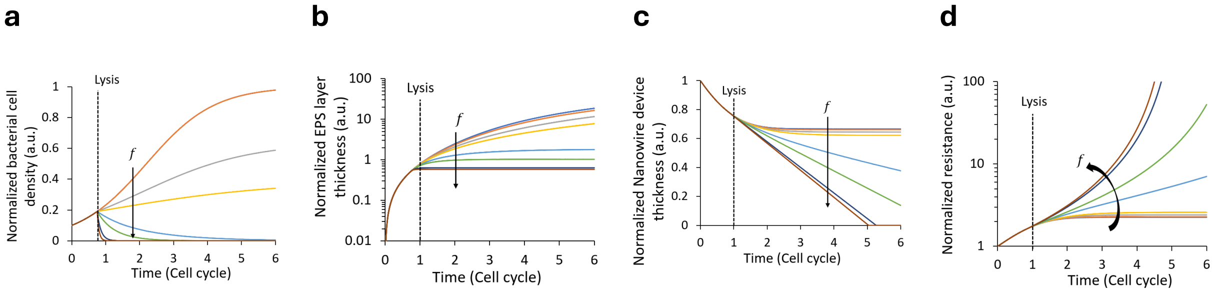

Supplementary Fig. 18 | Model of the effect of the induction function (f) on geno-electronic device programming**.** Simulated dynamics of normalized nanowire thickness, EPS-layer thickness, bacterial cell density and device resistance as a function of the induction function, $f$, following induction at (t=1) cell cycle. The dashed vertical line indicates the onset of inducer-triggered lysis. Parameters: $\frac{N_{max}}{N_0} = 10, \frac{\gamma}{h_0} = \frac{1}{200} \frac{min^{-1}}{cell}, \theta = \frac{1}{5} min^{-1}, k = \frac{1}{300} min^{-1},\ n_h = 4,\ t_0 = 100\ min, \mu, = \frac{1}{75}\ min^{-1}, f = 0,\ 0.0052, 0.0182, 0.03, 0.142, 0.5, 1$

(a) Normalized bacterial cell density. (b) Normalized EPS-layer thickness. (c) Normalized thickness of the nanowire device,(d) Normalized resistance change, showing how nanowire degradation and EPS-mediated protection produce different resistance states over time.

To gain further insight into the tunable resistance response of the nanowire device, we plotted the normalized resistance as a function of the induction function at different cell-cycle times after induction (Supplementary Fig.19). Two main conclusions can be drawn from these simulations. First, the resistance response is relatively weak at early times, such as t=2 cell cycles, where the normalized resistance remains close to its initial value over the full range of the induction function. As the observation time increases, the resistance becomes increasingly sensitive to the induction strength. At t=3 and t=4 cell cycles, increasing induction function produces a gradual increase in resistance, indicating stronger lysis-induced suppression of EPS protection and enhanced corrosion of the nanowire. At t=5 cell cycles, the resistance response becomes highly nonlinear, with a sharp increase at larger induction function values. This behavior suggests that strong induction causes extensive bacterial lysis, reduces EPS-layer formation and shifts the device toward a corrosion-dominated state. Second, the resistance response can be fitted using a Hill-type function: $R = R_{ON} \frac{f^s}{f^s + {k_s}^s} + R_{OFF}$, where $R_{OFF}$ represents the baseline resistance at weak or negligible induction, $R_{ON}$ represents the inducible resistance amplitude, $k_s$ is the induction level at which the response reaches half of its maximum value, and s is the Hill coefficient describing the steepness or cooperativity of the resistance transition. A larger s indicates a sharper switching-like response, whereas a smaller s corresponds to a more gradual resistance change. Overall, these simulations demonstrate that the induction function provides a tunable control parameter for programming the geno-electronic device. Stronger induction and longer incubation times produce larger resistance amplification, enabling controllable modulation of the final device state.

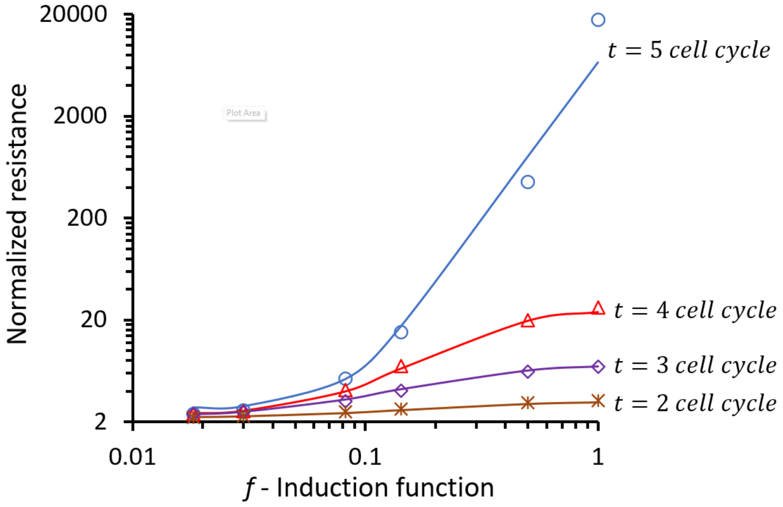

Supplementary Fig. 19**|** Induction-dependent resistance programming of the geno-electronic device . Normalized resistance as a function of the induction function, f, evaluated at different cell-cycle times after induction. The solid lines represent fits to a Hill function $R = R_{ON} \frac{f^s}{f^s + {k_s}^s} + R_{OFF}$ with $s=1\text{-}3.5$, $k_s=0.2\text{-}2$, $R_{ON}/R_{OFF}=5\text{-}2×10^9$

<u>Approximation model:</u> The purpose of the approximation model is to develop a simple analytical framework that describes the relationship between the nanowire thickness H and the relevant biological and physical parameters. We begin by considering the regime in which the EPS layer remains thinner than the characteristic protective thickness, $h_{EPS} < h_0$ . Under this condition, Eq. 1.3 can be approximated as $\frac{dH}{dt} = -k \cdot \left(1 - \frac{h_{EPS}}{h_0}\right)$. A second-order approximation for the cell density can be written as $n(t) \approx e^{\mu \cdot t} \cdot \left(1 - \frac{N_0}{N_{max}} \cdot e^{\mu \cdot t}\right)$ [we used $x/(1 + x) \approx x \cdot (1 - x)$, for small x). Substituting Eq. 3.2 in the last term, we obtain:

$$H(t) = H_{max} \cdot \left(1 - k \cdot t + k \cdot \frac{\gamma/h_0}{\mu/N_0} \cdot \left[\frac{e^{\mu \cdot t} - 1}{\mu} - t - \frac{N_0}{N_{max}} \cdot \left(\frac{e^{2\mu \cdot t} - 1}{2\mu} - t\right)\right]\right) \qquad \textit{Eq.14}$$

Using the approximation for early time*:* $e^{\mu \cdot t} \approx 1 + \mu \cdot t + \frac{1}{2}(\mu \cdot t)^2 + \frac{1}{3!}(\mu \cdot t)^3$, then*:*

$$H(t) \approx H_{max} \cdot \left(1 - k \cdot t + \frac{1}{2} k \cdot \frac{\gamma \cdot N_0}{h_0} \cdot \left(1 - 2\frac{N_0}{N_{max}}\right) t^2 + \frac{1}{6} k \cdot \frac{\gamma \cdot N_0}{h_0} \cdot \mu \cdot \left(1 - 4\frac{N_0}{N_{max}}\right) t^3\right) \qquad \textit{Eq. 15}$$

The time at which Eq. 15 reaches its minimum, defined by the condition $dH/dt=0$, is given by:

$$t_{opt} = -\frac{\left(1 - 2\frac{N_0}{N_{max}}\right)}{\mu \cdot \left(1 - 4\frac{N_0}{N_{max}}\right)} + \sqrt{\frac{\left[\left(1 - 2\frac{N_0}{N_{max}}\right)\right]^2}{\left[\mu \cdot \left(1 - 4\frac{N_0}{N_{max}}\right)\right]^2} + 2\frac{1}{\mu \cdot \frac{\gamma \cdot N_0}{h_0} \cdot \left(1 - 4\frac{N_0}{N_{max}}\right)}} \qquad \textit{Eq.16}$$

The approximation model for $H$ is calculated using Eq. 15 until it reaches its minimum value, and after that time it remains fixed at that minimum level. We modified the approximate model by introducing an empirical fitting parameter $\varphi$ to better capture the behavior of the exact model described by Eqs. 1.1–1.14.

$$H(t) \approx \begin{cases} H_{max} \cdot \left(1 - k \cdot t + \frac{1}{2} k \cdot \varphi \cdot \frac{\gamma \cdot N_0}{h_0} \cdot \left(1 - 2\frac{N_0}{N_{max}}\right) t^2 + \frac{1}{6} k \cdot \varphi \cdot \frac{\gamma \cdot N_0}{h_0} \cdot \mu \cdot \left(1 - 4\frac{N_0}{N_{max}}\right) t^3\right) & t \leq t_{opt} \\ H_{min} & t > t_{opt} \end{cases}$$

Eq. 17

Simulations of the approximate models are shown in Supplementary Fig. 20, where the normalized nanowire thickness predicted by the exact model is compared with two analytical approximations for different EPS-production rates, $\gamma$. The solid curves represent the exact model described by Eqs. 1.1–1.4, whereas the dashed and dash–dot curves correspond to the approximate models given by Eqs. 15 and 17, respectively. The exact model predicts nonlinear stabilization of the nanowire thickness at long times, especially at larger $\gamma$, where rapid EPS accumulation suppresses further degradation. In comparison, the simpler approximation in Eq. 15 captures the initial decrease in thickness but deviates from the exact model at longer times, particularly in the high- $\gamma$ regime. The modified approximation in Eq. 17, which incorporates the empirical fitting parameter $\varphi$, more closely reproduces the exact-model behavior over a broader range of $\gamma$ values. Empirically, we found that the fitting parameter $\varphi \propto \ln\left(\frac{\gamma}{\mu}\right) + b$ . By assuming that*:* $1 - 2\frac{N_0}{N_{max}} \approx 1 - 4\frac{N_0}{N_{max}}$*:*

$$t_{opt} \approx \frac{1}{\mu}\left(\sqrt{1 + 2\frac{\mu}{\varphi \cdot \frac{\gamma \cdot N_0}{h_0} \cdot \left(1 - 2\frac{N_0}{N_{max}}\right)}} - 1\right) \qquad \textit{Eq. 18}$$

$$H_{min} = H_{max} \cdot \left[1 - \frac{2}{3} \cdot k \cdot t_{opt} \cdot \frac{\mu \cdot t_{opt} + 1.5}{\mu \cdot t_{opt} + 2}\right] \qquad \textit{Eq. 19}$$

*Using our simulation results, we found that* $0.75 < \frac{\mu \cdot t_{opt} + 1.5}{\mu \cdot t_{opt} + 2} < 0.95$

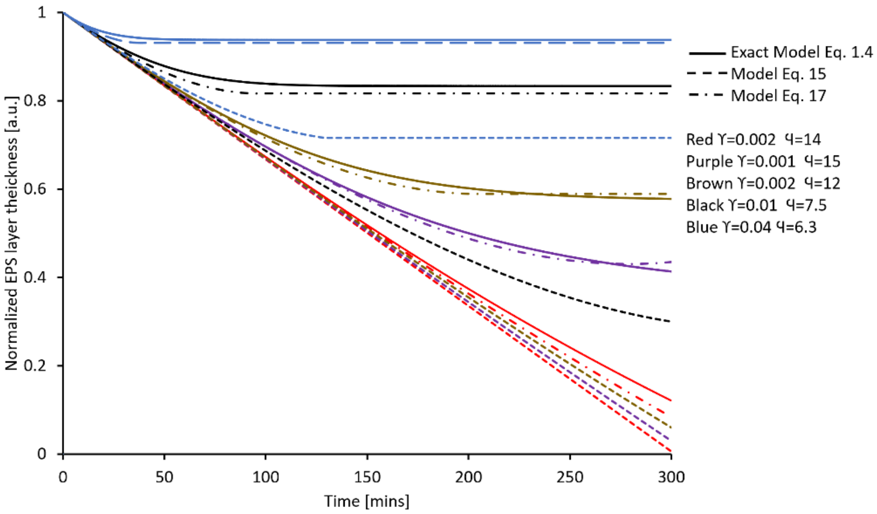

Supplementary Fig. 20| Comparison of exact and approximate models for EPS-mediated nanowire stabilization. Normalized nanowire thickness as a function of time for different EPS-production rates, $\gamma$. Solid curves represent the exact model described by Eqs. 1.1–1.4, dashed curves represent the simplified analytical approximation in Eq. 15, and dash–dot curves represent the modified approximation in Eq. 17 incorporating the empirical fitting parameter $\varphi$. We used $\mu = \frac{1}{50} min^{-1}, k = \frac{1}{300} min^{-1}, \frac{N_0}{N_{max}} = 0.1$.
